# Reviving Phylogenetic Likelihoods to Beat Large Brute-Force Protein Models

**DOI:** 10.64898/2026.12.21.775832

**Authors:** Sergei L. Kosakovsky Pond, Steven Weaver, Simon D. W. Frost

## Abstract

Classical phylogenetic models treat every codon independently, so sequences drawn from their long-run equilibria unfold into disordered chains. Deep protein language models and generative networks capture three-dimensional structural context, yet they abandon evolutionary trees, neutral DNA mutation processes, and time-reversible likelihoods. Here, we introduce `HyphAeon-Gen`, a staged hierarchy of reversible codon models that places a compact 1.4-million-parameter neural network alongside frozen `ESM-2` (`650M`) inside an explicit whole-protein fitness function. Trained once on mammalian alignments, the model separates DNA mutation from selection, refines language-model fold priors across homologous sequences, and couples contacting residues in three dimensions. One reversible generator therefore scores phylogenetic trees, evolves folded proteins, and predicts mutational effects. Across mammalian gene families excluded from neural training (*<* 30% sequence identity), `HyphAeon-Gen` outperforms recalibrated empirical-Bayes baselines on held-out clades across 99 of 100 test trees. Unseeded equilibrium draws retain predicted wild-type folds on 82% of proteins in `ESMFold` and 40% in independent `OmegaFold` (versus 0% for classical codon models), holding native structure ~ 18 percentage points deeper into divergence than divergence-matched protein diffusion on `TPK1`. Inferred fitness shifts distinguish pathogenic human variants without clinical training (AUROC = 0.936, while trading some single-mutant cell-culture correlation) and detect modest compensatory background shifts where human disease alleles occur natively in other mammals. Paired with an alignment-polymorphism readout across 1.84 million combinatorial mutants, this compact codon model reaches 0.528 protein-averaged ranking on 47 held-out assays (0.544 across all 69, versus 0.471 and 0.478 raw energy). It matches per-family-fitted epistatic models (`GEMME` 0.533, `TranceptEVE-L` 0.530) and recovers double-mutant folding epistasis. Those same mammalian weights transfer directly to plant, bacterial, and viral proteins (https://github.com/spond/hyphaeon-gen).

**One-Sentence Summary:** Embedding a compact neural fitness potential inside a reversible codon model unites phylogenetic inference, foldable protein evolution, and variant prediction.

## Introduction

Proteins evolve as folded, cooperative machines, yet standard phylogenetic likelihood models treat every codon position as an island. Felsenstein’s pruning recursion made tree inference scale linearly by assuming sites evolve independently along branches under a continuous-time Markov chain [1]. Over the ensuing four decades, empirical amino-acid exchangeability matrices [2] and codon selection models [3] refined single-site rates to separate mutation bias from average purifying or diversifying selection. Mutation–selection formulations went further by linking codon substitution speeds to site-specific equilibrium preferences through the Kimura–Halpern–Bruno fixation law [4, 5], estimated from phylogenetic profile mixtures [6, 7] or deep mutational scanning (`DMS`) experiments [8]. Site independence was a productive computational bargain, yet it leaves classical likelihoods blind to two physical realities. Every residue’s tolerated substitutions shift with the three-dimensional chemistry of surrounding contacts [9], and sequences drawn from flat codon equilibria unfold into disordered chains even when sitewise rate models win alignment likelihood tests by slowing conserved columns [10].

Early efforts to relax site independence split between kinetic exactness and tractability. Structure-informed Markov chains derived exact reversible fixation rates from empirical contact potentials on solved crystal structures [11, 12], at the cost of slow Markov chain Monte Carlo integration over hidden substitution histories. Pairwise Potts models instead inferred tertiary contacts by treating multiple sequence alignments (`MSAs`) as independent draws from a static Boltzmann distribution [13], but discarded tree topology, shared ancestry, and evolutionary time. As self-supervised protein language models (`PLMs`) such as `ESM-2` [14] learned steric packing from millions of single sequences and `AlphaMissense` added population allele-frequency calibration [15], much of the field walked away from explicit phylogenetic likelihoods altogether. In their place, recent generative and evolutionary architectures train hundred-million- to billion-parameter diffusion decoders [16], alignment-prompted transformers [17], or branch-conditioned neural networks [18–21] across massive sequence corpora.

Replacing evolutionary kinetics with large black-box transition networks, however, forfeits the properties that made Markov codon models foundational: detailed balance, closed-form stationary distributions, explicit neutral DNA mutation baselines, and fast zero-shot likelihoods on arbitrary trees. Single-sequence language models carry complementary blind spots of their own: they miss conserved disordered regulatory motifs and lose accuracy when multiple mutations accumulate simultaneously across coupled contacts. Together, these trade-offs point to a simpler physical diagnosis. Phylogenetic likelihoods did not stall because continuous-time Markov chains are inadequate for protein biology; they stalled because their protein fitness functions were either flat or estimated one alignment column at a time.

Here we test that proposition with `HyphAeon-Gen` (*HyPhy*-anchored continuous-time evolution over *aeon*-scale alignments), a five-level hierarchy (six models) of time-reversible 61-codon models built on one shared multi-nucleotide DNA mutation baseline (Fig. 1; Table 1; Table S1). Instead of replacing evolutionary kinetics with a massive sequence-to-sequence generator, `HyphAeon-Gen` embeds a compact neural network of 1.37 million active parameters (~ 0.2% the size of frozen `ESM-2`; Table S2) inside an explicit whole-protein fitness potential *E*(**s**), trained once across mammalian trees on a single workstation. Stepping up the hierarchy one biological mechanism at a time isolates what DNA mutation, sitewise rate scaling, single-sequence fold priors, alignment-updated conservation, and sparse three-dimensional contact couplings each contribute. Across unseen protein families, that compact reversible likelihood model predicts held-out clades, evolves folded homologs deeper into divergence than discrete protein diffusion, ranks clinical and combinatorial multi-mutant variants alongside or ahead of large family-fitted models, and transfers zero-shot across kingdoms of life.

**Table 1:** Overview of the five-level (six-model) HyphAeon-Gen codon hierarchy. Every model uses the stop-renormalized F3 *×* 4 multi-nucleotide DNA mutation matrix *M* (*c, c*′) (per-gene maximum likelihood at Rungs 0–2b in Tables 2–3; frozen corpus constants at zero-shot Rungs 3–4) and bounded fixation law *ϕ*(Δ*E*), enriching *E*(**s**) and site speeds (*α*_*i*_, *ω*_*i*_).

| Rung | Biological mechanism | Fitness *E*(**s**) | Test-gene fitting | Capabilities and remaining gap |
|---|---|---|---|---|
| 0: MG94+MultiHit | 1–3 nt DNA baseline + mean *ω* | 0 (flat AA fitness) | 5 scalars (ML) | Neutral baseline; simulations unfold |
| 1: +FEL | Sitewise rates (*α<sub>i</sub>*, *β<sub>i</sub>*) | 0 (flat AA fitness) | 2*L*+5 scalars (ML) | Finds slow sites, not preferred residues |
| 2a: +K4 ESM-2 | Single-sequence 3D fold prior | *β*<sub>0</sub> ∑<sub>*i*</sub> *w*<sub>0,*i*</sub>(*a<sub>i</sub>*) | +1 net scalar (6 total) | Folds globular cores; misses disorder |
| 2b: +ExcessFEL | Diagnostic residual site rates | *β*<sub>0</sub> ∑<sub>*i*</sub> *w*<sub>0,*i*</sub>(*a<sub>i</sub>*) | +2*L* rates (ML) | Measures site constraint missed by ESM-2 |
| 3: HyphAeon (Site) | Alignment-updated site profiles | ∑<sub>*i*</sub> *w<sub>i</sub>*(*a<sub>i</sub>*) | Zero-shot (1 tree scale) | Recovers disordered motifs; site-independent |
| 4: HyphAeon (Pair) | Sparse 3D pair contacts (*J<sub>ij</sub>*) | ∑<sub>*i*</sub> *ρ<sub>i</sub>w<sub>i</sub>* + ∑ *J<sub>ij</sub>* | Zero-shot (1 tree scale) | Pair compensation & contact co-evolution |

**Figure 1:**
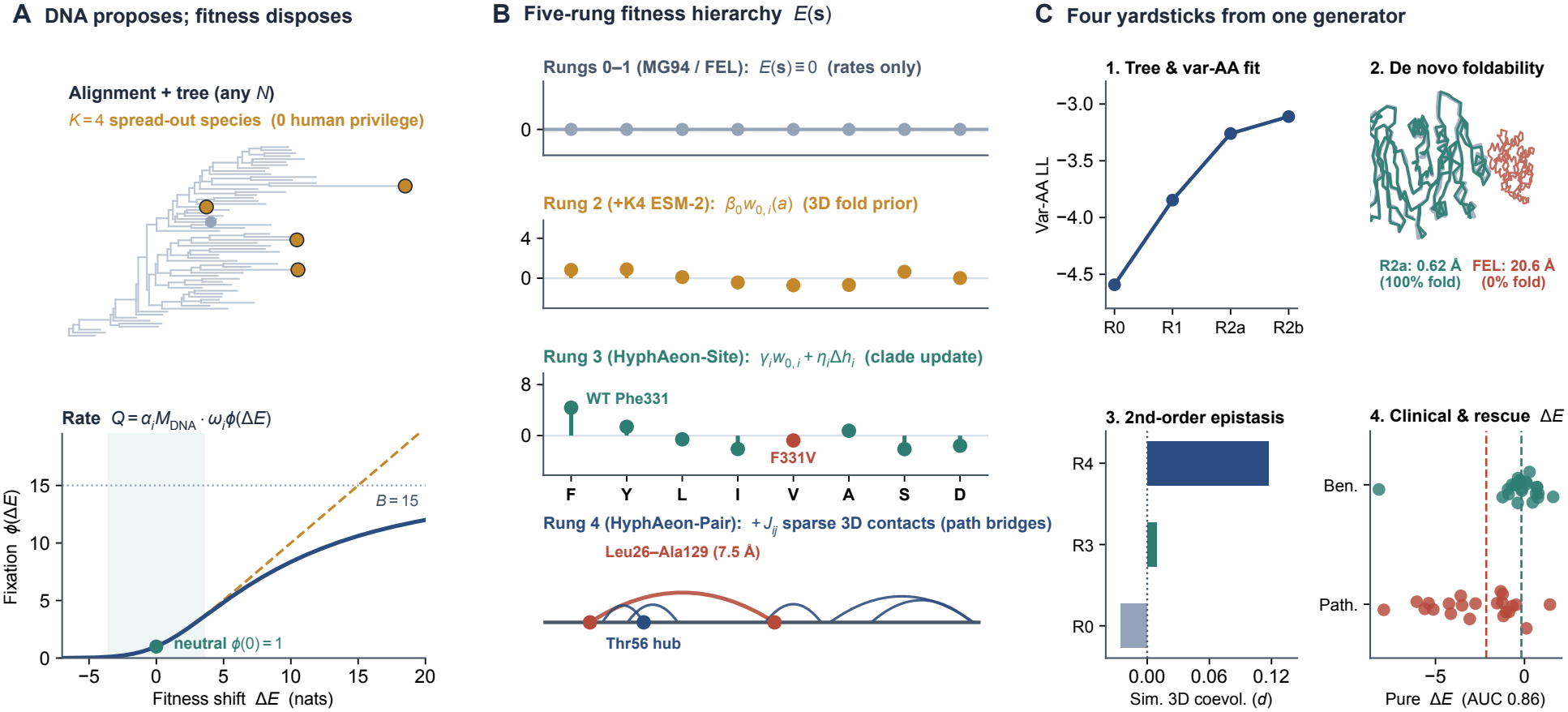
Reversible codon evolution separates DNA mutation from whole-protein fitness across five model levels. (**A**) Multi-nucleotide DNA proposals *M* (*c, c*′) and *K*=4 dispersed sequence priors map protein fitness shifts Δ*E* into reversible substitution rates through the bounded fixation law *ϕ*(Δ*E*). (**B**) Staged enrichment of *E*(**s**) from flat rate models (Rungs 0–1) to `ESM-2` fold priors (Rung 2a), alignment-updated site profiles (Rung 3), and sparse 3D contact couplings *J*_*ij*_ (Rung 4). (**C**) Four complementary evolutionary, structural, and functional benchmarks evaluated from the same reversible generator.

### Conceptual Framework: Inference Goals, the Five-Rung Ladder, and Evaluation Yardsticks

Coding sequence evolution separates physically into how DNA mutates and which protein changes survive selection (Fig. 1A). Point mutations and rare tandem two- or three-nucleotide hits within a codon propose single-codon changes in continuous time without regard to protein structure. Natural selection filters each amino-acid-changing proposal (**s** *→* **s**′) according to how it shifts a whole-protein log-fitness potential *E*(**s**) defined over the complete *L*-codon sequence **s** = (*c*_1_, …, *c*_*L*_). Because *E*(**s**) scores the entire polypeptide at once, a substitution at one position immediately reshapes which changes are favored or forbidden at contacting sites later along the same branch, whereas synonymous changes leave protein fitness unchanged (Δ*E* = 0). Mapping Δ*E* = *E*(**s**′) *− E*(**s**) into substitution rates through a smoothly bounded form of Kimura’s fixation law [4] keeps the resulting 61-codon Markov chain strictly time-reversible across all 61^*L*^ sequences. Time-reversibility guarantees both root-invariant phylogenetic likelihoods and a closed-form stationary Boltzmann distribution over complete coding sequences, giving Δ*E* a branch-length-invariant stationary meaning. One generator therefore serves three goals that usually require separate tools. It computes calibrated phylogenetic likelihoods on alignments of *N ≥* 4 taxa (*N* = 64 mammalian Tool to Infer Orthologs from Genome Alignments [TOGA] orthogroups [22] in our proteome benchmarks), evolves synthetic coding sequences whose translated folds can be audited in three dimensions, and scores clinical or experimental missense variants free of genetic-code degeneracy.

The five levels (six models) share the same multi-nucleotide DNA mutation parameterization and fixation law while enriching *E*(**s**) one step at a time (Fig. 1B; Table 1). Rungs 0 (`MG94+MultiHit`) and 1 (Fixed Effects Likelihood, `FEL` [23]) hold amino-acid fitness flat (*E*(**s**) *≡* 0) to test global versus sitewise rate scaling without residue preferences. Rung 2a introduces three-dimensional fold packing from frozen `ESM-2` (`650M`) profiles across *K* = 4 phylogenetically dispersed species (non-human on `TOGA` case studies), purged of codon degeneracy and scaled by one clade inverse temperature *β*_0_, while diagnostic Rung 2b (`ExcessFEL`) measures residual site constraint missed by single-sequence priors. Because a single gene alignment contains too few substitutions to fit twenty amino-acid preferences per column or 20 *×* 20 couplings per contact by maximum likelihood, Rungs 3 and 4 pool statistical power across the proteome. One compact shared network (`HyphAeon-Gen`, 1.37 million active parameters) is trained once across 12,795 mammalian alignments (4,691 disjoint *<* 30%-identity clusters) and evaluated on 1,129 held-out test alignments (517 *<* 30%-identity clusters; pretraining-overlap controls in Supplementary Text S6). On any test alignment, a single zero-shot forward pass updates site preferences for conserved non-globular motifs (Rung 3) and predicts sparse three-dimensional contact couplings (Rung 4), fitting only one tree-wide branch multiplier *λ*. Before scaling genome-wide, we trace all six models on two Stage-A/B held-out proteins with contrasting domain architectures (Table 2; `TPK1` is *<* 30%-disjoint from all pretraining, whereas `FOXP3` appeared in `HyphAeon` v1 sitewise pretraining; Supplementary Text S6). Thiamin pyrophosphokinase 1 (`TPK1`, *L* = 243 codons) provides a single globular fold with 3,181 `DMS` measurements. Forkhead box P3 (`FOXP3`, *L* = 431 codons, 45 `ClinVar` alleles [24]) pairs a folded Forkhead domain (337–421) with a non-globular N-terminal regulatory region (1–336).

**Table 2:** Step-by-step progression across held-out TPK1 (*L* = 243) and FOXP3 (*L* = 431, *N* = 64 mammals). Columns report target-fitted scalar parameters (`ZS`, zero-shot neural potential with frozen corpus DNA constants; Rungs 0–2b fit 5 neutral/rate scalars by maximum likelihood, Supplementary Text S1), full-tree Felsenstein log-likelihood, matched disjoint sister-cherry conditional log-likelihood at variable amino-acid sites, ancestral-root simulation JSD and variable-site `Grantham` distance, and zero-shot variant accuracy. ^*\**^At coupled Rung 4, exact 61^*L*^ tree pruning and site-factorized Var-AA are intractable (`––`); valid joint 64-bridge sister-cherry gains over Rung 3 are +65.8 and +150.1 nats, and normalized 1-body `Static-Medoid R4` scores *−* 3.221 and *−* 3.345 on Cherry Var-AA.

| Gene | Model rung | Params | Tree LogL | Cherry Var-AA | Sim JSD | Grantham | Variant (Δ*E*) |
|---|---|---|---|---|---|---|---|
| TPK1 | Rung 0: MG94+MultiHit | 5 | −14,559.2 | −4.972 | 0.1219 | 1.515 | NA (DMS *ρ*) |
|  | Rung 1: +FEL | 491 | −13,091.6 | −4.153 | 0.0807 | 1.425 | NA (DMS *ρ*) |
|  | Rung 2a: +K4 ESM-2 | 6 | −12,957.6 | −3.364 | 0.0570 | 1.141 | 0.309 (DMS *ρ*) |
|  | Rung 2b: +ExcessFEL | 492 | −12,152.2 | −3.134 | 0.0446 | 1.098 | 0.309 (DMS *ρ*) |
|  | Rung 3: HyphAeon (Site) | 1 (ZS) | −12,374.3 | −3.264 | 0.0642 | 1.049 | 0.212 (DMS *ρ*) |
|  | Rung 4: HyphAeon (Pair) | 1 (ZS) | —<sup>*</sup> | —<sup>*</sup> | 0.0505 | 1.086 | 0.225 (DMS *ρ*) |
| FOXP3 | Rung 0: MG94+MultiHit | 5 | −20,455.4 | −4.940 | 0.0911 | 1.521 | 0.500 (CV AUROC) |
|  | Rung 1: +FEL | 867 | −18,816.8 | −4.210 | 0.0668 | 1.540 | 0.500 (CV AUROC) |
|  | Rung 2a: +K4 ESM-2 | 6 | −20,027.3 | −4.758 | 0.0874 | 1.464 | 0.860 (CV AUROC) |
|  | Rung 2b: +ExcessFEL | 868 | −18,548.0 | −4.161 | 0.0633 | 1.481 | 0.860 (CV AUROC) |
|  | Rung 3: HyphAeon (Site) | 1 (ZS) | −18,506.6 | −3.369 | 0.0696 | 1.250 | 0.798 (CV AUROC) |
|  | Rung 4: HyphAeon (Pair) | 1 (ZS) | —<sup>*</sup> | —<sup>*</sup> | 0.0581 | 1.283 | 0.783 (CV AUROC) |

Judging whether each model captures real evolutionary biology requires four complementary tests because any single metric rewards characteristic blind spots (Fig. 1C). First, we score amino-acid replacements where sister species actually differ, alongside strictly split-first out-of-sample clade prediction, since whole-tree likelihood is dominated by invariant columns. Second, we test whether sequences evolved from inferred ancient ancestors, or drawn directly from the model’s stationary equilibrium without any starting sequence, fold toward predicted wild-type structures rather than disordered chains [25, 26]. Third, we test whether physically contacting residues co-evolve cooperatively rather than independently. Fourth, we evaluate whether pure protein fitness shifts Δ*E* rank clinical disease mutations, cross-species compensatory backgrounds, and combinatorial mutational scans without target-specific fitting.

### A Shared Multi-Nucleotide DNA Baseline Separates Mutation from Fold Stability

All six models use the stop-renormalized F3 *×* 4 neutral DNA mutation matrix *M* (*c, c*′) over the 61 sense codons (Supplementary Text S1–S2), avoiding empirical amino-acid matrices such as `LG` that bake average globular constraint into the neutral baseline and erase codon degeneracy. Codon-position nucleotide frequencies (0.001 base pseudocount) define the gene’s neutral codon equilibrium *π*_0_(*c*), with branch lengths scaled by a tree multiplier *λ*. Between any two sense codons *c* ≠ *c*′ differing at one, two, or three bases, *M* (*c, c*′) combines target base frequencies with transition-to-transversion bias (*κ*) and proposal multipliers (*δ*_2_, *δ*_3_) on tandem two- and three-nucleotide jumps [27], normalized to three expected neutral codon substitutions per codon per unit branch length. Modeling multi-nucleotide jumps at the DNA level lets disconnected codon blocks such as serine TCN and AGY interconvert without amino-acid exchangeability parameters inside *M* (*c, c*′). Protein selection enters exclusively through *E*(**s**) inside the instantaneous rate for mutating codon site *i* from *c* to *c*′ (**s** *→* **s**′), given in Eq. (1).

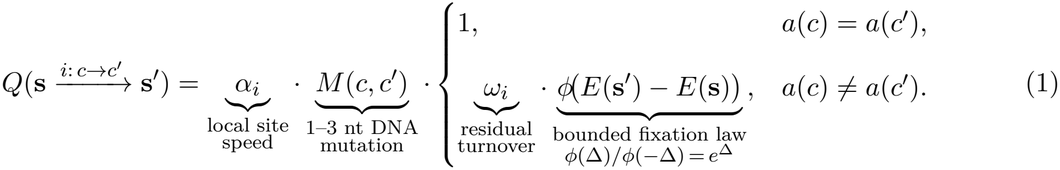

Here *α*_*i*_ scales the local mutation speed at codon site *i*, synonymous moves (*a*(*c*) = *a*(*c*′)) proceed at the neutral DNA rate, and nonsynonymous moves (*a*(*c*) ≠ *a*(*c*′)) pass through the bounded fixation factor *ϕ*(Δ*E*) and residual turnover multiplier *ω*_*i*_.

Under Kimura’s weak-mutation law [4], the classical Halpern–Bruno factor *ϕ*_0_(Δ*E*) = Δ*E/*(1 *− e*^*−*Δ*E*^) [5] gives a new mutation’s fixation speed relative to neutrality (*ϕ*(0) = 1). Concrete sites in TPK1 (scored under the Rung 2a language-model profile introduced below) show how that rule converts local structural chemistry into contrasting substitution speeds (Fig. 2). Along a hydrated surface loop (Asn37, where eight amino acids occur across 64 mammals), polar swaps carry gentle fitness shifts and fix near the neutral rate (S37N, Δ*E* = +0.74, *ϕ* = 1.42), whereas at an invariant active-site turn (Gly47), mutating to proline (G47P, Δ*E* = *−* 12.1) suppresses fixation nearly twenty-thousand-fold (*ϕ* = 5.4 *×* 10^*−*5^). Across normal mammalian divergence, our smoothly bounded wrapper *ϕ*(Δ*E*) (cap *B* = 15; Eq. S4) tracks *ϕ*_0_(Δ*E*) through cubic order (*O*(Δ*E*^4^) departure) while saturating extreme beneficial reversions, and satisfies exact analytic reversibility (*ϕ*(Δ*E*)*/ϕ*(*−*Δ*E*) = *e*^Δ*E*^, float64 residual *<* 2 *×* 10^*−*15^ on |Δ*E*| *≤* 15; Supplementary Fig. S1). That forward-to-reverse ratio implies the closed-form Boltzmann equilibrium *π*(**s**) ∝ [∏_*i*=1_^*L*^ *π*_0_(*c*_*i*_)]*e*^*E*(**s**)^ for any amino-acid potential *E*(**s**) and site speeds *α*_*i*_, *ω*_*i*_ *>* 0.

**Figure 2:**
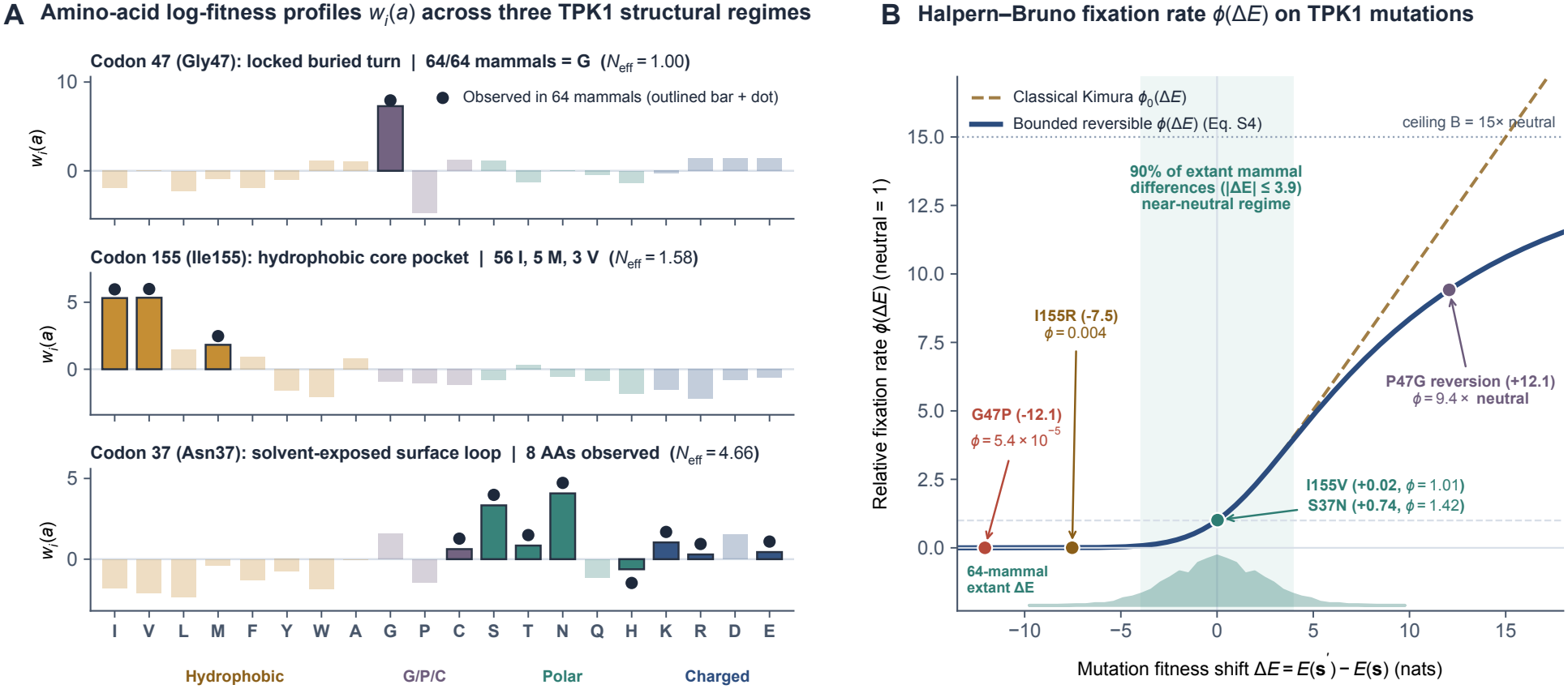
Local structural chemistry shapes site fitness profiles and population fixation speeds in TPK1. (**A**) Rung 2a site log-fitness profiles *w*_*i*_(*a*) across the twenty amino acids (dots mark residues observed across 64 mammals) at a locked active-site turn (`Gly47`), a hydrophobic pocket (Ile155), and a hydrated surface loop (`Asn37`). (**B**) Relative population fixation rate *ϕ*(Δ*E*) overlaid on extant mammalian Δ*E* contrasts and representative `TPK1` mutations from (**A**).

We apply four concrete benchmarks across the hierarchy, illustrated on `TPK1` in Fig. 3 and tabulated for `TPK1` and `FOXP3` in Table 2 (Supplementary Text S6). Alongside whole-tree log-likelihood, we score directed conditional log-probability log *P* (*c*_*y*_ | *c*_*x*_, *t*) across matched disjoint sister-mammal cherries at sites where their amino acids differ (`Cherry Var-AA;` Fig. 3A). We evolve synthetic 64-species alignments from inferred ancestral roots via exact Gillespie simulation [28] to measure column Jensen–Shannon divergence (JSD) and variable-site physicochemical Grantham distance [29] relative to natural mammals (Fig. 3B). We also draw unseeded sequences directly from each model’s stationary equilibrium (**s** *~ π*(**s**), using Metropolis–Hastings Gibbs sweeps [30] at coupled Rung 4), fold their translations in `ESMFold` and independent single-sequence `OmegaFold` [31], and evaluate template modeling score (TM *≥* 0.70 operational similarity threshold relative to predicted wild type [32]), pLDDT, and Kabsch-superimposed C*α* RMSD [33] (Fig. 3C). Finally, we test zero-shot variant ranking Δ*E* against `TPK1` `DMS` and `FOXP3` `ClinVar` alleles by area under the receiver operating characteristic curve (AUROC; Fig. 3D).

**Figure 3:**
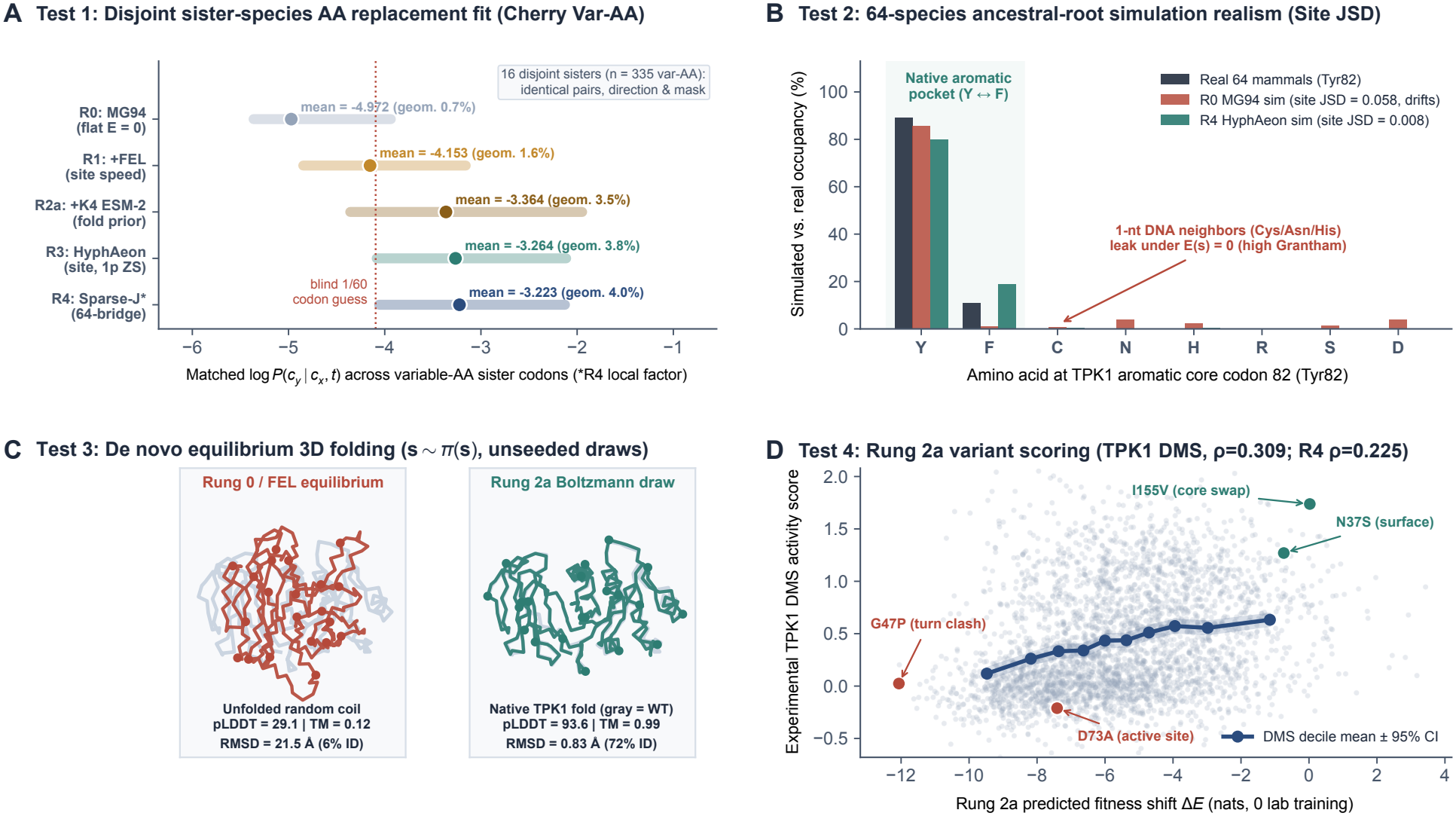
Four complementary benchmarks illustrated on held-out TPK1 (*L* = 243, *N* = 64 mammals). (**A**) Sister-species conditional log-probability across *n* = 335 variable-amino-acid observations on 16 disjoint cherries (dots mark means; thick bars span interquartile ranges). (**B**) Ancestral-root simulated versus natural amino-acid occupancy at aromatic core codon `Tyr82` under flat Rung 0 versus coupled Rung 4. (**C**) Superposed `ESMFold` C*α* backbones of unseeded equilibrium draws from Rungs 0–1 versus Rung 2a (wild type in gray; illustrated Rung 2a draw RMSD = 0.83 Å, six-draw median 0.62 Å). (**D**) Zero-shot Rung 2a fitness shifts Δ*E* compared against 3,181 deep mutational scanning measurements (*ρ* = 0.309).

Under those four tests, flat rate models (Rungs 0 and 1, *E*(**s**) *≡* 0) fail to generate foldable proteins because every amino acid carries identical stationary protein fitness above nucleotide composition *π*_0_(*c*) (Table 2; Fig. 4A–B). At core codon `Tyr82` of `TPK1`, mammals exchange only tyrosine and phenylalanine, whereas Rung 0 leaks single-base mutations into polar and cysteine states (Fig. 3B). Fitting 2*L* sitewise rates at Rung 1 (`FEL`) raises tree log-likelihood by more than 1,400 nats on both genes (flagging 167 and 282 purifying sites at unadjusted nominal *p <* 0.05) and lowers ancestral-root `TPK1` simulation JSD from 0.1219 to 0.0807 (whereas seeding FEL at human `hg38` yields 0.0688, a 17% root-seeding artifact; Fig. 4B). Slowing substitution speeds, however, never records which residues stabilize the fold: FEL pays a steep Bayesian Information Criterion (BIC) penalty, supplies no variant score, and generates 0% folded chains from *π*_0_ (TM *<* 0.20 in both `ESMFold` and `OmegaFold`; Fig. 3C).

**Figure 4:**
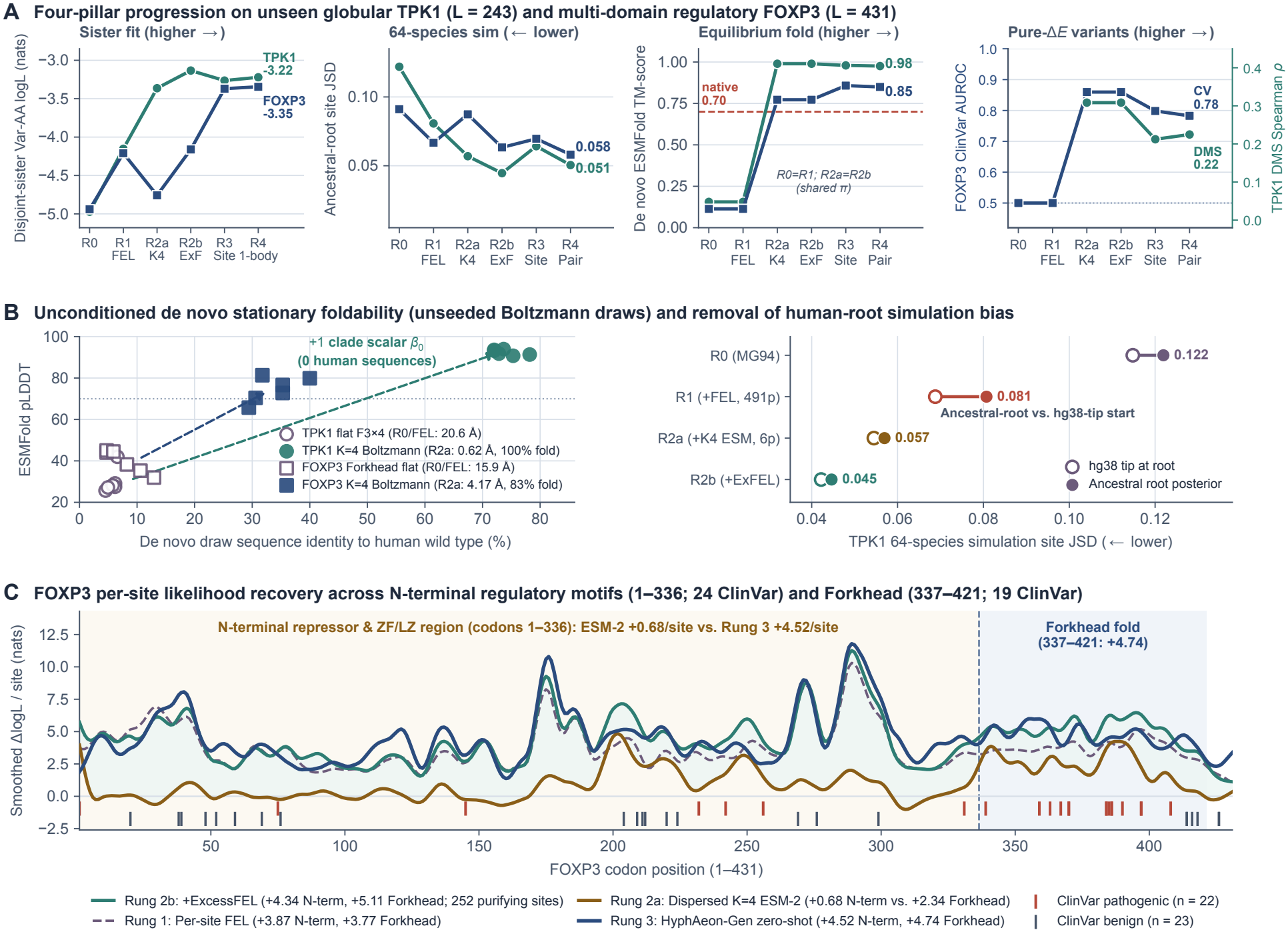
Climbing the codon hierarchy separates globular fold stability from regulatory conservation on TPK1 and FOXP3. (**A**) Progression across sister-species variable-site log-likelihood (normalized 1-body `Static-Medoid R4` at Rung 4), ancestral-root simulation JSD, unseeded `ESMFold` TM-score, and zero-shot variant accuracy (`FOXP3` `ClinVar` AUROC on left axis; `TPK1 DMS` *ρ* on right axis). (**B**) Unseeded equilibrium draws alongside ancestral-root versus `hg38`-seeded simulation divergence on TPK1. (**C**) Smoothed per-site log-likelihood gain over Rung 0 along `FOXP3` (15-codon window) across the N-terminal regulatory region (1–336) and folded Forkhead domain (337–421).

Rung 2a introduces structural preferences with one additional net scalar (*β*_0_, 6 parameters total) scaling a log-softmax-normalized `ESM-2` (650M) profile 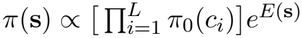 (*a*) pooled via central-medoid-anchored weights across *K* = 4 dispersed non-human species [34] (effective representative count *N*_eff_ *≈* 1.06; midpoint-NJ *K* = 4 pooling sensitivity in Supplementary Text S2). Because `ESM-2` is trained on amino-acid strings, under equal codon frequencies an unselected site assigns six-codon leucine and serine sixfold higher baseline probability (log 6 *≈* 1.8 nats) than single-codon tryptophan and methionine purely from genetic-code multiplicity *π*_0_(*a*) = ∑_*c*: *a*(*c*)=*a*_ *π*_0_(*c*). Since *π*_0_(*c*) in our codon baseline already supplies six codons to leucine, inserting raw 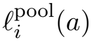 (*a*) into *E*(**s**) at such an unselected site would square codon multiplicity at equilibrium (*π*_*i*_(*a*) *∝ π*_0_(*a*)^2^). Subtracting log *π*_0_(*a*) isolates centered protein log-fitness *w*_0,*i*_(*a*) inside 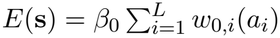, where *β*_0_ sets clade selection scale and residual *ω*_0_ diagnoses purifying selection missed by single-sequence folding (*ω*_0_ ≪ 1). On globular `TPK1`, six-parameter Rung 2a beats 491-parameter FEL by +134 nats (ΔBIC = *−* 4,949) and leaves no unexplained purifying drag (*ω*_0_ = 1.15, with nominal `ExcessFEL` purifying sites dropping from 167 to 26). It also correlates with DMS (*ρ* = 0.309) and folds 100% of unseeded equilibrium draws toward predicted wild type in both `ESMFold` (TM = 0.990, RMSD = 0.62 Å) and `OmegaFold` (TM = 0.972). On multi-domain `FOXP3`, removing codon multiplicity lifts `ClinVar` AUROC from 0.704 to 0.860 and folds 83% of excised Forkhead draws in `ESMFold` (TM = 0.772; 33% at TM *≥* 0.70 and median TM = 0.426 in single-sequence `OmegaFold`), yet whole-gene likelihood trails FEL by 1,211 nats with strong residual drag (*ω*_0_ = 0.195). Diagnostic Rung 2b (`ExcessFEL`) identifies 252 gene-wide residual purifying sites (nominal *p <* 0.05: 192*/*336 in N-terminal 1–336, 56*/*85 in Forkhead 337–421, and 4*/*10 in C-terminal 422–431), with `ESM-2` gaining only +0.68 nats/codon across 1–336 versus +2.34 in folded Forkhead (Fig. 4C).

### Updating Language-Model Priors from Alignments and Adding Coupled Epistasis

The split between `TPK1` and `FOXP3` at Rung 2a shows why single-sequence priors need evolutionary updating: ESM-2 captures hydrophobic core packing in globular folds yet misses disordered regulatory motifs, binding interfaces, and lineage-specific active sites conserved across orthologs. Per-gene maximum likelihood cannot estimate twenty equilibrium preferences per column or 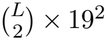 pairwise couplings without overfitting because individual columns sample too few substitutions. Rungs 3 and 4 instead pool evolutionary signal across protein families. Partitioning 15,053 mammalian `TOGA` alignments [22] across 5,813 disjoint *<* 30%-identity clusters into 12,795 training, 1,129 validation, and 1,129 held-out test alignments, we train one shared network (`HyphAeon-Gen`; Table S2) across the training split so a single zero-shot forward pass predicts updated site profiles and sparse 3D couplings on test alignments (Fig. 5).

**Figure 5:**
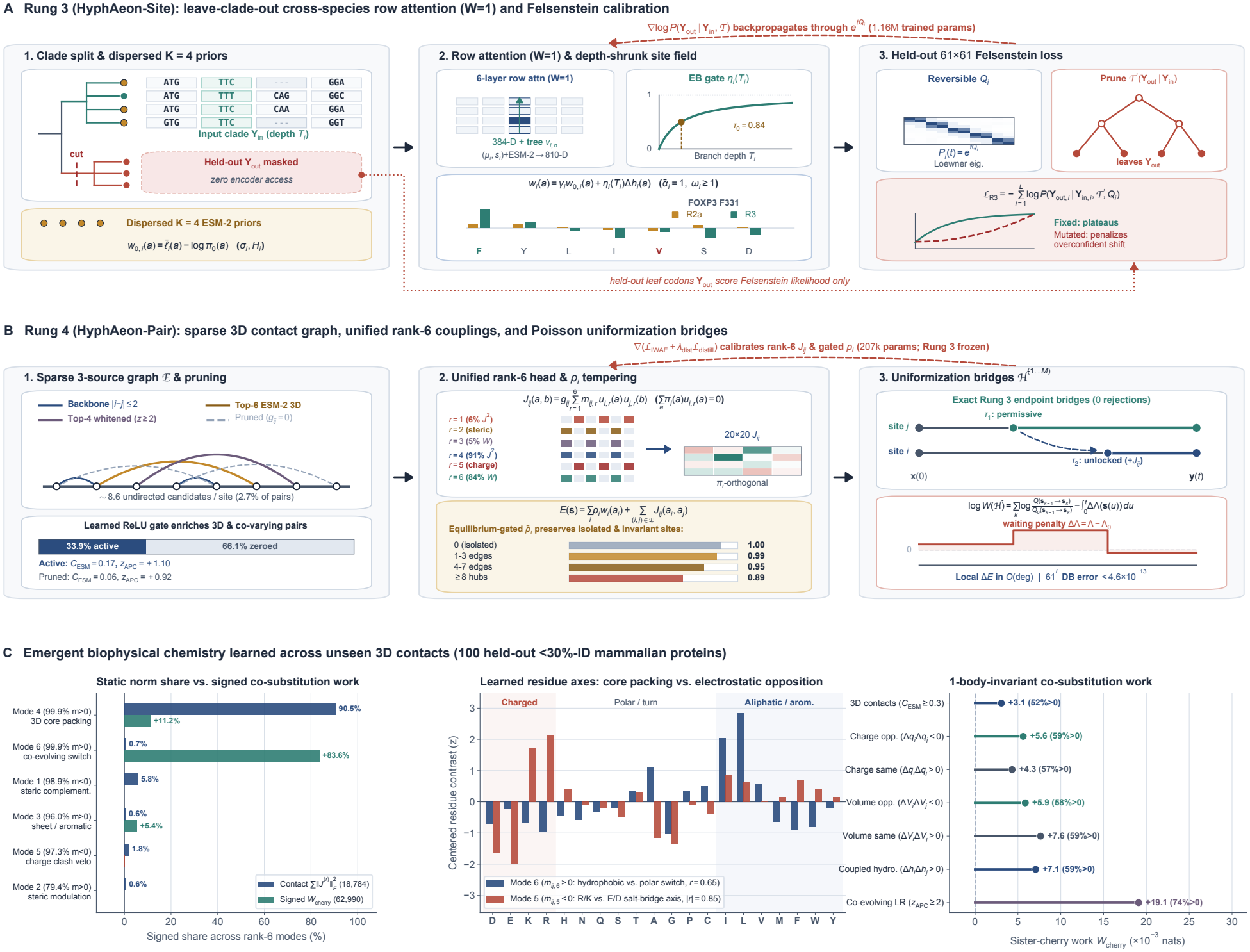
Neural parameter prediction and learned six-channel contact chemistry at Rungs 3 and 4. (**A**) Rung 3 combines cross-species alignment attention with *K*=4 `ESM-2` priors to predict site fitness profiles and rates, trained by differentiating conditional Felsenstein likelihood on held-out clades. (**B**) Rung 4 predicts sparse rank-6 residue couplings *J*_*ij*_ and unary attenuation *ρ*_*i*_ over contacting and co-evolving pairs via uniformization bridges and conserved-contact distillation. (**C**) Physical decomposition of the six learned interaction channels across 100 unseen test proteins (18,784 active 3D contacts).

At Rung 3, six cross-species phylogenetic row-attention layers initialized from `HyphAeon` [35] mix all non-gapped species at each homologous codon column using pairwise inter-species distances, and central-leaf-referenced shared-path weights read out a post-attention site summary invariant to taxon order and alignment size (*N ≥* 4; Fig. 5A; Supplementary Text S3). Combining that alignment summary with the *K* = 4 `ESM-2` prior *w*_0,*i*_(*a*), its across-clade spread *σ*_*i*_, prior entropy *H*_*i*_, and non-gap column branch depth *T*_*i*_, a lightweight neural head predicts site fitness *w*_*i*_(*a*) = *γ*_*i*_*w*_0,*i*_(*a*)+*η*_*i*_(*T*_*i*_)Δ*h*_*i*_(*a*), unit-mean synonymous speeds *α*_*i*_, and excess diversifying multipliers *ω*_*i*_ *≥* 1 [36]. Here *γ*_*i*_ *>* 0 scales the fold prior locally, Δ*h*_*i*_(*a*) captures family-specific residue preferences missed by `ESM-2`, and Empirical-Bayes shrinkage weight *η*_*i*_(*T*_*i*_) = *T*_*i*_*/*(*T*_*i*_ + *τ*_*i*_) *∈* [0, 1) shrinks shallow or gapped columns smoothly back to the prior (*η*_*i*_(0) = 0). Natural alignments provide no ground-truth fitness vectors *w*_*i*_(*a*) for direct regression, so Rung 3 learns end-to-end by differentiating an exact physical forward model [37]: predicted (*w*_*i*_, *α*_*i*_, *ω*_*i*_) assemble the reversible 61 *×* 61 rate matrices *Q*_*i*_ in Eq. (1), and gradients backpropagate through 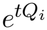 from Felsenstein tree log-likelihood. Scoring the same taxa read by the encoder would allow invariant columns to memorize Δ*h*_*i*_(*a*^*\**^) *→* + *∞*. Each training tree is therefore cut across an internal branch into an input clade (fed to the encoder) and a disjoint held-out clade (scored by conditional Felsenstein likelihood). Substitutions in held-out lineages penalize overconfident shifts and calibrate predicted conservation to branch depth *T*_*i*_. Rung 4 then freezes Rung 3 and expands *E*(**s**) with sparse pairwise epistatic couplings (Fig. 5B; Supplementary Text S4) in Eq. (2).

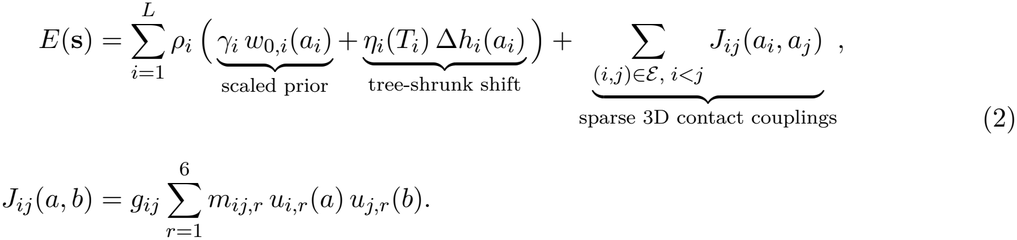

Here *ρ*_*i*_ tempers single-site fitness at heavily coupled positions, ℰ is a sparse graph of contacting or co-evolving site pairs, and each 20 *×* 20 coupling table *J*_*ij*_(*a, b*) combines six site-specific chemical profiles *u*_*i,r*_(*a*) weighted by pair strengths *m*_*ij,r*_ and a non-negative sparsity gate *g*_*ij*_. Equation (2) nests the entire fitness hierarchy in one expression: zeroing the contact gates (*g*_*ij*_ = 0 with *ρ*_*i*_ = 1) reduces *E*(**s**) to Rung 3, further zeroing the alignment shift (*η*_*i*_ = 0 with uniform prior scale *γ*_*i*_ = *β*_0_) recovers Rung 2a’s fold potential, and setting *β*_0_ = 0 recovers the flat fitness baseline of Rungs 0 and 1 (Table 1; Supplementary Text S1–S4). Instead of fitting 200 *L*(*L −* 1) dense parameters across distant residue pairs, Rung 4 restricts ℰ to ~ 8.6 candidate pairs per site by merging backbone neighbors ( |*i − j*| *≤* 2), the six strongest long-range `ESM-2` structural contacts per site, and up to four ancestry-whitened co-varying pairs [38]. Across unseen test proteins, ℰ recalls 65.2% of *<* 6 Å C*α* contacts with 1.66*×* branch-adjusted sister co-substitution enrichment (Supplementary Text S4). Length-independent neural heads (206,808 parameters; Table S2) combine local site context with a six-channel physical basis spanning charge, hydropathy [39], aromaticity, and asymmetric residue volume excess versus cavity deficit to emit *u*_*i,r*_(*a*), *m*_*ij,r*_, and *g*_*ij*_. Across 100 unseen test proteins (18,784 active 3D contacts), that physical basis and coupled tree training separate homotypic core packing (Mode 4, 90.5% of contact Frobenius energy) from hydrophobic–polar co-substitution switching (Mode 6, 83.6% of signed co-substitution work), alongside steric volume, formal-charge electrostatics, and local secondary-structure channels (Fig. 5C). Summed across all six channels, opposite-charge salt bridges outscore like-charge clashes on 95.1% of active 3D contacts and complementary bulky–small pairs outscore steric clashes on 76.4% (Supplementary Text S4).

In a folded protein, an amino acid’s baseline preference for a buried core or polar surface is already captured by its single-site profile *w*_*i*_(*a*), so a pairwise coupling *J*_*ij*_(*a, b*) should measure only how partner *j* shifts site *i* when *j* departs from its usual equilibrium state (∑ _*b*_ *π*_*j*_(*b*)*J*_*ij*_(*a, b*) = 0). That separation reveals a fundamental blind spot of inferring epistasis from a single gene tree alone. At a locked structural contact such as a buried salt bridge or hydrophobic core pair, neither partner substitutes across extant mammals because single mutations are deleterious and simultaneous double switches are rare. Single-site conservation *w*_*i*_ already explains why both positions stay fixed on the tree, so phylogenetic likelihood carries almost no signal for what would happen if both residues mutated together, and sparsity penalties prune invariant core contacts away. Frozen `ESM-2` supplies that missing structural counterfactual: across millions of diverse folds, masking both contacting positions reveals which off-wild-type pairs (such as a charge-inverted salt bridge versus a like-charge clash) remain physically compatible. During training, Rung 4 therefore pairs on-tree co-evolution at variable contacts with structural distillation from double-masked `ESM-2` contact tables at conserved contacts, calibrated on held-out validation trees without mutational-scanning labels (Supplementary Text S4–S5). Across unseen test proteins, the edge gate *g*_*ij*_ prunes roughly two-thirds of candidate pairs (3.1 active contacts retained per site) while preserving 74% of in-graph conserved 3D contacts (85% across `ProteinGym` targets).

Adding explicit pair couplings to single-sequence priors creates the opposite challenge at polymorphic contact hubs, where `ESM-2` marginals already reflect the average stabilization of surrounding neighbors. Stacking *J*_*ij*_ directly onto *w*_*i*_ at variable hubs would double-count local packing and over-constrain sequence evolution. Rung 4’s site attenuation factor *ρ*_*i*_ resolves that overlap by gently tempering single-site fields at polymorphic, strongly coupled hubs while leaving invariant sites at full purifying strength 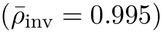. Because mutating a single codon alters interactions only across its active 3D neighbors in ℰ, local fitness shifts Δ*E* evaluate in a few operations per site and preserve exact 61^*L*^ detailed balance across all unseen test proteins (Supplementary Text S4).

Once *J*_*ij*_(*a*_*i*_, *a*_*j*_) couples contacting sites, Felsenstein’s pruning no longer factors into *L* independent 61 *×* 61 exponentials, and the full 61^*L*^ *×* 61^*L*^ branch transition matrix *e*^*tQ*^ (61^*L*^ *>* 10^89^ at *L* = 50) cannot be exponentiated directly. We instead write the branch transition probability *P* (**y** | **x**, *t*) as an expectation over continuous-time substitution histories ℋ stepping from **s**_0_ = **x** to **s**_*m*_ = **y** across *m* single-codon jumps (Supplementary Text S5). Using frozen site-independent Rung 3 (*Q*_0_) as a proposal process, each codon site draws an endpoint-conditioned trajectory from *x*_*i*_ to *y*_*i*_ via 61 *×* 61 Poisson uniformization bridges [40] (384-step numerical cap with zero rejected paths). Sorting the *L* site timelines forms a joint sequence history *ℋ* with importance weight *W* (*ℋ*) in Eq. (3), where 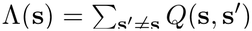 is the total sequence exit rate.

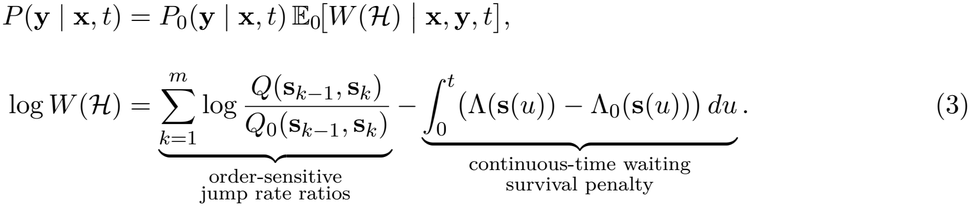

Because each jump modifies exit rates only at the mutating site and its active partners, log *W* (ℋ) evaluates in linear time, rewarding trajectories in which a permissive partner substitutes first while accounting for intermediate waiting times. On two-codon 3,721-state contacts in `TPK1`, 4,096-bridge integration tracks exact coupled matrix exponentials closely (3.6 *×* 10^*−*5^ nats at 99.8% effective sample size [ESS] on `Lys169–Glu230`, Fig. 6C; +1.77-nat exact salt-bridge transition lift at 96.2% ESS on `Asp54–Arg76`). During training, Rung 4 maximizes the *M*-bridge lower bound [41] across held-out clade branches (*M* = 4 train, *M* = 8 validation). At test time on an unseen alignment, predicting *E*(**s**) requires zero bridge sampling or refitting: one deterministic forward pass outputs all site fields, *ρ*_*i*_, and *J*_*ij*_(*a, b*) in 0.85 s median cached runtime (0.89 s mean: 0.78 s Rung 3 encoder plus 0.10 s coupling head after 1.83 s median *K* = 4 `ESM-2` extraction). Those outputs support closed-form Δ*E* variant scoring and coupled simulations directly, while *M* = 64 bridges evaluate coupled branch likelihoods. Keeping neural inference inside *E*(**s**) preserves component-level interpretability: Δ*E* decomposes into fold prior versus alignment shift (*w*_0,*i*_ versus *η*_*i*_Δ*h*_*i*_), attenuation (*ρ*_*i*_), and inspectable 20 *×* 20 contact tables *J*_*ij*_(*a, b*), while *Q* separates DNA mutation (*κ, π*_0_, *α*_*i*_), turnover (*ω*_*i*_), and path weights *W* (ℋ). Moreover, any amino-acid potential *E*(**a**(**s**)) over bounded-degree neighborhoods (including multimer contacts, three-body active-site triads, local neural neighborhood potentials, or cooperatively tracked folding thresholds [42]) preserves 61^*L*^ detailed balance and trains under the same bridge estimator (Supplementary Text S6).

**Figure 6:**
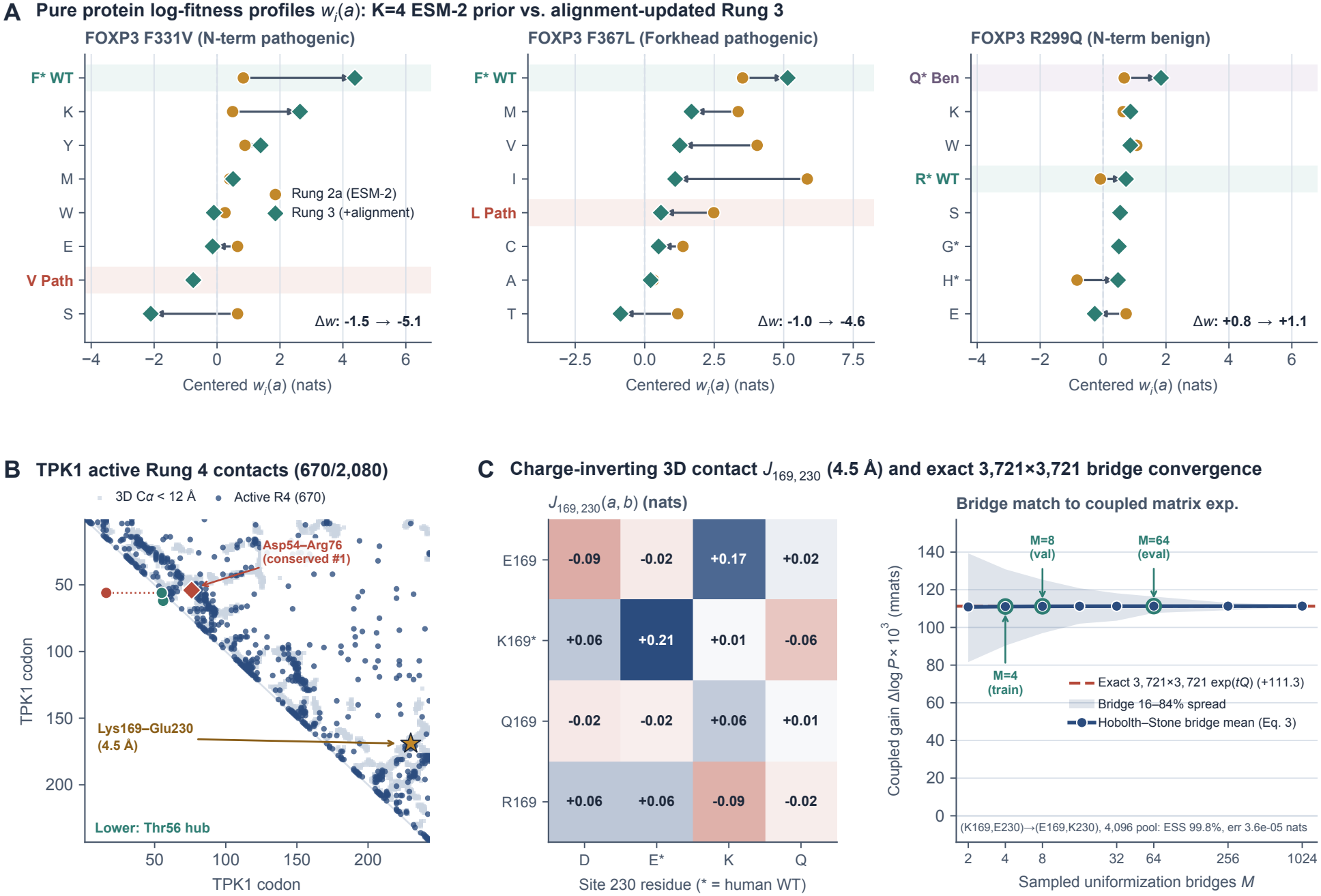
Alignment-updated site profiles, sparse 3D contact maps, and path-integral convergence. (**A**) Site log-fitness profiles *w*_*i*_(*a*) at Rung 2a versus Rung 3 across pathogenic (F331V, F367L) and mammal-tolerated benign `(R299Q) FOXP3 ClinVar` positions. (**B**) Active `TPK1` Rung 4 couplings (670 edges) overlaid on 3D C*α* contacts (*<* 12 Å), including conserved salt bridge `Asp54–Arg76` and co-evolving contact `Lys169–Glu230`. (**C**) Learned coupling matrix *J*_169,230_(*a, b*) across observed mammalian residues and convergence of the bridge likelihood estimator to the exact two-codon matrix exponential.

Applied zero-shot to `FOXP3` and `TPK1` with one fitted tree scale *λ*, Rungs 3 and 4 close Rung 2a’s regulatory gap and capture compensatory 3D contacts (Table 2; Figs. 4 and 6). On `FOXP3`, Rung 3 lifts whole-gene likelihood above 867-parameter `FEL` and 868-parameter `ExcessFEL` by raising N-terminal per-codon gain (1–336) from +0.68 to +4.52 nats. Pathogenic penalties rise 3.4-fold at `F331V` and 4.6-fold at `F367L` while sparing mammal-tolerated `R299Q` (Fig. 6A), and 100% of Forkhead draws fold in `ESMFold`. Rung 4 retains 1,281 active edges on `FOXP3` (68% pruning, led by zinc-finger contact `Cys199–Cys204`) and 670 on `TPK1`, adding +150.1 and +65.8 sister-cherry nats over Rung 3 while lowering simulation JSD to 0.0581 and 0.0505. On `TPK1`, active couplings capture both conserved salt bridge `Asp54–Arg76` (||*J*||_*F*_ = 20.66, rewarding charge-inverted `Arg54–Glu76` by +1.95 nats) and co-evolving 4.5 Å contact `Lys169–Glu230` (Fig. 6B–C). Conditioning on mammalian conservation trades some correlation with acute cell-culture `TPK1` activity (*ρ* = 0.309 *→* 0.225) and lowers single-gene `FOXP3 ClinVar` AUROC (0.860 *→* 0.783). Across `FOXP3`’s 45 alleles, 19 lie in Forkhead (337–421), 24 (17 benign) lie in N-terminal 1–336, and 2 benign alleles lie in 422–431, so stronger N-terminal conservation increases penalties where benign alleles cluster.

### Proteome-Scale Generalization and Co-Evolution Across Unseen Gene Families

Across all 1,129 held-out mammalian alignments (517 *<* 30%-identity clusters) and a stratified 100-gene benchmark (78 clusters), zero-shot Rung 3 (~ 1 s per gene with one fitted tree scale *λ*) substantially improves tree and variable-site likelihoods over classical codon models (Fig. 7A; Table 3). To test whether the neural encoder learns cross-site evolutionary patterns beyond weighted column counting, we compare against recalibrated Empirical-Bayes Dirichlet shrinkage (`EB-Dirichlet`) across four sequence-weighting schemes (Supplementary Text S6). Under strictly out-of-sample clade prediction, where context priors and parameters are inferred exclusively from an input clade before scoring a disjoint held-out clade, Rung 3 beats `EB-Dirichlet` on 99 of 100 genes regardless of weighting scheme (*p ≤* 2.9 *×* 10^*−*14^; secondary plug-in information criteria in Supplementary Text S6). As context depth drops from 48 to 4 species, average shrinkage 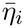 contracts smoothly from 0.93 toward the `ESM-2` fold prior (0.67; Fig. 7C).

**Table 3:** Mammalian proteome benchmark across unseen gene families (*<* 30% identity). Phylogenetic columns report fitted parameters, median post-`ESM-2` runtime (1.83 s median MPS prior extraction in row 1, IQR 0.99–2.54 s), full-tree log-likelihood per column, and sister-cherry variable-amino-acid score (100 unseen genes; midpoint-rooted NJ `EB-Dirichlet` shown, leaf-referenced *−* 46.57*/ −* 3.63). Strict out-of-sample clade log-likelihood is *−* 0.6854 nats/codon at Rung 3 versus *−* 0.7143 for midpoint-NJ `EB-Dirichlet`. Generative and clinical columns report simulation JSD (30 genes), unseeded equilibrium median TM-score in `ESMFold/OmegaFold` (17 genes, *n*=68), `ClinVar` AUROC (85,955 all / 5,868 unseen), and primary 100% carrier-free mammalian CPD positive contrast rates (476 all / 28 unseen). ^*\**^Cached Rung 3+4 pass takes 0.85 s (+3.1 s for 64-bridge sister scoring, +18,491 nats over Rung 3; +1,602 nats on 97*/*100 genes under context-only held-out clade cherries); exact 61^*L*^ tree pruning and site-factorized Var-AA are intractable (`– –`), with normalized 1-body `Static-Medoid R4` directly above. ^*†*^`AlphaMissense` covers 14,442 all / 891 unseen (15.2%) canonical-transcript variants (Rung 3 scores 0.931 on that 891 subset). ^*‡*^Primary 100% carrier-free positive rates (214*/*476 = 45.0% overall, 214*/*329 = 65.0% non-zero, 64.7%*/*68.4% active contacts; 194-cluster *p* = 7.6 *×* 10^*−*6^ overall, unseen *n*=28 n.s. at *p* = 0.16; carrier-included: 65.0%*/*57.1%).

| Model | Par/g | Time/g | Tree LL | Var-AA | Sim JSD | Fold TM | CV All/< 30% | CPD All/< 30% |
|---|---|---|---|---|---|---|---|---|
| K=4 ESM-2 (650M) (prior) | 0 | 1.83 s | — | — | — | — | 0.911/0.903 | 0%/0% |
| AlphaMissense (pop.-cal.) | — | — | — | — | — | — | 0.964/0.961<sup>†</sup> | — |
| Rung 0: MG94+MultiHit | 5.0 | 11.6 s | −49.31 | −4.90 | 0.086 | 0.138/0.076 | — | 0%/0% |
| Rung 1: MG94+FEL | 834.7 | 86.0 s | −45.09 | −4.22 | — | 0.138/0.076 | — | 0%/0% |
| Rung 2a: +K4 ESM-2 | 6.0 | 96.0 s | −46.50 | −4.25 | 0.080 | 0.864/0.662 | 0.915/0.905 | 0%/0% |
| Rung 2a + Γ<sub>4</sub> | 7.0 | 165.1 s | −45.71 | −4.24 | — | — | — | 0%/0% |
| EB-Dirichlet (midpoint-NJ) | 1.0 | 1.14 s | −45.42 | −3.48 | — | — | — | 0%/0% |
| Rung 2b: +ExcessFEL | 835.7 | 89.7 s | −43.27 | −3.84 | — | — | — | 0%/0% |
| Rung 3: HyphAeon (Site) | 1.0 | 1.03 s | −43.44 | −3.50 | 0.049 | 0.869/0.633 | 0.932/0.935 | 0%/0% |
| Static-Medoid R4 (1-body) | 1.0 | 1.05 s | −43.05 | −3.31 | — | — | — | — |
| Rung 4: HyphAeon (Sparse-J) | 1.0 | 0.85 (3.1) s<sup>*</sup> | —<sup>*</sup> | —<sup>*</sup> | 0.043 | 0.855/0.631 | 0.934/0.936 | 45.0%/46.4%<sup>‡</sup> |

**Figure 7:**
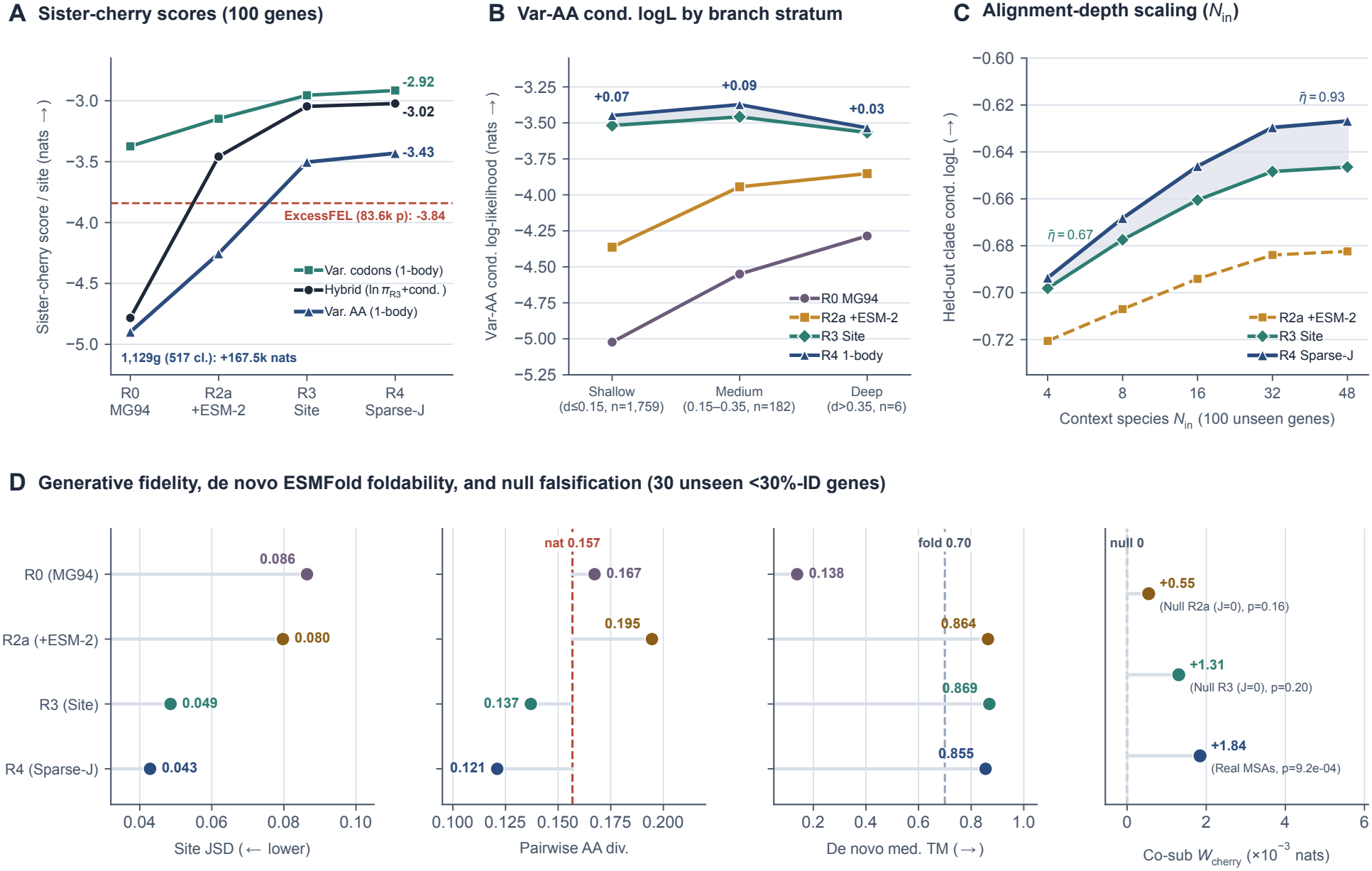
Generalization, alignment-depth scaling, and generative checks across unseen mammalian gene families (*<* 30% identity). (**A**) Sister-species conditional log-likelihood (normalized 1-body `Static-Medoid` R4 for variable sites; joint 64-bridge score for hybrid Rung 4) across 100 unseen genes (78 clusters; `ExcessFEL` dashed) and leave-clade-out gain across all 1,129 unseen genes (517 clusters). (**B**) Normalized variable-amino-acid conditional log-likelihood stratified by sister-branch divergence (`Static-Medoid R4` at Rung 4; *n* = 1,759 shallow, 182 medium, and 6 deep cherries). (**C**) Held-out target-clade log-likelihood and Empirical-Bayes shrinkage 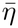 as context species increase from *N*_in_ = 4 to 48. (**D**) Simulation JSD, pairwise divergence, unseeded `ESMFold` TM-score, and co-substitution work *W*_cherry_ versus site-independent nulls across 30 unseen genes.

Adding sparse three-dimensional couplings via uniformization bridges improves held-out clade likelihood across 97% of the 1,129-gene corpus (*p* = 3.7 *×* 10^*−*86^) and sister-species likelihood on 99 of 100 benchmark genes (97 of 100 under strict out-of-sample clade conditioning; Fig. 7A–B; Table 3). Decomposing those branch gains separates static three-dimensional neighborhood context (`Static-Medoid R4`, where each site feels the average residue identity of its contacting partners) from dynamic, order-dependent co-substitution along a branch. Static neighborhood context accounts for 95% of Rung 4’s sister-species gain and drives the 12-bridge corpus gain across stratified held-out leaf pairs (Δℒ _1body,med_ = +177,335 nats versus Δℒ _dyn_ = *−* 9,868 nats against the central medoid at *M* = 12; bridge-scaling audit in Supplementary Text S5). Dynamic partner fluctuations on sister leaves add +965 nats (*p* = 1.8 *×* 10^*−*13^) alongside positive co-substitution work across the 517 corpus clusters (*p* = 1.3 *×* 10^*−*66^; Supplementary Text S5–S6). Evolving synthetic 64-species alignments under site-independent Rungs 2a and 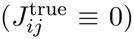 confirms specificity: dynamic coupling yields zero positive gain on all 30 held-out clade nulls, and sister co-substitution work vanishes (*p ≥* 0.16; Fig. 7D).

We next test whether models that fit trees also generate foldable proteins across 30 unseen families (23 clusters; Fig. 7D; Table 3). Along 64-species simulations from inferred ancestral roots, Rung 4 achieves the lowest column divergence from natural mammals (JSD = 0.043 versus 0.086 at Rung 0) and folds 94% of distant simulated tips (TM *≥* 0.70). Under the stricter test of drawing unseeded sequences directly from each model’s stationary equilibrium (~ 47% amino-acid divergence from wild type), flat rate models (`MG94` and `FEL`) fold 0 of 68 draws in both `ESMFold` and independent single-sequence `OmegaFold`. By contrast, preference-aware Rungs 2a–4 retain predicted wild-type folds on 82%–88% of draws in `ESMFold` and 37%–40% across all 17 folded families in `OmegaFold` (50%–53% on the 8 families where `OmegaFold` folds wild type confidently). Conditioning on clade alignments trades a few percentage points of unseeded foldability relative to 6-parameter Rung 2a in exchange for family-specific sequence conservation, with small, metric-dependent differences between Rungs 3 and 4 (Supplementary Text S6).

To test how long evolving proteins hold their three-dimensional structures, and how reversible codon trajectories compare at matched divergence against discrete protein diffusion (`EvoDiff` [16], tilted to target divergences), we evolve `TPK1` and `FOXP3` across progressively longer branches out to stationary equilibrium (Supplementary Figs. S2–S3; Supplementary Text S6). Sitewise `FEL` stretches structural half-life 25- to 142-fold in branch-length units simply by slowing conserved columns, yet once substitutions accumulate it drops below TM = 0.70 at the same sequence divergence cliff as uniform `MG94` (52%–59% on `TPK1`; 25%–27% on `FOXP3`) before collapsing into random coils. Rungs 2a–4 instead stay folded all the way to *t* = *∞* (TM *≈* 0.88–0.99). Across 15%–70% matched divergence on globular `TPK1`, Rungs 3 and 4 outperform `EvoDiff` `(MSA, Seq, and D3PM)` across five non-`ESM-2` judges (`ProGen2-Medium` [43], `ProteinMPNN` [44], `ProtBert` [45], `HMMER3` [46], and fold retention), preserving native structures roughly 18 percentage points deeper into sequence space (66%–70% versus ~ 51% divergence). On ultra-conserved mammalian `FOXP3` (2.3% Forkhead divergence), Rung 4 leads across 22%–35% divergence (TM = 0.883), whereas deeper exploration (*>* 35%) exceeds the clade’s evolutionary horizon and favors broader UniRef priors (Rung 2a, TM = 0.829 versus 0.195 for `EvoDiff-MSA`).

### Pure Fitness Differences Predict Clinical Variants and Mammalian Compensation

Pure protein log-fitness shifts Δ*E* = *E*(**s**^*’*^) *− E*(**s**) rank human disease mutations without clinical training labels across 85,955 unambiguous `ClinVar` missense alleles [24] (30,918 pathogenic and 55,037 benign across 11,181 genes; Fig. 8A; Table 3). Across the 5,868 variants in unseen *<* 30%-identity families (404 clusters), mammalian conditioning raises pooled AUROC from 0.903 (*K*=4 `ESM-2`) and 0.905 (Rung 2a) to 0.935 (Rung 3) and 0.936 (Rung 4; AUPRC = 0.864). Within-gene AUROC averaged across the 89 unseen genes carrying both classes likewise climbs from 0.890 to 0.914 at Rung 3 (0.909 at Rung 4). On the 891 unseen variants (15.2%) matching canonical transcripts in population-calibrated `AlphaMissense` [15], pooled AUROC rises from 0.882 (*K*=4 ESM-2) to 0.931 at Rung 3 versus 0.961 for AlphaMissense, closing 62% of the gap without allele-frequency supervision. Across the full 85,955-variant proteome, pooled AUROC climbs from 0.911 to 0.934 while within-gene AUROC stays flat (0.906 versus 0.900): proteome-wide pooled gains reflect cross-gene conservation calibration, whereas within-gene ranking gains concentrate in unseen families (Supplementary Text S6).

**Figure 8:**
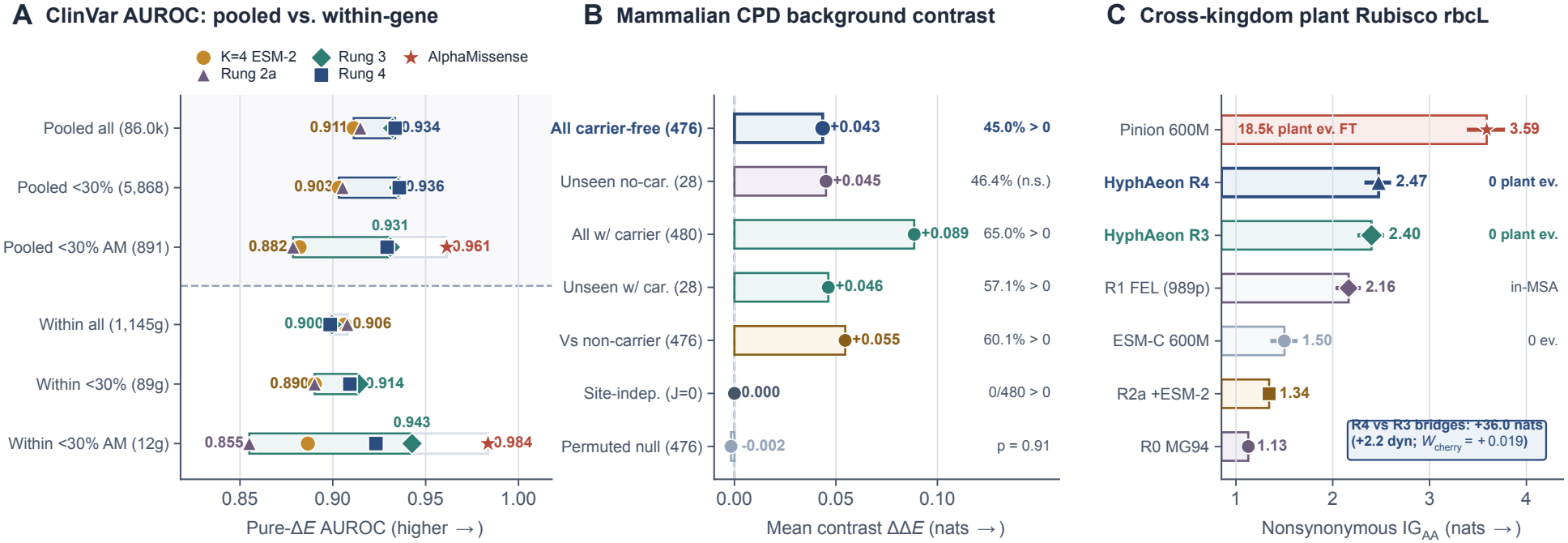
Zero-shot clinical variant ranking, mammalian compensatory background contrast, and cross-kingdom transfer to plant Rubisco. (**A**) ClinVar missense AUROC across pooled (85,955 total; 5,868 unseen) and within-gene (1,145 total; 89 unseen) cohorts alongside the `AlphaMissense-`matched subset (891 unseen). (**B**) Predicted background fitness contrast ΔΔ*E*_rescue_ across mammalian compensated pathogenic deviations under primary 100% carrier-free inference (476 all; 28 unseen, n.s.) and carrier-included baselines (480 all; 28 unseen). (**C**) Held-out nonsynonymous substitution information gain (IG_AA_ with 95% clade-bootstrap CIs) on plant chloroplast rbcL (4,657 substitutions across 257 clades).

Human disease mutations that appear natively as the wild-type residue in another mammal isolate epistatic background dependence, because every site-independent model assigns identical fitness shifts in both species (ΔΔ*E*_rescue_ *≡* 0) [47]. We evaluate Rung 4’s predicted background contrast across all 480 such mammalian compensated pathogenic deviations (28 in unseen *<* 30%-identity clusters; Fig. 8B; Table 3). Under our primary carrier-free test, every non-human mammal carrying the allele is excised before medoid selection, `ESM-2` extraction, contact-graph construction, and alignment encoding (476 testable cases). Conserved-contact distillation preserves three-dimensional couplings even when carrier excision leaves focal sites invariant, predicting positive background contrasts on 45.0% of all 476 cases (214*/*476; 65.0% of 329 non-zero contrasts and 64.7% of 326 active contacts; median 0.000 nats, mean +0.043 nats, cluster Wilcoxon *p* = 7.6 *×* 10^*−*6^). The small unseen cohort (*n* = 28) shows matching positive rates (46.4% overall, 68.4% of active contacts, mean +0.045 nats, median 0.000) though sample size is underpowered for significance (*p* = 0.16; carrier-included baselines reach 65.0% [312*/*480] overall and 57.1% unseen; Supplementary Text S6).

### Combinatorial Multi-Mutant Fitness and Epistasis Across ProteinGym

Single-mutant and combinatorial deep mutational scans probe different regimes of the protein fitness landscape (Table 4; Fig. 9A). Across 66 single-mutant human `ProteinGym` assays [48], acute cell-culture readouts primarily test whether a mutated chain still folds in vitro, so single-sequence *K* = 4 `ESM-2` (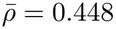) and Rung 2a (0.452) outscore mammalian-conditioned Rungs 3 and 4 (0.392 and 0.387), which also penalize organismal regulatory conservation. That ordering reverses as mutations accumulate across all 69 combinatorial multi-mutant assays in `ProteinGym v1.3` (1.84 million variants spanning depths *k* = 1 to 44 across 66 eukaryotic, bacterial, and viral proteins). Because single-sequence `ESM-2` sums independent site marginals without tracking shifting neighbor chemistry, its correlation drops sharply once five or more positions mutate together (`Depth 5+` *ρ*_*s*_ = 0.212). Raw reversible Rung 4 instead holds *ρ*_*s*_ = 0.355 at `Depth 5+`, matching per-family-fitted GEMME [49] and `TranceptEVE-L` [50] and outscoring Rung 2a at every depth across deep-mutagenesis targets, even though strong alignment penalties at *k* = 1 hold its overall protein-averaged score across all 69 assays to 0.478.

**Table 4:** Zero-shot combinatorial multi-mutant prediction on ProteinGym v1.3 (Holdout-47 / All-69, 1.84M variants) and double-mutant folding epistasis on EpistasisBench (50 domains, 50,812 pairs). Aggregated from the official `ProteinGym v1.3` per-assay Spearman table [17, 48] across identical assay sets; `HyphAeon-Gen` columns list `Holdout-47` (zero `Dev-22` overlap, 45 groups) alongside `All-69` (67 groups), with `Depth` 2/5+ over all 69 assays (*n*=67, 9). ^*\**^Median Rung 4 coupling-head runtime per target after cached encoding (0.85 s median full cached Rung 3+4 pass).

| Model | Target fit | UniProt H47/69 | SelBal H47/69 | D2 | D5+ | Epist. *ρ<sub>s</sub>*/AUC | Time |
|---|---|---|---|---|---|---|---|
| EVmutation [13] | Potts (per-MSA) | 0.476/0.463 | 0.408/0.404 | 0.273 | 0.329 | — | min–h |
| EVE (ens.) [52] | Variational (per-MSA) | 0.514/0.516 | 0.446/0.447 | 0.273 | 0.331 | — | h (GPU) |
| ESM-2 (650M) [14] | Single-seq (0 fit) | 0.503/0.506 | 0.353/0.382 | 0.268 | 0.212 | 0.000/0.500 | < 1 s |
| GEMME [49] | Epist. trace (per-MSA) | 0.533/0.538 | 0.463/0.464 | 0.276 | 0.351 | — | s–min |
| TranceptEVE-L [50] | PLM + per-MSA | 0.530/0.528 | 0.469/0.469 | 0.278 | 0.354 | — | h (GPU) |
| PoET [17] | MSA PLM (200M+) | **0.547**/**0.546** | **0.478**/**0.483** | — | — | — | min |
| ESM-2 pair contacts | 20×20 masked pairs | — | — | — | — | +0.202/0.633 | min–h |
| Rung 2a: +K4 ESM-2 | Reversible (0 fit) | 0.477/0.503 | 0.322/0.362 | 0.302 | 0.201 | 0.000/0.500 | < 1 s |
| Rung 3: HyphAeon (Site) | Reversible (0 fit) | 0.464/0.472 | 0.371/0.383 | 0.282 | 0.340 | 0.000/0.500 | 0.73 s |
| Rung 3 + Blind EB (*J<sub>ij</sub>*=0) | Site + EB (0 fit) | 0.524/0.539 | 0.406/0.430 | 0.316 | 0.342 | 0.000/0.500 | 0.73 s |
| Rung 4 (no distill., raw) | Co-evol. only (0 fit) | 0.471/0.476 | 0.375/0.382 | 0.284 | **0.355** | −0.053/0.477 | 27 ms<sup>*</sup> |
| Rung 4 (Sparse-J, raw) | Distilled (0 fit) | 0.471/0.478 | 0.377/0.388 | 0.285 | **0.355** | +0.135/0.599 | 29 ms<sup>*</sup> |
| Rung 4 (Sparse-J + Blind EB) | Distilled + EB (0 fit) | 0.528/0.544 | 0.411/0.437 | **0.319** | 0.353 | +0.135/0.599 | 29 ms<sup>*</sup> |

**Figure 9:**
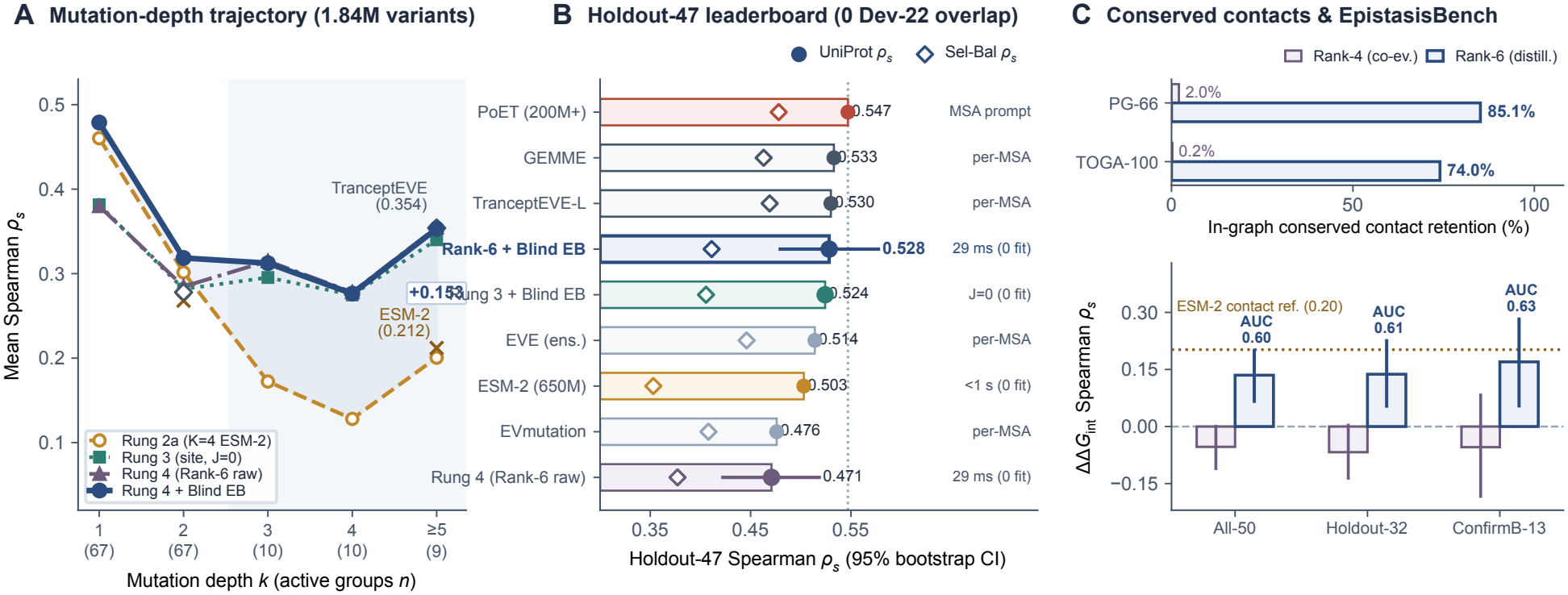
Zero-shot combinatorial variant ranking and conserved-contact epistasis across ProteinGym and EpistasisBench. (**A**) Mean Spearman *ρ*_*s*_ by mutation depth (*k* = 1 … *≥* 5; active protein group counts *n* in parentheses) across 69 multi-mutant assays. (**B**) Protein-averaged (`UniProt`, filled circles; 95% hierarchical bootstrap CIs) and selection-balanced (open diamonds) Spearman *ρ*_*s*_ across the 47 held-out assays (`Holdout-47`, zero `Dev-22` calibration overlap) using matched official comparators, including site-only `Rung 3 + Blind EB` (*J*_*ij*_=0). (**C**) In-graph conserved 3D contact retention across 100 unseen mammalian genes and 66 `ProteinGym` targets (top), plus double-mutant ΔΔ*G*_int_ correlation (95% bootstrap CIs), pooled epistasis AUROC, and direct `ESM-2` contact reference across 50 folding domains and held-out subsets (bottom).

That contrast across mutation depths reflects a simple physical division: shallow single mutants in conserved columns often tolerate local substitutions predicted by `ESM-2`, whereas multi-mutant combinations depend on evolutionary constraint and contact coupling. To combine both signals for variant ranking, a lightweight alignment-polymorphism readout (`Blind EB`, calibrated once on a 22-assay development split without target labels; Eq. S12) weights single-sequence fold tolerance more heavily at shallow depths and low-diversity columns while keeping all pairwise couplings ΔΔ*E*_*ij*_ intact. Because that weighting depends on mutation count *k*, `Blind EB` defines a depth-dependent ranking score instead of a stationary codon potential. Across the 47 held-out assays strictly separate from that calibration split (`Holdout-47`, 44 proteins), `Blind EB` lifts site-only Rung 3 from 0.464 to 0.524 and coupled Rung 4 from 0.471 (95% CI [0.422, 0.518]) to 0.528 ([0.479, 0.577]; paired EB gain +0.057, *p <* 2 *×* 10^*−*4^). Across all 69 assays, those scores reach 0.539 and 0.544, with Rung 4’s paired advantage over Rung 3 reaching +0.012 at `Depth 5+` (Table 4; Fig. 9B). Evaluated zero-shot on matched official `ProteinGym v1.3 Holdout-47` splits, `Rung 4 + Blind EB` outperforms `EVmutation` (0.476), `ESM-2 (650M)` (0.503), and `EVE` (0.514), while matching per-family-fitted `TranceptEVE-L` (0.530) and `GEMME` (0.533). Only 200M+-parameter `PoET` retains a lead on protein-averaged (0.547) and selection-category averages (0.478, alongside `GEMME` 0.463 and `TranceptEVE-L` 0.469 versus 0.411). Across non-mammalian targets (46 assays) and the 27 assays strictly *<* 30% identical to both mammalian `TOGA` and `HyphAeon` pretraining, `Rung 4 + Blind EB` scores 0.523 (tying `GEMME` at 0.523) and 0.489 (ahead of `ESM-2` 0.441, `EVmutation` 0.463, `EVE` 0.466, and `TranceptEVE-L` 0.483; Supplementary Text S6).

Mega-scale proteolysis stability scans across 50 folding domains (`EpistasisBench`, 50,812 double mutants [51]) isolate pairwise thermodynamic epistasis directly, where every site-independent model predicts zero interaction (*ρ*_*s*_ = 0, AUROC = 0.500; Table 4; Fig. 9C). Because buried core contacts in compact domains rarely substitute across extant orthologs, training Rung 4 on tree likelihoods alone retains only 2% of in-graph conserved contacts across `ProteinGym` targets and misses double-mutant thermodynamic coupling (ΔΔ*G*_int_ *ρ*_*s*_ = *−* 0.053, AUROC = 0.477). Preserving 85% of in-graph conserved 3D contacts through structural contact distillation captures two-thirds of direct double-masked `ESM-2` coupling (*ρ*_*s*_ = +0.202, AUROC = 0.633) inside a 29 ms single-pass reversible head. Across all 50 domains, double-mutant interaction correlation reaches *ρ*_*s*_ = +0.135 with 0.599 pooled epistasis AUROC, and that gain persists on strictly `TOGA`-disjoint domains (*ρ*_*s*_ = +0.104). Pairwise ΔΔ*E*_*ij*_ correlation remains near zero across non-stability combinatorial assays (*ρ*_*s*_ = +0.012), consistent with distilled couplings that specifically capture three-dimensional fold stabilization (Supplementary Text S6).

### Zero-Shot Cross-Kingdom Generalization Against Neural Evolutionary Models

Because `HyphAeon-Gen` defines a complete reversible 61^*L*^-codon continuous-time Markov generator *Q*(**s** *→* **s**^*’*^) with a closed-form equilibrium *π*(**s**), every specialized prediction made by recent large non-reversible neural evolutionary models reduces to a readout of our frozen 1.37M-parameter mammalian checkpoint. The converse does not hold: none of those task-specialized networks satisfies detailed balance, prunes over hidden ancestors for phylogenetic tree likelihoods, or generates unseeded folded proteins from equilibrium (Table 5; Supplementary Text S6). To compare without selecting favorable datasets, we evaluate our frozen mammalian weights (0 plant, bacterial, or Pfam training alignments) on the released test suites and scoring scripts of 600M-parameter `Pinion` [19] and 300M- to 650M-parameter `PEINT` [20] (using our amino-acid-marginalized reversible Markov form on Pfam protein alignments). For closed-weights 2.2B-parameter `PhyloCodon` [21], we reconstruct its masked-tip codon task across 50 single-copy bacterial genes (15,216 masked tip codons) from its three `GTDB` r226 holdout clades (`Enterobacteriaceae, Bacillaceae`, and high-GC `Streptomycetaceae`).

**Table 5:** Published cross-kingdom benchmark comparisons against non-reversible neural evolutionary models. Frozen mammalian-trained `HyphAeon-Gen` (0 plant, bacterial, or Pfam training alignments) is evaluated on the published benchmark tasks of `Pinion, PhyloCodon`, and `PEINT`. Unseeded *π*(**s**) foldability reports matched 17-gene (*n*=68) pass rates at TM *≥* 0.70 in `ESMFold/OmegaFold`. ^*†*^Pfam no-hit 512-leaf simulation JSD under the shared `CherryML` amino-acid baseline.

| Property / Benchmark | HyphAeon-Gen | Pinion [19] | PhyloCodon [21] | PEINT [20] |
|---|---|---|---|---|
| Active trained params | 1.37M (+650M frozen ESM-2) | 600M (ESM-C FT) | 2.2B | 300M–650M |
| Hardware / corpus | 1 workstation; mammals | Multi-GPU; per-gene | Multi-GPU; 82k bact. | Multi-GPU; 14.5k Pfam |
| Reversible & tree LL | Yes (61<sup>*L*</sup> bal., *π*(**s**)) | No (branch hazard) | No (AA-cond.) | No (autoreg.) |
| De novo *π*(**s**) fold | Yes (82.4%/39.7% TM ≥ 0.7) | No | No | No (needs root seq) |
| Plant rbcL IG<sub>AA</sub> | 2.40/2.47 (0 ev.; ESM-C 1.50) | 3.59 (18.5k in-fam. FT) | — | — |
| Bact. S9 IG<sub>AA</sub> | 1.81/1.82 (0 ev.; ESM-C 1.76) | 2.72 (in-family FT) | — | — |
| Bact. 50-gene tip | Uncond. 61-cod.: −1.95 LL | — | No uncond. 61-cod. LL | — |
|  | Given AA: 59.2%/60.9% (F61) | — | Given AA: 58.4–84.5% | — |
| Pfam JSD (seen) | R2a 0.313; R3 0.341 | — | — | ESM-2 0.289; ESM-C 0.277 |
| Pfam JSD (no-hit) | R2a 0.363; R3 0.379 (0.481<sup>†</sup>) | — | — | ESM-2 0.375; ESM-C 0.338 |

`Pinion` predicts which nonsynonymous mutation happens next from a parent sequence by fine-tuning `ESM-C` `(600M)` separately on each gene family, scored across 4,657 held-out plant Rubisco `rbcL` substitutions (*L* = 492; Fig. 8C) and 2,329 substitutions across five bacterial ribosomal S9 phyla. Among all 19*L* candidate single-amino-acid moves from the parent (9,348 on `rbcL`), amino-acid information gain IG_AA_ = log[19*L · P* (*k*_obs_, *a*_obs_)] measures log-fold probability enrichment above random guessing (0 nats). With zero plant or bacterial training events, mammalian-trained Rungs 3 and 4 concentrate probability 11.0*×* and 11.9*×* above random on `rbcL` (2.401 and 2.474 nats; 6.1*×* and 6.2*×* [1.807 and 1.817 nats] on `S9`). Across all held-out events, Rung 4 ranks the true destination amino acid among the top three of nineteen choices at its site 82.2% of the time on `rbcL` (76.8% on `S9`). That zero-shot pass beats both zero-shot `ESM-C (600M)` (1.501 nats, 4.5*×* on `rbcL`; 1.755 on `S9`) and 989-parameter alignment-fitted `FEL` (2.164 nats, 8.7*×*; +341.4 nats higher tree likelihood than `ExcessFEL`). Fine-tuning `Pinion` on 18,452 in-family `rbcL` substitutions raises mean IG_AA_ to 3.590 nats (36.2*×*; 2.718 on `S9`), yet event-level stratification clarifies what drives that aggregate gap. Over half of `rbcL` test events (55.7%, *n* = 2,593) toggle into recurrent amino acids already observed *≥*11 times at that column in `Pinion`’s training alignment, where memorizing recurrent family toggles gives `Pinion` a wide lead (4.935 versus 3.387 nats; Rung 4 wins 10.0% of events). Across the 1,018 `rbcL` substitutions (21.9%) that introduce a novel amino acid never observed at that column in the training alignment, however, `Pinion`’s score drops to 0.662 nats, below its own context-free baseline (1.027). On those novel substitutions, zero-shot mammalian Rung 4 averages 0.357 nats and outscores fine-tuned `Pinion` event-by-event 46.2% of the time (47.8% at polymorphic columns with Rung 3; 22.3% overall on `rbcL` and 27.7% on `S9`). At 100%-invariant training columns that mutate in held-out plants (*n* = 322), Rung 4 still identifies destination residue chemistry (IG_AA|site_ = +0.67 nats) while paying the site-rate penalty (IG_site_ = −1.52 nats) needed to keep invariant columns stationary across a reversible phylogeny. `Pinion` avoids that stationary constraint only by requiring thousands of per-gene training events and giving up tree likelihoods and *π*(**s**).

`PhyloCodon` trains 2.2B parameters across 82,349 bacterial genomes for one conditional task: predicting which synonymous codon encodes an already-known target amino acid at a masked tree tip [21]. Conditioning `HyphAeon-Gen`’s 61-codon tip posterior on the target amino acid solves that same task with zero bacterial training genomes (59.2% accuracy under `F3×4`; 60.9% overall and 66.4% in 70%-GC `Streptomycetaceae` under empirical `F61`). `PhyloCodon` achieves higher synonymous accuracy on close bacterial relatives (58.4%–84.5% across conservation strata) because bacterial-genome pretraining memorizes lineage-specific synonymous codon biases that our protein potential *E*(**a**(**s**)) treats as neutral. Because `PhyloCodon` requires the true target amino acid as an oracle input, however, it cannot predict nonsynonymous substitutions, rank clinical or mutational-scanning variants, compute phylogenetic tree likelihoods, or evolve proteins. `HyphAeon-Gen` models all 61 codons jointly without oracle amino acids and lifts unconditional masked-tip log-likelihood from *−*2.153 (`MG94`) and *−*2.111 (`FEL`) to *−*1.950 (Rung 3) and *−*1.945 nats/codon (Rung 4; parallel SARS-CoV-2 Spike transfer relative to 1.7 *×* 10^7^-genome `viral-dasm` [18] appears in Supplementary Text S6).

`PEINT` trains a 300M- to 650M-parameter autoregressive decoder across 14,498 Pfam alignments to predict descendant sequences *P* (**y** | **x**, *t*), evaluated by pairwise transition likelihoods (553 families) and by simulating 512-leaf alignments down 541 ancient Pfam trees [20]. Simulation realism is scored by conserved-column Jensen–Shannon distance (JSD *∈* [0, 0.833]) between simulated and natural leaves, anchored between an irreducible natural split floor (comparing two real 256-leaf halves of the same Pfam family yields 0.242 on training-homologous families and 0.284 on unseen zero-`BLASTP`-hit families) and site-homogeneous `LG` (0.533–0.541). On Pfam domains homologous to `PEINT`’s training set, `PEINT` wins on pairwise transition likelihood and closes 84% of the gap from LG to the natural split floor (JSD = 0.289 with `ESM-2` and 0.277 with `ESM-C`, versus 0.313 [76%] at Rung 2a and 0.341 [66%] at Rung 3). An unconstrained autoregressive decoder absorbs non-stationary drift across multi-billion-year divergences, whereas holding one stationary potential fixed across an ancient 512-leaf tree restricts sequence drift (most sharply at coupled Rung 4 under the shared `CherryML` [53] baseline, JSD = 0.481). Across `PEINT`’s 97 held-out Pfam families with zero `BLASTP` homology to its training set (natural split floor 0.284; LG 0.541), however, `PEINT` degrades sharply (+0.087 JSD loss, *p* = 6.1 *×* 10^*−*9^). Under matched `ESM-2` priors on those unseen families, two-scalar Rung 2a (JSD = 0.363, median 0.339, closing 69% of the gap to the natural floor) beats `PEINT` (`ESM-2`) (0.375, median 0.392). Zero-shot mammalian Rung 3 (0.379, median 0.350) likewise beats `PEINT` (ESM-2) on median JSD at *<* 0.5% of its trained parameter count, whereas `PEINT` (`ESM-C`) retains the lowest mean JSD (0.338). Autoregressive left-to-right decoding forfeits detailed balance and branch-length additivity (*P* (*t*_1_)*P* (*t*_2_) ≠ *P* (*t*_1_ + *t*_2_)), so `PEINT` cannot compute Felsenstein tree likelihoods, model 61-codon DNA genetics, score equilibrium Δ*E* landscapes, or fold de novo proteins without a starting ancestor.

### Reviving Phylogenetic Likelihoods Through Whole-Protein Fitness Potentials

The recent shift toward hundred-million- and billion-parameter sequence models rested on a tacit assumption that classical phylogenetic Markov chains were too rigid for structural protein evolution and variant prediction. Our findings show that the bottleneck lay in an impoverished fitness function, not in reversible Markov kinetics. Separating neutral multi-nucleotide DNA mutation *M* (*c, c*′) from an explicit whole-protein log-fitness potential *E*(**s**) lets a 1.37-million-parameter network borrow universal fold packing from frozen `ESM-2`, refine lineage-conserved motifs across homologous trees, and couple contacting residues without surrendering detailed balance. Trained once on mammalian alignments on a single workstation, one reversible codon generator scores arbitrary phylogenies in under a second, evolves folded homologs further into sequence space than divergence-matched protein diffusion, ranks human disease alleles without clinical labels, and matches family-fitted epistatic models across 1.84 million combinatorial mutants.

Climbing the five-level hierarchy one mechanism at a time also explains why neither alignment likelihood nor static co-variation suffices on its own to validate a generative evolutionary model. Sitewise rate scaling (`FEL`) raises tree log-likelihood by more than 1,400 nats on `TPK1` and `FOXP3`, yet its equilibrium draws collapse into 0%-foldable random coils because slowing substitution speeds never specifies which residues stabilize a fold. Single-sequence language-model priors solve globular core packing once corrected for genetic-code multiplicity, yet they miss conserved disordered regulatory regions and deteriorate when five or more positions mutate together. Adding pairwise couplings uncovers a complementary division of labor between phylogenetic histories and structural distillation. Endpoint-conditioned uniformization bridges calibrate continuous-time waiting survival and polymorphic co-substitution, even though static medoid fields already absorb most branch-level likelihood gains, whereas contact distillation recovers invariant core interactions whose on-tree gradient vanishes. Pairing out-of-sample clade and sister-species likelihoods with equilibrium folding audits in `ESMFold` and `OmegaFold` diagnoses each of these blind spots, while clarifying where in-family fine-tuning (`Pinion`) or non-stationary autoregressive decoders (`PEINT`) retain an edge on single-family or multi-billion-year benchmarks.

Keeping neural inference inside *E*(**s**) instead of directly parameterizing transition probabilities makes the framework’s current boundaries transparent and modular to extend. Because *E*(**s**) is stationary across branches, conditioning on narrow, ultra-conserved clades caps equilibrium divergence near the alignment’s evolutionary horizon (~ 28%–29% on mammalian `FOXP3`) and penalizes laboratory-tolerated single mutants more steeply than acute cell-culture assays. Deep sequence design beyond a narrow clade’s horizon therefore benefits from blending alignment updates with broader `UniRef` priors, just as shallow mutational scans benefit from polymorphism-aware shrinkage. At the nucleotide level, evaluating *E*(**s**) solely on translated amino acids over context-free F3 *×* 4 codon frequencies preserves protein foldability while relaxing vertebrate codon-boundary `CpG` suppression (`C3pG1` observed/expected shifting to 0.90–1.16 at equilibrium) and widening synonymous codon-usage divergence 1.9- to 4.8-fold (Supplementary Text S6). Once synonymous moves also pass through *ϕ*(Δ*E*), modular codon-boundary dinucleotide and synonymous fitness potentials stack directly atop frozen Rungs 1–3 without retraining protein weights. More broadly, any bounded-degree potential over protein neighborhoods, including multimer interfaces, three-body catalytic triads, or cooperative domain-folding thresholds [42], preserves exact 61^*L*^ detailed balance and trains under the same bridge estimator.

In practice, a sub-second cached forward pass (0.85 s median) turns any coding alignment of four or more species into a transparent, reference-free 61^*L*^-codon Markov generator. Researchers can decompose every predicted fitness shift or substitution rate into neutral DNA mutation, fold-prior preference, alignment-updated conservation, unary hub attenuation, and six-channel 20 *×* 20 contact chemistry. That same reversible generator supports selection testing, forward simulation, and marginal or joint ancestral sequence reconstruction across arbitrary tree topologies [54, 55]. Grounding phylogenetic likelihoods in compact, amortized biophysical potentials thus provides an interpretable and computationally frugal alternative to black-box scale across evolutionary genomics, human genetics, and protein design.

## Data and code availability

The `HyphAeon-Gen` Python inference package (PolyForm Noncommercial License 1.0.0) is available at https://github.com/spond/hyphaeon-gen, and pretrained Rung 3 and Rung `4 Sparse-J` checkpoint weights (`CC-BY-NC-4.0`) are hosted both in that repository and on Hugging Face (https://huggingface.co/sergeilkp/hyphaeon-gen). A permanent, checksummed replication archive containing the software, browser workbench (https://spond.github.io/hyphaeon-gen/), pretrained weights, benchmark JSON ledgers, provenance scripts, figure generators, and agent prompts is deposited on Zenodo (https://doi.org/10.5281/zenodo.25498335) [56]. The repository and Zenodo archive include the 15,053-gene (5,813-cluster) *<* 30%-identity split manifest paper/data/toga_v4_splits_manifest.json.gz, bundled `TPK1` and `FOXP3` tutorial datasets and `HyPhy 3` regression fixtures, JSON benchmark summaries `(paper/data/)`, Stage-A/B training, teacher-distillation, and benchmark evaluation provenance scripts `(paper/provenance_scripts/)`, longitudinal generative-fidelity and EvoDiff benchmarks `(experiments/generative_fidelity/)`, and paper reproduction scripts `(paper/scripts/)`. Regenerating full corpus-wide alignments, structure predictions, and external comparator tables from raw inputs additionally uses public data releases from `Zoonomia TOGA` [22], `ClinVar` [24], `ProteinGym` [48], `AlphaMissense` [15], `GTDB`, `Pfam`, and published `EvoDiff` [16], `Pinion` [19], `PhyloCodon` [21], `PEINT` [20], and `viral-dasm` [18] archives. **Author contributions:** S.L.K.P. conceived the study, formulated the reversible evolutionary hierarchy and path-integral framework, reviewed mathematical derivations, directed empirical evaluations, and led manuscript revision. S.W. led adversarial mathematical, statistical, and reproducibility auditing, benchmark verification, and manuscript revision. S.D.W.F. contributed to software architecture, generative-fidelity and `EvoDiff` benchmarking, numerical and statistical stress testing, inference optimization, and manuscript revision. **Competing interests:** Source code and pretrained weights are released under non-commercial research licenses with commercial licensing available upon request; the authors declare no other competing interests.

## AI disclosure

Agentic coding and language-model tools wrote the software, analysis pipelines, and figure scripts, ran adversarial audits, and drafted the manuscript text under author direction. Generated code was not verified line by line by hand; instead, implementations were validated through automated unit and numerical-invariant tests, null and forward simulations, and independent stress-test experiments. S.L.K.P. reviewed the mathematical derivations, and the authors checked empirical results and citations, refined the drafted text, and take full responsibility for the work.

