## Supplementary Information for "Reviving Phylogenetic Likelihoods to Beat Large Brute-Force Protein Models"

### Supplementary Materials for Reviving Phylogenetic Likelihoods to Beat Large Brute-Force Protein Models

[1]Institute for Genomics and Evolutionary Medicine, Temple University, Philadelphia, PA, USA.
[2]Department of Biology, Temple University, Philadelphia, PA, USA.
[3]Department of Infectious Disease Epidemiology and Dynamics, London School of Hygiene & Tropical Medicine, London, UK.
[4]Microsoft Discovery and Quantum, Redmond, WA, USA.
[5]National Institute of Statistical Sciences, Washington, DC, USA.
[*]Correspondence: spond@temple.edu


#### Supplementary Text S1: Multi-Nucleotide DNA Baseline and Rate-Only Baselines

Table S1 consolidates mathematical notation, physical units, and parameter provenance across all six models. Inputs are an aligned coding matrix $\mathbf{Y} \in \{1, \ldots, 61, \text{gap}\}^{N \times L}$ across $N$ species and $L$ sense-codon columns, paired with an unrooted phylogenetic tree $\mathcal{T}$ whose branch lengths measure expected nucleotide substitutions. Mathematical expressions index the 61 sense codons as $1, \ldots, 61$, whereas tensor implementations use 0-based indices $0, \ldots, 60$ and mask missing or gap tokens at index $\geq 61$ (64 in the Python package). From $(\mathbf{Y}, \mathcal{T})$, we construct a reversible $61 \times 61$ neutral codon generator $M(c, c')$ normalized to three expected codon jumps per codon per unit branch length (1 per nucleotide site under single-base moves).

For each codon position $k \in \{1, 2, 3\}$ and nucleotide $n \in \{\text{A}, \text{C}, \text{G}, \text{T}\}$, $p_k(n)$ denotes the empirical alignment base frequency across all non-gapped sense codons, stabilized by a $10^{-3}$ per-base pseudocount prior to normalization. Multiplying the three position frequencies across the 61 non-stop sense codons $\mathcal{C}$ and dividing by $C_0 = \sum_{c' \in \mathcal{C}} p_1(c'_1) p_2(c'_2) p_3(c'_3)$ defines the stop-renormalized $\texttt{F3}{\times}\texttt{4}$ neutral codon equilibrium $\pi_0(c)$ and neutral amino-acid multiplicity $\pi_0(a)$. For distinct sense codons $c \neq c'$ differing at $d = |\{k \in \{1, 2, 3\} : c_k \neq c'_k\}|$ positions, let $\tau(n, n') = \kappa$ for transitions ($\text{A} \leftrightarrow \text{G}$, $\text{C} \leftrightarrow \text{T}$) and $\tau(n, n') = 1$ for transversions. Multi-nucleotide proposal multipliers $\delta_1 = 1$, $\delta_2 \geq 0$, and $\delta_3 \geq 0$ weight single-, double-, and triple-base codon jumps [4]. With unnormalized flux $\tilde{M}(c, c') = \delta_d \prod_{k:\, c_k \neq c'_k} \tau(c_k, c'_k) p_k(c'_k)$, dividing by $Z$ fixes the stationary neutral flux to 3 expected codon substitutions per codon per unit time, as stated in Eqs. (S1)–(S2).

$$\pi_0(c) = \frac{p_1(c_1)\,p_2(c_2)\,p_3(c_3)}{C_0}, \qquad \pi_0(a) = \sum_{c\in\mathcal{C}:\,a(c)=a} \pi_0(c), \tag{S1}$$

$$Z = \frac{1}{3}\sum_{c\in\mathcal{C}} \pi_0(c) \sum_{c'\neq c} \tilde{M}(c,c'), \qquad M(c,c') = \frac{\tilde{M}(c,c')}{Z}, \qquad \pi_0(c)\,M(c,c') = \pi_0(c')\,M(c',c). \tag{S2}$$

Detailed balance in Eq. (S2) holds identically for all $d \in \{1,2,3\}$ because $\tau(c_k, c'_k) = \tau(c'_k, c_k)$ is symmetric and unchanged codon positions share the same factor $p_k(c_k)$ on both sides (maximum float64 asymmetry $< 1.4 \times 10^{-17}$; `paper/data/supplementary_provenance_audit.json`). By construction, $M(c,c')$ contains zero amino-acid exchangeability parameters.

In the phylogenetic benchmarks of main-text Tables 2–3, Rung 0 (`MG94+MultiHit`) fits five global scalars $(\kappa, \delta_2, \delta_3, \omega, \lambda)$ per gene by maximum likelihood via Felsenstein's pruning algorithm [5, 6], yielding $-14{,}559.2$ nats on `TPK1` (`paper/data/tpk1/tpk1_v4_rungs0_2.json`). By contrast, the fast command-line package defaults freeze $(\kappa_0, \delta_2, \delta_3)$ to the corpus constants of Table S2, fitting two scalars $(\omega, \lambda)$ at Rung 0 ($-14{,}577.0$ nats on `TPK1`) and three scalars $(\beta_0, \omega_0, \lambda)$ at Rung 2a, whereas Rungs 3–4 always use those frozen DNA constants with one fitted $\lambda$ per gene. Archived pre-v4 prototypes in `paper/data/foldability_benchmark.json` and `paper/data/prime_biophysics_ablation.json` used an earlier single-hit DNA normalization ($-14{,}485.4$ nats on `TPK1`). At Rung 1 (`MG94+MultiHit+FEL`), neutral DNA parameters are frozen from Rung 0 while $2L$ sitewise rates $(\alpha_i, \beta_i)$ are estimated by maximum likelihood ($2L+5$ total parameters in main-text Tables 2–3; $2L+1$ inheriting Rung 0's fitted $\hat{\lambda}$ and frozen corpus DNA constants in fast command-line mode) alongside a likelihood-ratio test of $H_0 : \alpha_i = \beta_i$ at each site [7]. Because $\alpha_i$ and $\beta_i$ scale symmetric factors uniformly across all amino-acid pairs at site $i$, $\pi_0(c)Q_i(c,c') = \pi_0(c')Q_i(c',c)$ still holds with neutral codon probabilities $\pi_0(c)$ (flat in protein fitness $E(\mathbf{s}) \equiv 0$, though unequal across codons according to nucleotide composition). Even when `FEL` assigns $\beta_i \ll \alpha_i$ at conserved core positions, its stationary distribution $\pi(\mathbf{s}) = \prod_{i=1}^{L} \pi_0(c_i)$ assigns zero preference to hydrophobic core packing over random sense codons.

#### Supplementary Text S2: Dispersed Priors and Bounded Fixation

To construct a reference-free $K = 4$ language-model prior $w_{0,i}(a)$ from pairwise evolutionary distances $D_{ab}$ across $N$ aligned taxa, we filter candidates to sequences covering at least 85% of columns (falling back to all eligible taxa if fewer than $K$ meet coverage). The command-line extractor supports programmatic taxon exclusion (`-exclude-taxon`, e.g. `hg38`) prior to dispersion so priors derive strictly from non-focal orthologs; on both bundled human-anchored benchmarks (`TPK1` and `FOXP3`), greedy dispersion over non-gapped mammals already selects four non-human medoids (`includes_hg38 = false`; `paper/data/supplementary_provenance_audit.json`). Deterministic dispersion initializes $t_1 = \arg\min_a \frac{1}{N}\sum_b D_{ab}$ as the most central candidate, breaking ties by sequence hash instead of row order, and iteratively selects $t_k = \arg\max_a \min_{j<k} D_{a,t_j}$ for $k = 2, \ldots, K$ ($K = 4$). Each chosen codon sequence is translated, stripped of alignment gaps so `ESM-2 (650M)` [8] receives a contiguous protein string, scored by masked marginal forward passes (6-pass strided masking), and mapped back onto the $L$ alignment columns as normalized log-probabilities $\ell_{i,k}(a)$ ($\sum_{a=1}^{20} e^{\ell_{i,k}(a)} = 1$).

Because biological trees cluster species unequally, uniform $1/K$ averaging over-weights densely sampled clades. Let $\Sigma \in \mathbb{R}^{K \times K}$ denote the leaf-referenced shared-path matrix among the $K$ representatives anchored at the central representative $r^*$ within the $K$-taxon submatrix ($\Sigma_{km} = \frac{1}{2}\max(0, D_{r^*,t_k} + D_{r^*,t_m} - D_{t_k,t_m})$, stabilized with 2% mean-diagonal ridge regularization). Solving $\Sigma_{\mathcal{V}_i} v_i = \mathbf{1}$ over the subset $\mathcal{V}_i \subseteq \{1, \ldots, K\}$ of representatives non-gapped at site $i$ (clamping negative entries to zero and renormalizing; pairwise contact maps divide weighted contact sums by valid pair weights) defines sitewise weights $v_{i,k}$ [9]. Because $\Sigma$ is referenced to central leaf $r^*$ with a 2% diagonal ridge, $r^*$ carries $\sim 96.9\%$ of global weight across the 100-gene test panel (global $N_{\text{eff}} = 1/\sum_{k=1}^{4} v_k^2$ mean 1.057, IQR $[1.052, 1.062]$; per-gene mean sitewise gap-adjusted $N_{\text{eff}} = 1.063$, with 1.065 on `TPK1` and 1.064 sitewise [1.063 global] on `FOXP3`; `paper/data/eval_review_round1_controls.json`). Meanwhile, the three dispersed representatives anchor across-clade spread $\sigma_i(a)$, redistribute weight at gapped medoid columns (5.6% of sites), and supply equal-weighted $1/K$ backgrounds in Rung 4's static medoid projection. Across the 100-gene test panel on Apple M3 Max MPS (`paper/data/eval_bars_v3_controls.json`), $K = 4$ `ESM-2 (650M)` masked-marginal extraction takes 1.83 s median (2.03 s mean, IQR $[0.99, 2.54]$ s; 0.94 s on `TPK1` and 1.82 s on `FOXP3`). Replacing leaf-referenced $K = 4$ pooling ($N_{\text{eff}} = 1.057$) with midpoint-rooted Neighbor-Joining `ACL` pooling ($N_{\text{eff}} = 3.184$, IQR $[2.615, 3.740]$; 3.125 sitewise) nudges 1-scalar Rung 2a on `Test-100` from $-0.7531$ to $-0.7516$ nats/codon ($-4.313 \to -4.301$ Var-AA; $-0.7224 \to -0.7212$ `LCO_strict`; $0.908 \to 0.910$ `ClinVar` AUROC across 467 alleles; $-13{,}470.1 \to -13{,}403.1$ nats on 3-scalar `TPK1` and $-20{,}791.4 \to -20{,}869.8$ on `FOXP3`), whereas feeding uncalibrated midpoint-NJ priors into Rung 3 trained on leaf-referenced priors lowers `Test-100` tree fit ($-0.6913 \to -0.7035$ nats/codon, $-3.504 \to -3.555$ Var-AA, $-0.6854 \to -0.6872$ `LCO_strict` with 26/100 wins; $0.931 \to 0.933$ `ClinVar` AUROC). Equation (S3) defines the log-softmax-normalized pooled profile $\ell_i^{\text{pool}}(a)$, across-clade spread $\sigma_i(a)$, and codon-degeneracy-corrected prior log-fitness $w_{0,i}(a)$.

$$
\begin{aligned}
\bar{\ell}_i(a) &= \sum_{k=1}^{K} v_{i,k}\, \ell_{i,k}(a), \qquad \ell_i^{\text{pool}}(a) = \bar{\ell}_i(a) - \log \sum_{b=1}^{20} e^{\bar{\ell}_i(b)}, \\
\sigma_i(a) &= \sqrt{\sum_{k=1}^{K} v_{i,k} \big(\ell_{i,k}(a) - \bar{\ell}_i(a)\big)^2}, \qquad \tilde{w}_{0,i}(a) = \ell_i^{\text{pool}}(a) - \log \pi_0(a).
\end{aligned}
\tag{S3}
$$

Centering $\tilde{w}_{0,i}(a)$ across the twenty amino acids ($w_{0,i}(a) = \tilde{w}_{0,i}(a) - \frac{1}{20}\sum_{b=1}^{20} \tilde{w}_{0,i}(b)$) fixes the additive gauge at each site (note $\ell_i^{\text{pool}}(a)$ and $\bar{\ell}_i(a)$ differ only by a site constant that cancels upon centering). Subtracting $\log \pi_0(a)$ in Eq. (S3) aligns codon and amino-acid equilibria: under $\pi_i(c) \propto \pi_0(c) e^{w_i(a(c))}$, summing over synonymous codons yields $\pi_i(a) \propto \pi_0(a) e^{w_i(a)}$. Matching $\pi_i(a)$ to the pooled language-model distribution $e^{\ell_i^{\text{pool}}(a)}$ at unit temperature ($\beta_0 = 1$) therefore requires $w_{0,i}(a) = \ell_i^{\text{pool}}(a) - \log \pi_0(a)$ up to an additive constant. Without that subtraction, an unselected site where $e^{\ell_i^{\text{pool}}(a)} \approx \pi_0(a)$ would square codon multiplicity ($\pi_i(a) \propto \pi_0(a)^2$, giving a six-codon versus one-codon amino acid a 36-fold instead of 6-fold neutral ratio under equal codon frequencies).

To map fitness shifts $\Delta = E(\mathbf{s}') - E(\mathbf{s})$ into transition rates without unbounded acceleration, we wrap Kimura's weak-mutation fixation ratio $\phi_0(\Delta) = \Delta/(1 - e^{-\Delta})$ [10, 11] inside the smoothly

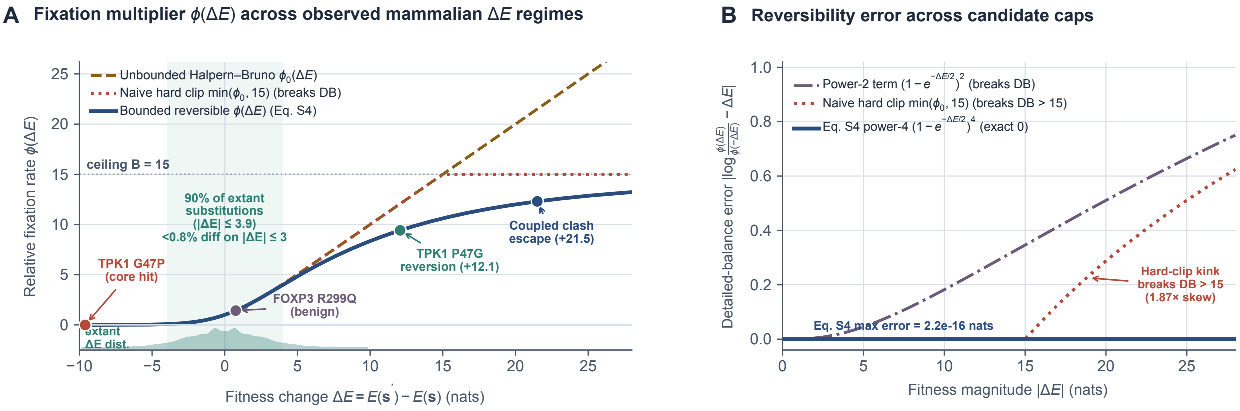


Figure S1: **Bounded fixation wrappers and detailed-balance preservation across $\Delta E$ regimes.** (**A**) Bounded cubic-tangent fixation $\phi(\Delta E)$ ($B = 15$; Eq. (S4)) compared against unbounded Halpern–Bruno $\phi_0(\Delta E)$ and hard clipping $\min(\phi_0, 15)$, overlaid on the extant Rung 2a $\Delta E$ contrast histogram and 90% band from `TPK1` plus annotated `FOXP3 R299Q` and a $+21.5$ illustrative extreme reversion. (**B**) Floating-point detailed-balance error $|\log[\phi(\Delta E)/\phi(-\Delta E)] - \Delta E|$ across $|\Delta E|$; hard clipping and second-order denominators break time-reversibility, whereas Eq. (S4) preserves analytic reversibility ($< 2 \times 10^{-15}$ nats dense float64 residual on $|\Delta E| \leq 15$).

bounded function $\phi(\Delta)$ in Eq. (S4) with cap $B = 15$.

$$\phi(\Delta) = \frac{1}{\sqrt{\phi_0(\Delta)^{-2} + B^{-2}\left(1 - e^{-\Delta/2}\right)^4}} = \frac{\exp\left(\min(\Delta, 0)\right)}{\sqrt{\left(\dfrac{1 - e^{-|\Delta|}}{|\Delta|}\right)^2 + B^{-2}\left(1 - e^{-|\Delta|/2}\right)^4}}. \tag{S4}$$

Both expressions in Eq. (S4) are algebraically identical across $\mathbb{R}$. For $\Delta = -2u < 0$ ($u = \frac{1}{2}|\Delta| > 0$), pulling $e^{-2u} = \exp(\min(\Delta, 0))$ into the numerator eliminates floating-point overflow even for $|\Delta| > 500$, while small-$|\Delta|$ evaluation uses $(1 - e^{-|\Delta|})/|\Delta| = e^{-u}\sinh(u)/u \approx e^{-u}(1 + u^2/6 + u^4/120)$ below $|\Delta| < 10^{-4}$ ($10^{-3}$ in float32 PyTorch). Near neutrality ($\Delta \to 0$), $(1 - e^{-\Delta/2})^4 = \Delta^4/16 + O(\Delta^5)$, so $\phi(\Delta) = \phi_0(\Delta)\left[1 - \frac{\Delta^4}{32B^2} + O(\Delta^5)\right]$ exhibits cubic-order Kimura tangency ($O(\Delta^4)$ departure; $\phi(0) = 1$, $\phi'(0) = 1/2$, 0.80% departure at $|\Delta| = 3.0$ and 1.85% at $|\Delta| = 3.9$, the 90th percentile of distinct extant `TPK1` contrasts) while saturating smoothly at $B$ as $\Delta \to +\infty$. Substituting $-\Delta$ for $\Delta$ multiplies both terms inside the radical by $e^{2\Delta}$, proving exact analytic reversibility $\phi(-\Delta) = e^{-\Delta}\phi(\Delta)$ across $\mathbb{R}$ (dense float64 grid residuals $< 2 \times 10^{-15}$ nats on $[-15, 15]$ $[1.78 \times 10^{-15}]$ and $\leq 1.43 \times 10^{-14}$ across $[-80, 80]$ $[1.421 \times 10^{-14}]$; Supplementary Fig. S1B). At Rung 2a, fitting $(\beta_0, \omega_0, \lambda)$ adds one net parameter over Rung 0 ($\omega_0$ replaces $\omega$), while Rung 2b freezes $\beta_0 w_{0,i}(a)$ and fits sitewise $(\alpha_i, \omega_i)$ to test $H_0 : \omega_i = 1$ for residual constraint missed by `ESM-2`.

#### Supplementary Text S3: Leave-Clade-Out Transformer and Differentiable Pruning

Given a context alignment of $N_{\text{in}}$ species and $L$ codons (0-based sense codons $0, \ldots, 60$; missing or gap tokens $\geq 61$ masked) alongside pairwise distances $D^{\text{in}}$ among the $N_{\text{in}}$ context taxa, the single-column

Rung 3 encoder initialized from `HyphAeon` [12] embeds each sense codon into $D = 384$ dimensions and maps missing tokens to zero vectors. Six cross-species `PhyloRowAttention` blocks (12 heads; bottom 3 blocks frozen, top 3 blocks and layer norms fine-tuned) attend across all $N_{\text{in}}$ taxa independently at each codon column, masking gaps so deletions contribute zero key or value states and adding a learned distance-dependent attention bias without row-order indices. Across-position and 3D structural context enter through the $K = 4$ `ESM-2 (650M)` prior profiles and Rung 4's contact graph $\mathcal{E}$.

To pool the post-attention taxon embeddings $h_{n,i} \in \mathbb{R}^D$ ($n = 1, \ldots, N_{\text{in}}$) at column $i$ into a taxon-order-invariant site vector, let $\mathcal{V}_i = \{n : Y_{n,i} \neq \text{gap}\}$ denote the non-gapped context species at site $i$. Following Text S2, `compute_site_acl_tree_weights` forms the leaf-referenced shared-path matrix $V_{nm} = \frac{1}{2} \max(0, D^{\text{in}}_{r^*,n} + D^{\text{in}}_{r^*,m} - D^{\text{in}}_{nm})$ anchored at minimum-distance context leaf $r^*$ plus a 2% mean-diagonal ridge, and solves $V_{\mathcal{V}_i} v_i = \mathbf{1}$ (clamped non-negative and normalized). Because row and column $r^*$ vanish prior to the 2% ridge, $v_{i,n}$ concentrates $\sim 92$–$93\%$ of post-attention readout weight onto central leaf $r^*$ ($N_{\text{eff}} \approx 1.15$–$1.19$ at $N = 64$; `TPK1` 1.152, `FOXP3` 1.189), reading out an embedding $h_{r^*,i}$ that has already integrated all $N_{\text{in}}$ taxa through six row-attention layers. By contrast, non-neural `EB-Dirichlet` lacks upstream attention mixing and is benchmarked in Text S6 across midpoint-rooted Neighbor-Joining `ACL`, Henikoff [13], and uniform weights. Concatenating $[\mu_i, \sigma_i^{\text{emb}}, w_{0,i}, \sigma_i, H_i, \log(1 + T_i)] \in \mathbb{R}^{2D+42}$ forms an 810-feature vector combining post-attention moments with prior entropy $H_i = -\sum_{a=1}^{20} e^{\ell_i^{\text{pool}}(a)} \ell_i^{\text{pool}}(a)$ and non-gap branch depth $T_i$. A two-layer LayerNorm–GELU network (263,213 parameters) maps those 810 features to $(\tilde{\gamma}_i, \tilde{\tau}_i, \Delta\tilde{h}_i(a), \tilde{\alpha}_i, \tilde{o}_i)$ in Eqs. (S5)–(S6).

$$\mu_i = \sum_{n \in \mathcal{V}_i} v_{i,n} \, h_{n,i}, \qquad \sigma_i^{\text{emb}} = \sqrt{\max\left(\sum_{n \in \mathcal{V}_i} v_{i,n} \big(h_{n,i} - \mu_i\big)^2, \, 0\right) + \varepsilon} - \sqrt{\varepsilon}, \qquad (\varepsilon = 10^{-8}), \tag{S5}$$

$$\begin{aligned}
\gamma_i &= \beta_0 \exp\big(1.5 \tanh(\tilde{\gamma}_i)\big), \qquad \eta_i(T_i) = \frac{T_i}{T_i + \tau_0 \exp\big(1.5 \tanh(\tilde{\tau}_i)\big)}, \\
\alpha_i &= \frac{L \, \exp\big(2.5 \tanh(\tilde{\alpha}_i)\big)}{\sum_{j=1}^{L} \exp\big(2.5 \tanh(\tilde{\alpha}_j)\big)}, \qquad \omega_i = 1 + \text{relu}\big(4 \tanh(\tilde{o}_i/4)\big).
\end{aligned} \tag{S6}$$

Centering $\Delta h_i(a) = \Delta\tilde{h}_i(a) - \frac{1}{20} \sum_b \Delta\tilde{h}_i(b)$ gives $w_i(a) = \gamma_i w_{0,i}(a) + \eta_i(T_i) \Delta h_i(a)$. Conditioning on $w_{0,i}$ prevents $\Delta h_i$ from duplicating globular fold conservation, while $\eta_i(0) = 0$ shrinks zero-depth columns back to the prior. Enforcing $\frac{1}{L} \sum_i \alpha_i = 1$ removes scaling degeneracy with $\lambda$, and $\omega_i \geq 1$ avoids identifiability overlap with purifying profiles $w_i(a)$ [14].

During Stage-A training ($N = 64$ mammals per gene; arbitrary $N \geq 4$ at inference), branch lengths use the corpus multiplier $c_{\text{tree},0} = 1.0026$ (Table S2), replaced at test time by 1D maximum likelihood of $\lambda$. Each training tree is cut across an internal branch into a target clade ($12 \leq |\mathcal{T}_{\text{out}}| \leq 16$) and a subsampled input context clade ($16 \leq |\mathcal{T}_{\text{in}}| \leq 48$; $|\mathcal{T}_{\text{in}}| = 36$ on deterministic validation/test splits) so the encoder never sees target leaves. To differentiate exact conditional Felsenstein log-likelihood $\log P(\mathbf{Y}_{\text{out}} \mid \mathbf{Y}_{\text{in}}, \mathcal{T})$ across all $L$ sites and $2N - 3$ branches, we exploit reversible similarity symmetrization. Because every Rung 3 site generator $Q_i$ satisfies $\pi_i(c) Q_i(c, c') = \pi_i(c') Q_i(c', c)$ with $\pi_i(c) \propto \pi_0(c) e^{w_i(a(c))}$, setting $\Pi_i = \text{diag}(\pi_i)$ makes $S_i = \Pi_i^{1/2} Q_i \Pi_i^{-1/2}$ real and symmetric. Orthogonal eigendecomposition $S_i = V_i \text{diag}(\xi_i) V_i^\top$ with real eigenvalues $\xi_i \in \mathbb{R}^{61}$ yields $P_i(t) = \Pi_i^{-1/2} V_i \text{diag}(e^{t\xi_i}) V_i^\top \Pi_i^{1/2}$ across all branches simultaneously, with exact Loewner–Fréchet matrix-exponential backward gradients.

### Supplementary Text S4: Sparse Contact Couplings, Site Attenuation, and $61^L$ Reversibility

Freezing the Stage-A site encoder and site parameters $(w_i, \alpha_i, \omega_i)$, Rung 4 constructs an undirected candidate graph $\mathcal{E}$ (8.57 undirected candidate pairs, or $\sim 17.1$ candidate partners, per site on `Test-100`) by merging three edge sources. Local backbone neighbors ($1 \le |i-j| \le 2$) capture immediate secondary-structure propensities, while the top 6 long-range partners ($|i-j| \ge 5$) per site ranked by pooled `ESM-2` attention contact probability $\bar{C}_{ij}^{\mathrm{ESM}}$ capture physical core packing. Up to 4 additional long-range partners ($|i-j| \ge 5$) per site with $\max(z_{\mathrm{aeon},ij}, z_{\mathrm{phylo},ij}) \ge 2.0$ capture alignment co-variation missed by single-sequence attention. Here $z_{\mathrm{phylo},ij}$ centers valid one-hot amino-acid indicators $X \in \mathbb{R}^{N_{\mathrm{in}} \times 20L}$ by their unweighted column means across non-gapped context taxa, whitens rows on the left by $V_{\mathrm{cov}}^{-1/2}$ using the double-centered Gower matrix $V_{\mathrm{cov}} = -\frac{1}{2} H D^{\mathrm{in}} H$ (5% mean-diagonal ridge), and applies Average Product Correction (APC) [15] plus long-range ($|i-j| \ge 5$) $z$-standardization. In parallel, $z_{\mathrm{aeon},ij}$ applies the same 5%-ridge whitening, APC, and long-range standardization to cosine similarities of column-centered last-layer `HyphAeon` embeddings.

Sensitivity diagnostics archived on the co-evolution-only Rank-4 prototype checkpoint (`hyphaeon_gen_v4_rung4_sparsej_best.pt`; `paper/data/sparsej_graph_coverage_audit.json`) across all $(L-4)(L-5)/2$ long-range pairs ($|i-j| \ge 5$; 2,887,023 pairs across 30 unseen test proteins) quantify candidate graph recall before contact distillation. Across all 30 unseen proteins, default $\mathcal{E}$ (2.72% of long-range pairs) recalls 65.2% of $< 6$ Å and 57.3% of $< 8$ Å long-range C$\alpha$ contacts (64.7% and 56.6% across the 17 folded proteins with WT pLDDT $\ge 75$; 84.7% on `FOXP3` Forkhead and 54.7% on `TPK1`). Expanding to a $2.2\times$ wider budget (16 `ESM-2` plus 8 whitened pairs at $z \ge 1.5$, 19.0 undirected candidates/site) lifts folded-set recall to 81.3% and 74.8%. Across 579 disjoint sister cherries (522,957 simultaneous long-range co-substitutions), Rasch branch-length-conditioned co-substitution enrichment is $1.66\times$ inside default $\mathcal{E}$ ($1.92\times$ unadjusted; 68.5% of excess events, with $19{,}375/19{,}512 = 99.3\%$ of in-graph events [3.70% of all 522,957] on active Rank-4 pairs). Enrichment drops to $1.18\times$ ($1.34\times$ unadjusted; 31.5% of excess events) in the wide-only tail (3.61% of long-range pairs) and $0.97\times$ across the 93.7% of pairs outside the wide pool. Under that co-evolution-only Rank-4 checkpoint, injecting all remaining wild-type $< 8$ Å C$\alpha$ contacts at test time without retraining shifted 64-bridge sister-cherry gain across the 17 folded proteins by only $+0.87\%$ ($+1{,}830.7 \to +1{,}846.6$ nats). That insensitivity occurred because the undiluted Rank-4 gate pruned 84.6% of non-coevolving contacts to zero, motivating conserved-contact distillation in promoted Rank-6.

At each site $i$, let $\pi_i(a) = \sum_{c:\,a(c)=a} \pi_i(c)$ denote site $i$'s Rung 3 marginal amino-acid equilibrium, $\bar{p}_i = \sum_{a=1}^{20} \pi_i(a)^2 \in [0.05, 1]$ its Simpson concentration (homozygosity), and $\tilde{H}_i = -\sum_{a=1}^{20} \pi_i(a) \log \pi_i(a) / \log 20$ its normalized equilibrium entropy. Appending $[\pi_i, \tanh(0.25\, w_i), \bar{p}_i, \tilde{H}_i] \in \mathbb{R}^{42}$ to the LayerNorm-stabilized 810-D site vector forms an 852-D node input $x_i$, which projects to $z_i = \mathrm{GELU}(W_z x_i + b_z) \in \mathbb{R}^{64}$ and six learned profiles $W_u x_i + b_u \in \mathbb{R}^{6 \times 20}$. We pair those learned profiles with a six-channel equilibrium-referenced physical skip basis $\Phi_i^{\mathrm{phys}}(\pi_i) \in \mathbb{R}^{6 \times 20}$ built from standardized amino-acid scales ($z_{\mathrm{chg}}$, $z_{\mathrm{hyd}}$, $z_{\mathrm{arom}}$, $z_{\mathrm{vol}}$) (mean 0, unit variance across the 20 amino acids, using Kyte–Doolittle hydropathy [16]). With $\pi_i$-expected pocket moments $\bar{q}_i = \sum_a \pi_i(a) z_{\mathrm{chg}}(a)$, $\bar{h}_i = \sum_a \pi_i(a) z_{\mathrm{hyd}}(a)$, $\bar{r}_i = \sum_a \pi_i(a) z_{\mathrm{arom}}(a)$, and $\bar{v}_i = \sum_a \pi_i(a) z_{\mathrm{vol}}(a)$, excess volume $v_i^+(a) = \mathrm{relu}(z_{\mathrm{vol}}(a) - \bar{v}_i)$ and cavity deficit $v_i^-(a) = \mathrm{relu}(\bar{v}_i - z_{\mathrm{vol}}(a))$ define $\Phi_i^{\mathrm{phys}}(\pi_i) = [z_{\mathrm{chg}}, z_{\mathrm{hyd}}, z_{\mathrm{arom}}, v_i^+, \frac{1}{\sqrt{2}}(v_i^+ + v_i^-), \frac{1}{\sqrt{2}}(v_i^+ - v_i^-)]$. Channel 4 forms $v_i^+(a) v_j^+(b)$ (penalizing bulky–bulky clashes), while channels 5 minus 6 yield $v_i^+(a)v_j^-(b) + v_i^-(a)v_j^+(b)$ (rewarding bulky–small packing with zero small–small term); six singular modes capture $> 99.98\%$ of zero-sum $20\times20$ steric packing variance (99.9999% at rank 6; `paper/data/supplementary_provenance_audit.json`). Mixing $\Phi_i^{\text{phys}}(\pi_i)$ through a learnable $6\times6$ skip matrix $A_{\text{phys}}$ initialized to $I_6$ gives $\tilde{u}_{i,r}(a) = (W_u x_i + b_u)_{r,a} + \sum_{c=1}^{6}(A_{\text{phys}})_{r,c}\Phi_{i,c}^{\text{phys}}(a)$, centered strictly under $\pi_i$ via $u_{i,r}(a) = \tilde{u}_{i,r}(a) - \sum_{b=1}^{20}\pi_i(b)\tilde{u}_{i,r}(b)$.

For each undirected edge $(i,j) \in \mathcal{E}$, a symmetric edge MLP ($160 \to 96 \to 64$; 180,727 parameters across the coupling head) combines $\frac{1}{2}(z_i + z_j)$, $|z_i - z_j|$, $\pi_i \odot \pi_j \in \mathbb{R}^{20}$, and six pocket-moment summaries ($\bar{q}_i\bar{q}_j$, $\bar{h}_i\bar{h}_j$, $\bar{r}_i\bar{r}_j$, $\frac{1}{2}(\bar{v}_i + \bar{v}_j)$, $|\bar{v}_i - \bar{v}_j|$, $\bar{p}_i\bar{p}_j$). Six scalar pair features complete the 160-D input: $\bar{C}_{ij}^{\text{ESM}}$, $\mathbf{1}[|i-j| \leq 4]$, unscaled $\log(1 + |i-j|)$, $\text{clip}(z_{\text{aeon},ij}, -5, 10)/5$, $\text{clip}(z_{\text{phylo},ij}, -5, 10)/5$, and $\frac{1}{2}(\bar{\sigma}_i + \bar{\sigma}_j)$ ($\bar{\sigma}_i = \frac{1}{20}\sum_a \sigma_i(a)$). The edge head emits zero-initialized symmetric mode weights $m_{ij,r} = m_{ji,r}$ and rectified gate $g_{ij} = \text{relu}(\tilde{g}_{ij}) \geq 0$, forming $J_{ij}(a,b) = g_{ij}\sum_{r=1}^{6} m_{ij,r}u_{i,r}(a)u_{j,r}(b)$ with $\sum_b \pi_j(b)J_{ij}(a,b) = 0$. Across all 100 unseen mammalian test proteins (78 clusters; `paper/data/rung4_learned_chemistry.json`), promoted Unified Rank-6 prunes 66.1% of pooled candidate edges (240,036/363,002; 64.6% per-gene macro mean, retaining 3.06 active undirected edges/site and 18,784 active 3D contacts with $C_{\text{ESM}} \geq 0.30$). Reflecting both $\Phi_i^{\text{phys}}$ and Stage-B optimization, Mode 4 carries 90.5% of 3D contact Frobenius energy ($\sum_r \|J^{(r)}\|_F^2$, 99.9% $m_{ij,4} > 0$, homotypic core affinity with Kyte–Doolittle tilt $r = -0.031$), whereas Mode 6 drives 83.6% of signed sister-cherry work $W_{\text{cherry}}$ across 62,990 double-variable events ($r = -0.65$ with hydropathy). Mode 1 (5.8% of contact energy, 98.9% $m_{ij,1} < 0$) tracks residue volume ($r = -0.53$), Mode 5 (1.8% of contact energy, 97.3% $m_{ij,5} < 0$) tracks formal charge $q \in \{-1, 0, +1\}^{20}$ at pH 7 ($r = -0.845$), and Modes 2–3 modulate local secondary-structure and aromatic pairing. Evaluated on the summed matrix $J_{ij}$ across all 18,784 active 3D contacts, opposite-charge salt bridges outscore like-charge clashes on 95.1% ($q^\top J_{ij} q < 0$ on 95.2%) and bulky–small pairs outscore bulky–bulky clashes on 76.4%. Hydrophobic-pair minus buried-charge contrast is positive on 32.4% (mean $-0.0038$) because unary profiles $w_i(a)$ already penalize buried charges at first order. Conserved 3D contact retention (conditional on candidate graph membership) rises from 0.23% in co-evolution-only Rank-4 to 74.0% across the 100 test proteins (5,582 conserved-contact candidates across 89 genes; 73.7% across all 1,129 `TOGA` validation alignments and 85.1% versus 2.0% across all 66 `ProteinGym` targets).

Because single-sequence `ESM-2` marginals $w_{0,i}(a)$ already absorb mean-field contact stabilization at polymorphic hubs, adding $J_{ij}$ without unary tempering double-counts local contacts, whereas attenuating invariant sites weakens purifying constraint. With full-alphabet Frobenius norm $\|J_{ij}\|_F$ and equilibrium coupling norm $\|J_{ij}\|_{\pi_i \otimes \pi_j} = \left(\sum_{a,b}\pi_i(a)\pi_j(b)J_{ij}(a,b)^2\right)^{1/2}$, our site attenuation head (26,081 parameters) concatenates the LayerNorm-stabilized 810-D site vector with three scaled coupling-load features: $\frac{1}{8}\sum_{j \in \mathcal{N}(i)} \|J_{ij}\|_{\pi_i \otimes \pi_j}/(\|J_{ij}\|_{\pi_i \otimes \pi_j} + 0.05)$, $\frac{1}{2}\sum_{j \in \mathcal{N}(i)} \|J_{ij}\|_{\pi_i \otimes \pi_j}$, and $\frac{1}{4}\sum_{j \in \mathcal{N}(i)} \|J_{ij}\|_F$. It predicts $\Delta\rho_i \in [-0.45, +0.05]$ and sets $\rho_i = 1 + \tanh\left(1.5\sum_{j \in \mathcal{N}(i)} \|J_{ij}\|_{\pi_i \otimes \pi_j}\right)\Delta\rho_i \in [0.55, 1.05]$. At uncoupled sites ($\mathcal{N}(i) = \varnothing$) and in the point-mass invariant limit ($\pi_i(a_i^*) \to 1 \implies \|J_{ij}\|_{\pi_i \otimes \pi_j} \to 0$), $\rho_i \to 1$ analytically; on finite-field observed invariant columns across `Test-100`, $\bar{\rho}_{\text{inv}} = 0.995$, decreasing smoothly with active degree to 0.888 at $\deg \geq 8$ hubs. Equations (S7)–(S8) define the coupled potential

$E(\mathbf{s})$ over $\mathbf{s} = (c_1, \ldots, c_L)$ and verify exact $61^L$ detailed balance under $\pi(\mathbf{s}) = Z_E^{-1}\big[\prod_{j=1}^{L} \pi_0(c_j)\big]e^{E(\mathbf{s})}$.

$$E(\mathbf{s}) = \sum_{i=1}^{L} \rho_i\, w_i(a_i) + \sum_{(i,j)\in\mathcal{E},\, i<j} J_{ij}(a_i, a_j), \tag{S7}$$

$$\frac{\pi(\mathbf{s})\, Q(\mathbf{s} \xrightarrow{i:\, c\to c'} \mathbf{s}')}{\pi(\mathbf{s}')\, Q(\mathbf{s}' \xrightarrow{i:\, c'\to c} \mathbf{s})} = \frac{\pi_0(c)\, M(c, c')}{\pi_0(c')\, M(c', c)} \cdot \frac{e^{E(\mathbf{s})}\, \phi\big(E(\mathbf{s}') - E(\mathbf{s})\big)}{e^{E(\mathbf{s}')}\, \phi\big(E(\mathbf{s}) - E(\mathbf{s}')\big)} = 1. \tag{S8}$$

Mutating codon site $i$ from $c$ ($a = a(c)$) to $c'$ ($a' = a(c')$) shifts $E(\mathbf{s})$ locally by $\Delta E = \rho_i\big(w_i(a') - w_i(a)\big) + \sum_{j\in\mathcal{N}(i)} \big(J_{ij}(a', a_j) - J_{ij}(a, a_j)\big)$ in $O(|\mathcal{N}(i)|)$ operations, so computing all $60\,L$ exit rates $\Lambda(\mathbf{s}) = \sum_{i=1}^{L} \sum_{c'\neq c_i} Q(\mathbf{s} \xrightarrow{i:\, c_i\to c'} \mathbf{s}')$ scales linearly as $O(L \cdot \overline{\deg})$ ($\overline{\deg} \approx 5.5$–$5.9$ active partners/site on `TPK1` and `FOXP3`). Because $E(\mathbf{s})$ depends only on encoded amino acids and forward/reverse single-codon transitions share the same prefactor ($\alpha_i\omega_i$ nonsynonymous, $\alpha_i$ synonymous), Eq. (S8) holds for every amino-acid potential $E(\mathbf{a}(\mathbf{s}))$, site speeds $(\alpha_i, \omega_i) > 0$, and multi-hit DNA parameters $(\kappa, \delta_2, \delta_3)$ ($\delta_2 > 0$ ensuring irreducibility across split codon blocks). Numerical double-precision $61^L$ detailed-balance residuals remain below $5 \times 10^{-13}$ on the bundled `TPK1` and `FOXP3` regression fixtures ($2.27 \times 10^{-13}$ to $4.55 \times 10^{-13}$) and $\leq 1.9 \times 10^{-12}$ ($1.82 \times 10^{-12}$ maximum) across all 100 unseen test proteins.

#### Supplementary Text S5: Path-Integral Training via Poisson Uniformization Bridges

Over a branch of evolutionary length $t$ connecting ancestor sequence $\mathbf{x} \in \mathcal{C}^L$ to descendant sequence $\mathbf{y} \in \mathcal{C}^L$, let $\mathcal{H} = \big((t_1, \mathbf{s}_1), \ldots, (t_m, \mathbf{s}_m)\big)$ denote a continuous-time jump trajectory starting at $\mathbf{s}_0 = \mathbf{x}$ at $t_0 = 0$, executing $m \geq 0$ single-codon transitions $\mathbf{s}_{k-1} \to \mathbf{s}_k$ at times $0 < t_1 < \cdots < t_m < t$, and holding at $\mathbf{s}_m = \mathbf{y}$ across $[t_m, t]$. Under any continuous-time Markov generator $Q$ with exit rate $\Lambda(\mathbf{s}) = \sum_{\mathbf{s}'\neq\mathbf{s}} Q(\mathbf{s}, \mathbf{s}')$, the path density with respect to counting-plus-Lebesgue measure is $p_Q(\mathcal{H} \mid \mathbf{x}, t) = \big[\prod_{k=1}^{m} Q(\mathbf{s}_{k-1}, \mathbf{s}_k)\big] \exp\big(-\sum_{k=0}^{m} \Lambda(\mathbf{s}_k)(t_{k+1} - t_k)\big)$ (with $t_{m+1} = t$). This continuous-time path density retains both the ordered sequence of transient multi-site states $\mathbf{s}_k$ visited along the branch and the exact holding-time survival penalty incurred in each state.

Let $Q_0$ denote the frozen site-independent Rung 3 generator on the same alignment, whose branch transition probability factorizes across sites as $P_0(\mathbf{y} \mid \mathbf{x}, t) = \prod_{i=1}^{L} [e^{tQ_{0,i}}]_{x_i,y_i}$ and whose conditional bridge law $P_0(\mathcal{H} \mid \mathbf{x}, \mathbf{y}, t) = p_{Q_0}(\mathcal{H} \mid \mathbf{x}, t)/P_0(\mathbf{y} \mid \mathbf{x}, t)$ factorizes into $L$ independent single-codon bridges. To sample endpoint-conditioned trajectories at site $i$ from $x_i$ to $y_i$ over duration $t$ without rejection [17], let $\nu_i \geq \max_{c\in\mathcal{C}}(-Q_{0,i}(c, c))$ denote a site uniformization rate and define the stochastic transition matrix $R_i = I + \nu_i^{-1} Q_{0,i}$. Because $e^{tQ_{0,i}} = \sum_{n=0}^{\infty} \frac{e^{-\nu_i t}(\nu_i t)^n}{n!} R_i^n$, the conditional distribution of virtual Poisson jumps $N_i = n$ given endpoints $(x_i, y_i)$ is given on infinite support $n \in \{0, 1, 2, \ldots\}$ in Eq. (S9).

$$P_0(N_i = n \mid x_i, y_i, t) = \frac{e^{-\nu_i t}\, \dfrac{(\nu_i t)^n}{n!}\, [R_i^n]_{x_i,y_i}}{[e^{tQ_{0,i}}]_{x_i,y_i}}, \qquad (n = 0, 1, 2, \ldots). \tag{S9}$$

In numerical implementation (`src/hyphaeon_gen/inference.py`), we set the uniformization rate to $\nu_i = \max(1.05 \max_c[-Q_{0,i}(c, c)],\, 10^{-6})$ (a 5% safety margin ensuring strictly positive self-transitions), truncate Eq. (S9) at $n_{\max} = \min(384,\, \max[24, \lceil \nu_i t + 8\sqrt{\nu_i t + 1} + 12 \rceil])$, and renormalize the truncated probability vector across $0 \le n \le n_{\max}$. Given $N_i = n$, $n$ independent uniform jump times on $(0, t)$ are sorted into $0 < \tau_1 < \cdots < \tau_n < t$, intermediate states $c_1, \ldots, c_{n-1}$ are drawn sequentially via backward-filtered forward transitions $P(c_k \mid c_{k-1}, y_i) = R_i(c_{k-1}, c_k)[R_i^{n-k}]_{c_k, y_i} / [R_i^{n-k+1}]_{c_{k-1}, y_i}$, and virtual self-jumps ($c_k = c_{k-1}$) are dropped. Merging and time-sorting real jumps across all $L$ sites yields a joint proposal trajectory $\mathcal{H}$ with path likelihood ratio $W(\mathcal{H}) = p_Q(\mathcal{H} \mid \mathbf{x}, t)/p_{Q_0}(\mathcal{H} \mid \mathbf{x}, t)$; at zero coupling ($J_{ij} = 0, \rho_i = 1$), $Q \equiv Q_0$ and $\log W(\mathcal{H}) \equiv 0$ to machine precision. Drawing $M$ independent bridge paths $\mathcal{H}^{(1)}, \ldots, \mathcal{H}^{(M)}$ per sampled held-out leaf-to-leaf pair $(\mathbf{x}, \mathbf{y}, t)$ within the leave-clade-out target subtree (sampling stratified shallow, medium, and deep pairs directly via `sample_heldout_clade_cherries` without ancestral imputation) defines the multi-sample importance-weighted lower bound $\mathcal{L}_{\mathrm{IWAE}}(M)$ [18] in Eq. (S10).

$$\mathcal{L}_{\mathrm{IWAE}}(M) = \log P_0(\mathbf{y} \mid \mathbf{x}, t) + \log\left(\frac{1}{M}\sum_{b=1}^{M} W\big(\mathcal{H}^{(b)}\big)\right), \qquad \mathbb{E}_0\big[\mathcal{L}_{\mathrm{IWAE}}(M)\big] \;\le\; \log P(\mathbf{y} \mid \mathbf{x}, t),$$

$$\mathcal{R}_{\mathrm{turn}} = \left(\log \frac{\bar{\Lambda}_{\mathrm{nsyn}}}{\bar{\Lambda}_{0,\mathrm{nsyn}}}\right)^2 + \frac{1}{4\,|\mathcal{O}|}\sum_{o \in \mathcal{O}} \mathrm{relu}\left(\left|\log \frac{\bar{\lambda}_{\mathrm{nsyn},o}}{\bar{\lambda}_{0,\mathrm{nsyn},o}}\right| - 0.25\right)^2. \tag{S10}$$

Stage-B training minimizes $-\frac{1}{|\mathcal{O}|}\mathcal{L}_{\mathrm{IWAE}}(M = 4) + \lambda_{\mathrm{Fro}}\, \overline{(1 - w_e^{\mathrm{prior}})\|J_e\|_F} + \lambda_{\mathrm{distill}}\, \mathcal{L}_{\mathrm{distill}} + \lambda_{\mathrm{turn}} \mathcal{R}_{\mathrm{turn}}$ ($M = 8$ on validation; $\lambda_{\mathrm{Fro}} = 0.012$, $\lambda_{\mathrm{distill}} = 0.0050$, $\lambda_{\mathrm{turn}} = 0.50$) across held-out target-clade codon observations $\mathcal{O}$. Here $\bar{\lambda}_{\mathrm{nsyn},o}$ and $\bar{\lambda}_{0,\mathrm{nsyn},o}$ (with alignment means $\bar{\Lambda}_{\mathrm{nsyn}}, \bar{\Lambda}_{0,\mathrm{nsyn}}$) are path-averaged nonsynonymous exit fluxes under coupled Rung 4 and frozen Rung 3, preventing $\rho_i$ from inflating global $dN/dS$ turnover. The prior conservation weight $w_e^{\mathrm{prior}} = \bar{C}_e^{\mathrm{ESM}} \bar{p}_i \bar{p}_j \in [0, 1]$ protects conserved 3D contacts from Frobenius gate collapse while applying full sparsity on non-contact or polymorphic pairs. In parallel, $\mathcal{L}_{\mathrm{distill}} = \big(\sum_{e \in \mathcal{E}_{\mathrm{teach}}} \bar{p}_i \bar{p}_j \|J_e - \gamma^* \bar{C}_e^{\mathrm{ESM}} J_e^{\mathrm{ESM},\pi}\|_F^2\big) / \big(\sum_{e \in \mathcal{E}_{\mathrm{teach}}} \bar{p}_i \bar{p}_j\big)$ distills exact $20 \times 20$ bidirectional masked-marginal `ESM-2 (650M)` contact couplings $J_{ij}^{\mathrm{ESM}}(a, b)$ projected into the $(\pi_i \otimes \pi_j)$-zero-marginal gauge $J_{ij}^{\mathrm{ESM},\pi} = (I - \mathbf{1}\pi_i^\top) J_{ij}^{\mathrm{ESM}} (I - \pi_j \mathbf{1}^\top)$ across 3,586 training contacts $\mathcal{E}_{\mathrm{teach}}$ ($\gamma^* = 0.35$ calibrated on held-out `TOGA` validation clades with zero mutational-scanning supervision). Held-out corpus and sister-cherry evaluations use $M = 12$ and $M = 64$ bridges, auditing effective sample size $\mathrm{ESS} = (\sum_{b=1}^{M} W_b)^2 / \sum_{b=1}^{M} W_b^2$. On two-codon $61^2$-state ($3{,}721 \times 3{,}721$) coupled matrix-exponential checks, an archived pre-distillation checkpoint check with 4,000 bridges on `TPK1` `Leu26`–`Ala129` (7.5 Å; `paper/data/exact_path_integral_check.json`) gave $-15.37479 \pm 0.00509$ versus exact Krylov $-15.36708$ nats ($\mathrm{ESS} = 3{,}624/4{,}000$). Under the promoted Rank-6 checkpoint (`SHA-256: 0bee3f8c...`; `paper/data/eval_steven_weaver_review_controls.json`), $3{,}721 \times 3{,}721$ coupled detailed balance holds to $1.25 \times 10^{-16}$ with exact zero-coupling parity (0.0 nats, $\mathrm{ESS} = 4{,}096/4{,}096$). On conserved salt bridge `Asp54`–`Arg76` ($\|J\|_F = 20.66$, $t = 0.5$), 4,096 bridges track the $+1.77$-nat exact coupled transition lift ($-21.43 \to -19.65$ exact versus $-19.44$ bridge, $\mathrm{ESS} = 3{,}939/4{,}096$), while on co-evolving contact `Lys169`–`Glu230` (4.5 Å; main-text Fig. 6C) 4,096 bridges match the exact matrix exponential within $3.6 \times 10^{-5}$ nats (99.8% ESS).

Because Rung 4 introduces both per-site unary attenuation $\rho_i$ and pairwise couplings $J_{ij}$, we separate static first-order recalibration from dynamic multi-site trajectory coupling across every evaluated branch or sister cherry $(\mathbf{x} \to \mathbf{y}, t)$. Let $w_{\mathrm{eff},i}^{\mathrm{med}}(a) = \rho_i w_i(a) + \frac{1}{K}\sum_{k=1}^{K} \sum_{j \in \mathcal{N}(i),\, a_{k,j}^{\mathrm{med}} \neq \mathrm{gap}} J_{ij}(a, a_{k,j}^{\mathrm{med}})$ denote the static medoid-background one-body effective potential (averaging the $K = 4$ dispersed medoid contexts with equal $1/K$ weights without bridge sampling) and $Q_i^{\mathrm{med}}$ its site-independent

$61 \times 61$ rate matrix at $\lambda_{\text{R3}}$ (or at its own 1-scalar full-tree MLE $\hat{\lambda}_{\text{med}}$, promoted as `Static-Medoid R4` in main-text Table 3, scoring $-43.05$ nats/column and $-3.313$ Cherry Var-AA). Total Rung 4 coupled log-likelihood gain then decomposes alongside the one-body-invariant sister-cherry co-substitution work $W_{\text{cherry}}$ in Eq. (S11).

$$\Delta\mathcal{L}_{\text{R4}}(\mathbf{x}, \mathbf{y}, t) = \underbrace{\sum_{i=1}^{L} \log \frac{[e^{tQ_i^{\text{med}}}]_{x_i,y_i}}{[e^{tQ_{0,i}}]_{x_i,y_i}}}_{\Delta\mathcal{L}_{\text{1body,med}} \text{ (static mean-field)}} + \underbrace{\left[\mathcal{L}_{\text{IWAE}}(M) - \sum_{i=1}^{L} \log[e^{tQ_i^{\text{med}}}]_{x_i,y_i}\right]}_{\Delta\mathcal{L}_{\text{dyn}} \text{ (pure dynamic trajectory epistasis)}},$$

$$W_{\text{cherry}}(i, j; \mathbf{x}, \mathbf{y}) = \frac{1}{2}\Big[J_{ij}(a_{x,i}, a_{x,j}) + J_{ij}(a_{y,i}, a_{y,j}) - J_{ij}(a_{x,i}, a_{y,j}) - J_{ij}(a_{y,i}, a_{x,j})\Big]. \tag{S11}$$

Adding arbitrary one-body terms $u_i(a) + v_j(b)$ to $J_{ij}(a, b)$ cancels identically in $W_{\text{cherry}}$, so $W_{\text{cherry}} > 0$ across double-variable coupled sister-cherry pairs ($a_{x,i} \neq a_{y,i}$, $a_{x,j} \neq a_{y,j}$, $(i, j) \in \mathcal{E}$) provides a pure second-order test against incompatible cross-chimeras. Across the 100-gene unseen benchmark (78 clusters, 1,947 sister cherries, 792,766 cherry-codon pairs, $M = 64$ bridges; `paper/data/test100_78cluster_rank6_50shard.json`), Unified Rank-6 total Rung 4 gain is $+18{,}491.4$ nats (78-cluster 95% CI $[+14{,}191, +23{,}216]$; 99/100 genes and 77/78 clusters positive, cluster Wilcoxon $p = 1.75 \times 10^{-14}$, per-gene mean ESS $= 51.4/64$, cherry-pooled mean ESS $= 51.2/64$). On the identical 1,947 sister cherries, unary attenuation $\rho_i w_i$ alone without $J_{ij}$ loses $-1{,}508.8$ nats (`paper/data/eval_100gene_bars_controls.json`; $-3{,}935.9$ nats in 1-scalar full-tree Felsenstein LogL). Static medoid projection $\Delta\mathcal{L}_{\text{1body,med}}$ accounts for $+17{,}526.8$ nats (94.8%, 78/78 clusters positive, 95% CI $[+13{,}523, +21{,}952]$), and dynamic partner fluctuations add $\Delta\mathcal{L}_{\text{dyn}} = +964.6$ nats (5.2%, 95% CI $[+695, +1{,}280]$, 73/78 clusters positive, cluster Wilcoxon $p = 1.78 \times 10^{-13}$). Relative to co-evolution-only Rank-4, Rank-6 conserved-contact distillation leaves total sister-cherry gain unchanged ($+13.5$ nats, 95% CI $[-168, +215]$, $p = 0.259$) while halving $\Delta\mathcal{L}_{\text{dyn}}$ from $+1{,}826.7$ to $+964.6$ nats ($-862.1$ nats, 95% CI $[-1{,}128, -637]$, 7/78 clusters higher in Rank-6, $p = 1.27 \times 10^{-13}$). Mean $W_{\text{cherry}}$ across 62,990 double-variable events correspondingly shifts from $+0.01939$ to $+0.00814$ nats (95% CI $[+0.00721, +0.00927]$, versus $+0.00002$ nats under within-cherry partner permutation, $p = 0.409$) because distilling static structural contacts sharpens the static medoid baseline.

Across all 1,129 held-out test alignments (517 clusters, 7,327,848 pair-codons on $N_{\text{in}} = 36$ context taxa pruning 69.6% of edges to 2.60 active edges/site, $M = 12$ bridges), total coupled LCO gain over Rung 3 is $+167{,}467.4$ nats (`paper/data/eval_bars_v2_m3_cpu.json` and `paper/data/eval_steven_weaver_review_controls.json`). That gain averages $+0.0229$ nats/observation (ESS $= 10.0/12$) and is positive on 1,095/1,129 (97.0%) alignments and 507/517 (98.1%) clusters (cluster Wilcoxon $p = 3.7 \times 10^{-86}$). On the 251 alignments (182 clusters) strictly $< 30\%$ identical to all `HyphAeon` v1 pretraining, coupled LCO gain reaches $+41{,}323.2$ nats (177/182 [97.3%] clusters positive, $p = 1.8 \times 10^{-31}$). Unary attenuation $\rho_i w_i$ alone loses $-10{,}254.0$ nats ($+177{,}721.5$ nats coupled gain over $\rho_i w_i$), while full-alignment static medoid projection $\Delta\mathcal{L}_{\text{1body,med}}$ reaches $+177{,}335.0$ nats. Subtracting that static projection leaves negative dynamic epistasis $\Delta\mathcal{L}_{\text{dyn}} = -9{,}867.5$ nats (174/1,129 [15.4%] alignments positive; $-9{,}726.5$ nats [95% CI $[-11{,}377, -8{,}182]$] on an independent seed). A 100-gene bridge-scaling audit across all 1,600 stratified held-out pairs (`paper/data/eval_bars_v3_controls.json`) traces that sign difference to the 1-body medoid baseline alongside finite-$M$ Jensen slack: total coupled gain rises from $+16{,}148.3$ nats at $M = 12$ (ESS $= 9.97/12$) to $+16{,}215.8$ at $M = 64$ (ESS $= 51.1/64$) and $+16{,}243.9$ at $M = 256$ (ESS $= 201.2/256$). Relative to the single central context medoid ($K = 1$, $\Delta\mathcal{L}_{\text{1body,med}} = +16{,}923.1$ nats), $\Delta\mathcal{L}_{\text{dyn}}$ narrows from $-774.7$

nats (17/100 genes positive at $M = 12$) to $-707.3$ ($M = 64$) and $-679.2$ ($M = 256$), whereas relative to the dispersed $K = 4$ context-medoid average ($+15{,}681.3$ nats) $\Delta\mathcal{L}_{\text{dyn}}$ is positive across all three budgets ($+467.0 \to +534.5 \to +562.6$ nats, 54–56/100 genes positive across $n = 705$ shallow [$+46.0 \to +47.9$, $\text{ESS}/M = 0.95$], $n = 715$ medium [$+122.6 \to +146.7$, 0.75], and $n = 180$ deep pairs [$+298.4 \to +368.0$, 0.28]; on the 509 disjoint NJ sister cherries strictly inside $\mathcal{T}_{\text{out}}$, $\Delta\mathcal{L}_{\text{dyn}} = -40.8 \to -37.6$ nats at $\text{ESS}/M = 0.94$). Meanwhile, sister-cherry chimera work reaches $W_{\text{cherry}} = +0.00610$ nats across 1,120,686 co-substituting pairs (57.1% positive; 517-cluster 95% CI $[+0.00578, +0.00644]$, 468/510 active clusters positive, $p = 1.3 \times 10^{-66}$). Under strictly split-first context-only testing on `Test-100` (`LCO_strict`; 0/100 target-clade medoid overlap, 385 held-out clade cherries, 155,154 codons), context-only 64-bridge Rung 4 beats Rung 3 on 97/100 genes (75/78 clusters, $+1{,}602.3$ nats $[+1{,}152, +2{,}144]$, $p = 2.6 \times 10^{-14}$). Context-only Rung 4 matches context-only `Static-Medoid R4` on those held-out cherries within $-12.1$ nats ($p = 0.50$; exact Felsenstein `LCO_strict` is $-0.6854$ at Rung 3 versus $-0.6884$ at context-only `Static-Medoid R4`). Stratified by sister-cherry divergence on `Test-100`, cherry-pooled 64-bridge ESS averages 54.2 on shallow cherries ($d \leq 0.15$, $n = 1{,}759$, median 58.5) and 23.2 on medium cherries ($0.15 < d \leq 0.35$, $n = 182$, median 20.8), dropping to 13.8 on sparse deep cherries ($d > 0.35$, $n = 6$, median 5.7). Rung 4 per-site variable-AA scores such as $-3.429$ add the log-mean-exp of local bridge factors to Rung 3 site log-probabilities as an unnormalized site diagnostic, whereas $\mathcal{L}_{\text{IWAE}}$ scores the valid joint vector. On 64-species synthetic alignments evolved under site-independent Rung 2a and Rung 3 nulls ($J_{ij}^{\text{true}} \equiv 0$, 30 unseen genes; `paper/data/eval_null_and_n_scaling.json`), 100% of Rung 4's positive total bridge score ($+1{,}110.5$ and $+734.9$ nats on 24-bridge sister cherries) comes from static $\rho_i < 1$ shrinkage tempering of finite-sample variance in re-estimated $\hat{w}_i$. By contrast, $\Delta\mathcal{L}_{\text{dyn}}$ is negative on 30/30 LCO nulls and $W_{\text{cherry}}$ vanishes ($p = 0.16$ and 0.20, versus $p = 9.2 \times 10^{-4}$ on the 30 natural alignments). On held-out `TPK1` (16 disjoint sister cherries, $\text{ESS} = 53.2/64$) and `FOXP3` (20 disjoint sister cherries, $\text{ESS} = 55.7/64$; `paper/data/case_studies_rank6_50shard.json`), 64-bridge gains $+65.8$ and $+150.1$ nats decompose into $\Delta\mathcal{L}_{\text{1body,med}} = +63.8$ and $+144.4$ nats plus $\Delta\mathcal{L}_{\text{dyn}} = +2.0$ and $+5.7$ nats. Sister-cherry chimera work reaches $W_{\text{cherry}} = +0.0048$ nats on 291 `TPK1` events ($p = 0.084$, null $+0.0015$) and $+0.0081$ nats on 422 `FOXP3` events ($p = 2.9 \times 10^{-8}$, null $-0.00034$, $p = 0.79$); on 16 longer distance-stratified `FOXP3` tip pairs ($\text{ESS} = 24.2/64$), $\Delta\mathcal{L}_{\text{dyn}}$ flips to $-5.07$ nats (`paper/data/eval_bars_v2_local.json`).

#### Supplementary Text S6: Benchmark Protocols and Architectural Boundaries

Homology-split proteome benchmarks, three-regime posterior predictive simulation protocols, pure-fitness variant scoring rules, and formal scope limits follow locked evaluation contracts across all datasets. Our mammalian proteome evaluation uses curated `TOGA` alignments of $N = 64$ species per gene [1] (15,053 alignments across 5,813 disjoint $< 30\%$ pairwise amino-acid identity clusters, 0 cross-split clusters: 12,795 train [4,691 clusters], 1,129 validation [605 clusters], 1,129 held-out test [517 clusters, median 1 gene/cluster, maximum 92]; `paper/data/toga_v4_splits_manifest.json.gz`). Because the pretrained `HyphAeon` backbone [12] was trained on sitewise `MEME` likelihood-ratio statistics [19] across 10,513 `TOGA` alignments (10,368 overlapping the 15,053-gene corpus), we audit pretraining overlap across all test cohorts (`paper/data/eval_review_round1_controls.json`). Across the held-out test set, 454/1,129 (40.2%) alignments were absent from `HyphAeon` pretraining and 251/1,129 (22.2%, 182 clusters) lie at $< 30\%$ identity to every `HyphAeon` pretraining gene. Tutorial `TPK1` is $< 30\%$-disjoint from both `HyphAeon` v1 and Stage-A/B training, whereas `FOXP3` was included in `HyphAeon` v1 `MEME` pretraining; frozen `ESM-2 (650M)` additionally carries `UniRef50` exposure across natural protein families. On the 100-gene benchmark (78 clusters), zero-shot Rung 3 wins plug-in `BIC` and `AICc` on 51/51 non-pretrained genes and 31/31 $< 30\%$-to-pretraining genes (26 clusters), while 835.7-parameter Rung 2b achieves higher unpenalized in-sample Tree LL ($-43.27$ versus $-43.44$ nats/column). Because plug-in `BIC`/`AICc` ($k = 1$) does not penalize alignment-conditioned degrees of freedom, we treat it as secondary to strictly split-first out-of-sample leave-clade-out likelihood (`LCO_strict`). To test whether non-neural alignment counting reproduces Rung 3, we evaluate Empirical-Bayes Dirichlet-shrinkage baselines (`EB-Dirichlet`) combining weighted frequencies $p_{w,i}(a)$ and subtree depth $T_i$ with prior $p_{0,i}(a) \propto \pi_0(a)e^{\beta_0 w_{0,i}(a)}$ via $p_{\mathrm{post},i}(a) = (T_i p_{w,i}(a) + \alpha_{\mathrm{EB}} p_{0,i}(a))/(T_i + \alpha_{\mathrm{EB}})$ and $w_i^{\mathrm{EB}}(a) = \beta_0 w_{0,i}(a) + \frac{T_i}{T_i + \tau_{\mathrm{EB}}}[\gamma_{\mathrm{EB}} \log(p_{\mathrm{post},i}(a)/\pi_0(a)) - \beta_0 w_{0,i}(a)]$ (fixing $\gamma_{\mathrm{EB}} = 1$ in 2-parameter `EB` and fitting $(\beta_{\mathrm{prior}}, \gamma_{\mathrm{EB}}, \tau_{\mathrm{EB}}, \alpha_{\mathrm{EB}}, \omega_{\mathrm{EB}})$ in 5-parameter `EB` on training alignments). Under the package's leaf-referenced `ACL` weights ($N_{\mathrm{eff}} = 1.28$ across $N = 64$; 1.14 s/gene; `paper/data/eval_steven_weaver_review_controls.json`), 2-parameter `EB-Dirichlet` scores $-46.57$ nats/column Tree LL, $-3.633$ Cherry Var-AA, and $-0.7171$ nats/codon under strictly split-first context-only leave-clade-out testing (`LCO_strict`; $-0.7163$ for 5-parameter `EB`). Recalibrating `EB-Dirichlet` under true midpoint-rooted Neighbor-Joining phylogenetic covariance ($N_{\mathrm{eff}} = 19.93$ on `Test-100`; 17.49 on `TPK1`, 21.38 on `FOXP3`) lifts Tree LL to $-45.42$ ($-45.20$ for 5-parameter `EB`), Cherry Var-AA to $-3.476$ ($-3.440$), and `LCO_strict` to $-0.7143$ ($-0.7133$). Unrooted Henikoff ($N_{\mathrm{eff}} = 59.41$) and uniform (62.90) weights reach $-44.38$ / $-44.47$ Tree LL ($-44.12$ / $-44.18$ for 5-parameter `EB`; Rung 3 wins 99/100 plug-in `BIC` against midpoint-NJ `EB-2p` and 74–75/100 against Henikoff/uniform `EB-2p`). Out-of-sample `LCO_strict`, however, stays at $-0.7146$ ($-0.7127$ for 5-parameter `EB`), where Rung 3 ($-0.6854$) wins 99/100 genes (77/78 clusters, $p \leq 2.9 \times 10^{-14}$) across every weighting scheme. Matched disjoint sister-cherry scores in main-text Table 2 derive from `paper/data/eval_review_round1_controls.json` (`TPK1` 16 sisters, 335 var-AA; `FOXP3` 20 sisters, 492 var-AA).

Three posterior predictive simulation regimes test structural and sequence realism. In Regime 1 (ancestral-root tree simulation across 30 unseen test genes in 23 clusters; 12/30 absent from and 4/30 at $< 30\%$ identity to `HyphAeon` v1; `paper/data/eval_sparsej_all.json`), root sequences $\mathbf{s}_0$ are drawn from the exact Felsenstein root posterior for Rungs 0–3 ($10\,L$-step coupled Metropolis-refined Rung 3 root surrogate at Rung 4). Those roots are evolved down $\mathcal{T}$ via exact continuous-time Gillespie simulation [20] (8 replicates/gene) to measure site amino-acid Jensen–Shannon divergence (JSD) and variable-site Grantham distance [21]. In Regime 2 (unseeded stationary sampling from alignment-conditioned fields without a starting sequence; `paper/data/eval_30gene_esmfold.json` and `paper/data/eval_30gene_omegafold.json`), sequences are drawn via independent multinomials (Rungs 0–3) or $50\,L$-step Metropolis–Hastings Gibbs sweeps [22] from random initialization (Rung 4, averaging 47.4% amino-acid divergence [52.6% identity] to human wild type). Translations are folded in `ESMFold` (`esmfold_v1`) and single-sequence `OmegaFold` (`release1` [23]) and scored by Kabsch $C\alpha$ RMSD [24] and TM-score [25] against each predictor's own wild-type model (328 `OmegaFold` structures total: 302 across the 30-gene panel plus 26 on flagship `TPK1` and `FOXP3` Forkhead). Across the 30 test proteins, `ESMFold` folds 17/30 wild types to pLDDT $\geq 75$ and `OmegaFold` folds 8/30. On the matched 17-gene `ESMFold`-confident cohort ($n = 68$ draws/model), Rungs 0–1 pass TM $\geq 0.70$ on 0/68 draws in both predictors (median TM $= 0.138$ `ESMFold`, 0.076 `OmegaFold`). Rungs 2a, 3, and 4 pass 88.2% (60/68), 85.3% (58/68), and 82.4% (56/68) in `ESMFold`, alongside 39.7% (27/68, median TM $= 0.662$), 36.8% (25/68, median 0.633), and 39.7% (27/68, median 0.631, median RMSD $= 8.50$ Å) in `OmegaFold`. On the 8-gene `OmegaFold`-confident subset ($n = 32$ draws/model), Rungs 0–1 pass 0/32 (median TM $= 0.080$), while Rung 2a reaches median TM $= 0.699$ (8-gene mean 0.677; 16/32 [50.0%] at TM $\geq 0.70$, 81.3% at TM $\geq 0.50$, median pLDDT $= 78.7$). Rung 3 reaches median TM $= 0.702$ (mean 0.673; 16/32 [50.0%] at TM $\geq 0.70$, 84.4% at TM $\geq 0.50$, median pLDDT $= 77.1$), and Rung 4 reaches 0.711 (mean 0.662, splitting 4/8 gene means versus Rung 3, mean $\Delta = -0.011$; 17/32 [53.1%] at TM $\geq 0.70$, 81.3% at TM $\geq 0.50$, median pLDDT $= 76.8$, median RMSD $= 6.38$ Å). Thus Rungs 3–4 slightly trade unseeded foldability relative to 6-parameter Rung 2a while markedly outperforming flat rate models (0%), retaining 50.0% (8/16 across 4 genes) and 75.0% (6/8 across 2 `OmegaFold`-confident genes) pass rates at TM $\geq 0.70$ on the strictly $< 30\%$-`HyphAeon`-v1-disjoint subset. On flagship draws, `TPK1` Rung 2a folds 6/6 sequences in `OmegaFold` (TM $= 0.972$), and `FOXP3` Forkhead Rung 2a reaches `OmegaFold` TM $= 0.426$ (33.3% at TM $\geq 0.70$, versus 83.3% and TM $= 0.772$ in `ESMFold`).

In Regime 3 (longitudinal branch trajectories and matched-divergence `EvoDiff` comparisons [26]; `experiments/generative_fidelity/`, Supplementary Figs. S2–S3), 969 records (647 `HyphAeon-Gen` snapshots across $t_{\text{tree}} \in [0.10, 256.0] \cup \{\infty\}$, 198 `EvoDiff` designs, 122 non-human mammal orthologs, and 2 human wild types) deduplicate to 908 unique amino-acid sequences (`experiments/generative_fidelity/data/sequence_naturalness/deduplication_manifest.json`). Forward trajectories from `hg38` (Supplementary Fig. S2) show uniform `MG94` crossing TM $= 0.70$ at $\tau_{0.70} = 1.12$ and 0.33 scaled tree-branch units ($t_{\text{tree}}$) on `TPK1` and `FOXP3`, while $2L$-parameter `FEL` stretches $\tau_{0.70}$ to 28.05 and 46.79 tree-branch units ($25\times$ and $142\times$ longer). Both rate-only models cross below TM $= 0.70$ once realized amino-acid divergence exceeds 52.1% / 58.9% on `TPK1` or 25.0% / 26.6% on `FOXP3`, before collapsing to TM $< 0.20$ at terminal divergence. Across 65 paired generated snapshots (67 structures including 2 wild-type references), `ESMFold` and `OmegaFold` correlate at Pearson $r = 0.9933$ with 100% agreement at TM $\geq 0.70$. Rungs 2a–4 instead remain folded at $t = \infty$ ($350\,L$-step Metropolis–Hastings chains from both `hg38` and random codons): Rung 4 reaches TM $= 0.988$ (`ESMFold`) and 0.975 (`OmegaFold`) at 41.3% divergence on `TPK1` and 0.883 / 0.902 at 28.2% divergence on `FOXP3`. Under high-temperature $\beta E(\mathbf{s})$ relaxation on `TPK1`, site-independent Rung 3 holds TM $\geq 0.70$ out to 69.6% divergence (68.9% at unary $\rho_i w_i$, 66.3% at Rung 4, and 55.0% at Rung 2a). Evaluating six judges (`ProGen2-Medium` [27], `ProteinMPNN` [28], `ProtBert` [29], non-human `HMMER3` [30], `ESM-2` circularity control, and coding-DNA statistics) confirms two boundaries. First, `ESM-2` pseudo-likelihood inflates Rung 2a on `FOXP3` by $+20.1$ to $+25.1$ SD relative to `ProGen2`/`ProteinMPNN`; second, amino-acid-only $E(\mathbf{s})$ over `F3×4` erases vertebrate `C3pG1` `CpG` depletion (0.383 and $0.257 \rightarrow 0.90$–1.16) and raises synonymous `RSCU` JSD 1.9–4.8-fold ($0.0123 \rightarrow 0.0584$ bits [$4.77\times$] at `FOXP3` Rung 4). Equipping `EvoDiff-MSA` (100M params) and `EvoDiff-Seq` (38M params; 6.5–$17\times$ smaller than frozen 650M `ESM-2`) with closed-loop Kullback–Leibler Lagrange tilting ($\lambda_{\text{KL}}$ solved by 48-step bisection) matches target divergences $\{15\%, 28\%, 42\%, 55\%, 68\%\}$ within $< 1.1\%$ SD (Supplementary Fig. S3). On `TPK1`, Rungs 3–4 beat `EvoDiff` across 15–70% divergence (Rung 3 leads Rung 4 on `ProGen2`/`ProteinMPNN`). Specifically, Rung 4 gains $+0.59$ to $+0.95$ nats/residue over `EvoDiff-MSA` on `ProGen2` in 10–50% ($+0.08$ in 50–62%) and $+0.35$ to $+0.47$ on `ProteinMPNN` in 22–62%, holding TM $= 0.951$ versus 0.551 `EvoDiff-MSA` at 50–62%. On `FOXP3` (2.3% mammalian Forkhead divergence), Rung 4 leads TM (0.883), `ProteinMPNN` ($-2.158$), and `HMMER3` (1.778) in 22–35% while `EvoDiff-Seq` leads `ProGen2` ($-1.921$ versus $-2.347$) and `ProtBert` ($-1.704$

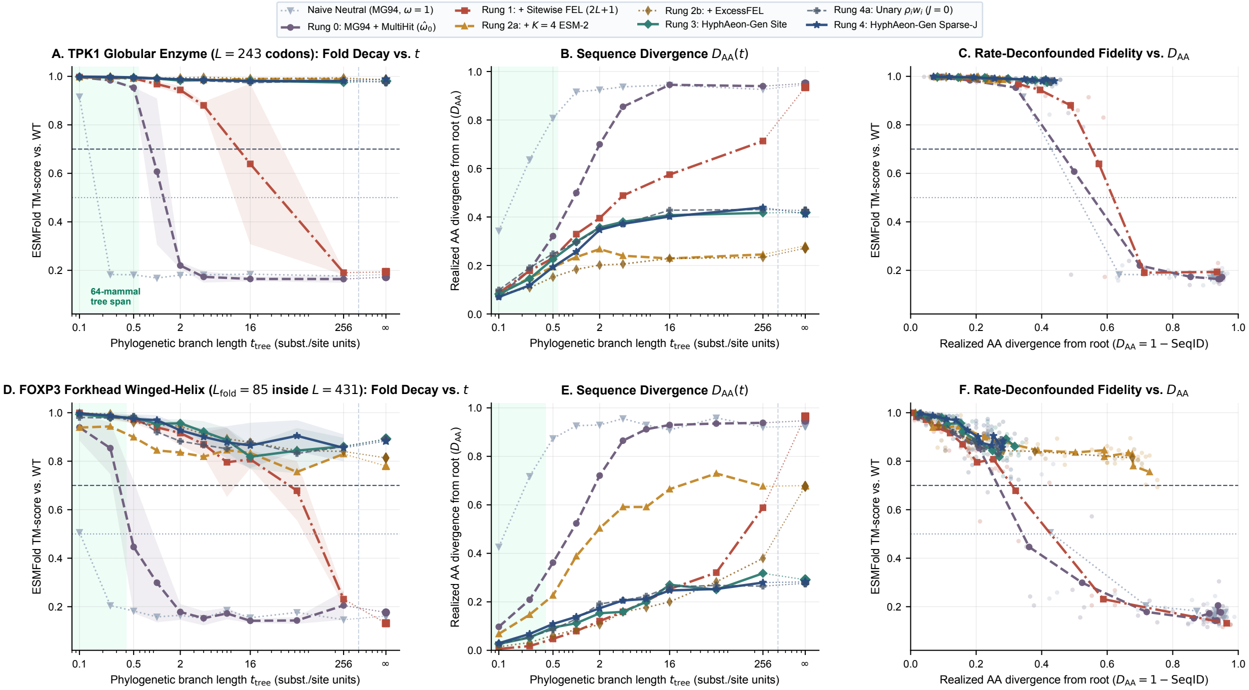


Figure S2: **Longitudinal branch-length and divergence-deconfounded fold retention across the codon hierarchy.** (**A–C**) `TPK1` ($L = 243$) `ESMFold` TM-score versus branch length $t_{\text{tree}} \in [0.1, 256]$ and $t = \infty$ (**A**), realized amino-acid divergence $D_{\text{AA}}(t)$ (**B**), and rate-deconfounded TM-score versus $D_{\text{AA}}$ (**C**), including unary control $\rho_i w_i$ ($J_{ij} \equiv 0$). (**D–F**) Same progression on `FOXP3` Forkhead ($L_{\text{fold}} = 85$); sitewise `FEL` delays collapse in branch-length units yet unfolds along the same divergence cliff as `MG94`, whereas Rungs 2a–4 stay folded at $t = \infty$.

versus $-1.749$). Above 35% divergence, broad `UniRef` priors (Rung 2a TM $= 0.829$; `EvoDiff-Seq` 0.758) outperform narrow-clade conditioning (`EvoDiff-MSA` 0.195).

Clinical and single-mutant missense evaluations score mutant $\mathbf{s}'$ relative to wild type $\mathbf{s}$ strictly via pure protein log-fitness difference $\Delta E = E(\mathbf{s}') - E(\mathbf{s})$, omitting $\log \pi_0$ degeneracy terms (`paper/data/eval_sparsej_all.json`). `ClinVar` GRCh38 evaluation [31] covers 85,955 unambiguous pathogenic/likely-pathogenic (30,918) and benign/likely-benign (55,037) missense alleles across 11,181 human genes, including 5,868 variants in unseen $< 30\%$-identity Stage-A/B test clusters. Exact canonical Ensembl transcript and substitution matching against `AlphaMissense_isoforms_aa_substitutions.tsv.gz` [32] covers 14,442 proteome-wide and 891 unseen variants (15.2% of 5,868, because 84.8% of `TOGA` transcripts map to non-canonical isoforms or lack precomputed `AlphaMissense` isoform rows). On those 891 matched unseen variants, pooled AUROC rises from 0.882 ($K = 4$ `ESM-2`) to 0.931 (Rung 3) and 0.929 (Rung 4) versus 0.961 (`AlphaMissense`). Across all 5,868 unseen test variants (89 balanced genes; 404 clusters), pooled AUROC rises from 0.903 ($K = 4$ `ESM-2`) and 0.905 (Rung 2a) to 0.935 (Rung 3) and 0.936 (Rung 4). Across the 1,149 variants (140 clusters) strictly $< 30\%$ identical to `HyphAeon` v1 pretraining, AUROC likewise rises from 0.916 (Rung 2a) to 0.933 (Rung 3) and 0.934 (Rung 4). Macro-averaged within-gene AUROC rises from 0.890 to 0.914 (Rung 3) and 0.909 (Rung 4) ($0.887 \rightarrow 0.943$ and 0.923 across the 12 balanced `AlphaMissense`-matched unseen

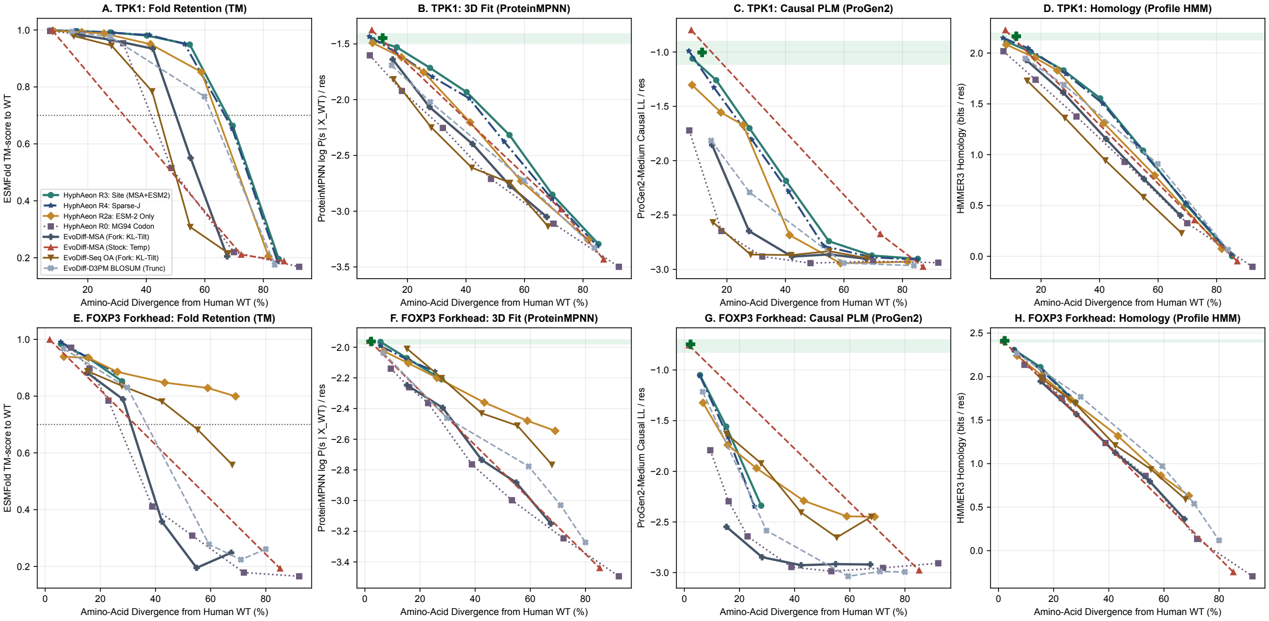


Figure S3: **Matched-divergence protein naturalness and fold retention compared with `EvoDiff`.** (**A–D**) `TPK1` `ESMFold` TM-score (**A**), `ProteinMPNN` inverse-folding log-likelihood (**B**), `ProGen2-Medium` causal log-likelihood (**C**), and non-human `HMMER3` homology bit score (**D**) across 15–85% divergence from human wild type (shaded band: 59 non-human placental mammals). (**E–H**) Same four evaluators on `FOXP3` Forkhead (2.3% divergence): Rungs 3–4 lead TM, `ProteinMPNN`, and `HMMER3` below 29% divergence, while `UniRef` priors (Rung 2a, `EvoDiff-Seq`) lead above 35%.

genes, versus 0.984 `AlphaMissense`). Across all 1,145 balanced proteome genes ($\sim 92\%$ training alignments), pooled AUROC rises from 0.911 to 0.932 (Rung 3) and 0.934 (Rung 4) while within-gene AUROC declines slightly from 0.906 ($K = 4$ `ESM-2`) and 0.908 (Rung 2a) to 0.900 (Rung 3) and 0.899 (Rung 4). On `TPK1`'s 8 `ClinVar` alleles, AUROC shifts from 1.000 to 0.857; on `FOXP3`'s 45 alleles (19 Forkhead 337–421, 24 N-terminal 1–336, 2 benign C-terminal 422–431), AUROC shifts from 0.860 to 0.798 and 0.783 as stronger N-terminal conservation increases penalties where 17 benign alleles reside. Mammalian Compensated Pathogenic Deviation analysis [33] evaluates predicted background fitness contrast $\Delta\Delta E_{\text{rescue}} = [E(\mathbf{s}^{\text{carrier}}_{i\leftarrow b}) - E(\mathbf{s}^{\text{carrier}}_{i\leftarrow a_{\text{WT}}})] - [E(\mathbf{s}^{\text{human}}_{i\leftarrow b}) - E(\mathbf{s}^{\text{human}}_{i\leftarrow a_{\text{WT}}})]$ (a model background contrast, not an experimental rescue assay) across 480 human pathogenic alleles native in at least one non-human mammal (28 in unseen Stage-A/B test clusters). Under the primary 100% carrier-free protocol (476 testable all-split cases across 466 testable of 470 unique carrier masks and 194 clusters; 28 unseen across 12 clusters; `paper/data/eval_steven_weaver_review_controls.json`), every carrier mammal is excised prior to $K = 4$ medoid selection, `ESM-2` extraction, contact-graph construction, and Rung 3/4 encoding (89/470 masks overlapped original medoids; 4 masks leaving $< 4$ species excluded). At strict $10^{-12}$ tolerance (avoiding double-counting 3 sub-$10^{-12}$ cancellation residuals), carrier-free inference yields exactly 214 positive (45.0% overall; $214/329 = 65.0\%$ of non-zero contrasts; $211/326 = 64.7\%$ of active-partner cases), 115 negative (24.2%), and 147 zero (30.9%) contrasts ($214 + 115 + 147 = 476$; median 0.000 nats, mean $+0.043$ nats [95% CI $[+0.027, +0.058]$], 194-cluster Wilcoxon $p = 7.6 \times 10^{-6}$, variant $p = 6.9 \times 10^{-12}$). On unseen test clusters, 100% carrier-free excision yields 13 positive, 6 negative, and 9 zero contrasts (46.4% positive, 68.4% of 19 active cases, median 0.000 nats, mean $+0.045$ nats, underpowered at $n = 28$ with cluster Wilcoxon $p = 0.16$, variant $p = 0.23$). Secondary carrier-included baselines reach 65.0% (312/480 positive at $10^{-12}$ tolerance, 103 negative, 65 zero, cluster $p = 1.3 \times 10^{-17}$) overall and 57.1% (16/28, variant $p = 0.065$, cluster $p = 0.0098$) unseen.

On 66 single-mutant human `ProteinGym v1.3` assays [34] (6 in validation/test clusters; `paper/data/eval_sparsej_all.json`), alignment-pooled $K = 4$ `ESM-2 (650M)` ($\bar{\rho} = 0.448$; unseen 0.453) and Rung 2a (0.452; unseen 0.448) outscore mammalian-conditioned Rung 3 (0.392; unseen 0.378) and raw Rung 4 (0.387; unseen 0.375). Across the 9 human assays carrying multi-mutants (0/9 unseen), total correlation drops from 0.407 at Rung 2a to 0.256 at raw Rung 4 while pairwise contact epistasis rises from $-0.022$ in Rank-4 to $+0.146$. We next evaluate all 69 multi-mutant assays in `ProteinGym v1.3` (1,840,084 variants, depths $k = 1 \ldots 44$, across 66 distinct proteins and 67 UniProt-selection groups) and all 50 `Tsuboyama_2023` folding domains (`EpistasisBench`, 50,812 double mutants [35]; `paper/data/proteingym69_epistasisbench50_rank6_50shard.json` and `paper/data/proteingym69_steven_review_controls.json`). Coding alignments and `IQ-TREE` (`GTR+G`) phylogenies [36] from Ensembl Compara [37] and UniProt/ENA `CDS` records were partitioned by mutual $< 30\%$ identity within `ProteinGym` into a 22-assay (22-target) development split (`Dev-22`) and a 47-assay (44-target) readout holdout (`Holdout-47`). `Holdout-47` comprises `HoldoutA-24` (24 assays / 23 targets) and `ConfirmB-23` (23 assays / 21 targets), covering 32 `Holdout` and 13 `ConfirmB` domains in `EpistasisBench`. Cross-referencing all 66 `ProteinGym` wild-type targets against all 15,053 `TOGA` proteins by exact Smith–Waterman local alignment confirms that `Holdout-47` is disjoint from `Dev-22` rather than from `TOGA`: 22/47 `Holdout-47` assays (12 exact `TOGA train` and 2 `TOGA val` orthologs plus 8 homologs) share $\geq 30\%$ identity with `TOGA train`/`val` (17/32 in `EpistasisBench Holdout-32`). Excluding all $\geq 30\%$ `TOGA-train`/`val` matches isolates 28 strictly `TOGA`-disjoint multi-mutant assays across 26 proteins (27 assays also $< 30\%$ to all `HyphAeon` v1 pretraining; 46 non-mammalian assays; and 16 strictly `TOGA`-disjoint `EpistasisBench` domains). Uncertainty is quantified by 5,000-replicate hierarchical bootstrap resampling, reporting $P$ explicitly as the fraction of positive bootstrap replicates.

To bridge shallow laboratory fold tolerance and deep evolutionary coupling without per-assay labels, the fixed seven-constant post-hoc DMS readout (`Blind EB`, calibrated on `Dev-22`) combines site $i$'s inverse-Simpson effective sample size $N_{\mathrm{eff},i}^{\mathrm{ACL}} = 1/\sum_{t\in\mathcal{V}_i} v_{i,t}^2$, weighted Shannon entropy $H_i^{\mathrm{ACL}} = -\sum_{a=1}^{20} p_{\mathrm{ACL},i}(a)\log p_{\mathrm{ACL},i}(a)$, and contact degree $d_i = \sum_{j:(i,j)\in\mathcal{E}} \bar{C}_{ij}^{\mathrm{ESM}}$ into $n_i = N_{\mathrm{eff},i}^{\mathrm{ACL}} H_i^{\mathrm{ACL}}(1 - 0.40\,e^{-0.5d_i})$, with $\kappa_{\mathrm{EB}} = 4$ and $b(k) = 4\max(0, k-2)^2$ in Eq. (S12).

$$S_{\mathrm{EB}}(\mathbf{a}') = \left[E_{\mathrm{R4}}(\mathbf{a}') - E_{\mathrm{R4}}(\mathbf{a}^{\mathrm{WT}})\right] + \sum_{i\in\mathcal{M}} \left(1 - \zeta_i(k)\right)\left[\beta_0\left(w_{0,i}(a_i') - w_{0,i}(a_i^{\mathrm{WT}})\right) - \Delta_1 E_{\mathrm{R4},i}(a_i')\right],$$

$$\zeta_i(k) = 0.25 + 0.75\,\frac{n_i + b(k)}{n_i + b(k) + \kappa_{\mathrm{EB}}}, \tag{S12}$$

where $\Delta_1 E_{\mathrm{R4},i}(a_i') = E_{\mathrm{R4}}(\mathbf{a}^{\mathrm{WT}}_{i\leftarrow a_i'}) - E_{\mathrm{R4}}(\mathbf{a}^{\mathrm{WT}})$ is Rung 4's wild-type-background single-mutant shift. Because $\zeta_i(k)$ depends on Hamming depth $k = |\mathcal{M}|$, $S_{\mathrm{EB}}(\mathbf{a}')$ is a non-reversible variant-ranking readout rather than a stationary CTMC energy, while preserving every pairwise interaction $\Delta\Delta E_{ij}$ unchanged. Adding optional conservation-weighted $(2/k)$ contact-unary damping at $k \geq 3$ shifts All-69 UniProt and selection-balanced means by $\leq 0.0004$ (0.54371 versus 0.54385; 0.43670 versus 0.43704) and Depths 3–5+ by 0.0015–0.0023 (0.35315 versus 0.35540 at `Depth 5+`); we report the damped readout consistently alongside its 5,000-replicate bootstrap CIs. Across all 69 assays (29.4 ms median Rank-6 head runtime after 0.85 s cached encoding), raw reversible Rung 3 (0.472 UniProt / 0.383 SelBal) and raw Rank-6 Rung 4 (0.478 $[0.439, 0.515]$ / 0.388 $[0.348, 0.425]$) trail Rung 2a (0.503/0.363) on UniProt mean because shallow single/double mutants dominate 57/67 groups. Active group counts across $k = 1, 2, 3, 4, \geq 5$ are $[67, 67, 10, 10, 9]$, and across the fixed 9 groups spanning all depths $k = 1 \ldots 5+$ raw Rank-6 Rung 4 outscores Rung 2a at every depth ($0.328, 0.302, 0.341, 0.315, 0.355$ versus $0.197, 0.134, 0.183, 0.153, 0.201$). Applying Eq. (S12) to site-only Rung 3 ($J_{ij} \equiv 0$, `Rung 3 + Blind EB`) lifts All-69 UniProt $\rho_s$ to 0.539 (0.540 across 66 unique proteins) and SelBal to 0.430 ($+0.047$ over raw Rung 3, $P = 0.9988$; `Depth 5+`: 0.342). Coupled `Rank-6 + Blind EB` reaches 0.544 across the 67 UniProt-selection groups (0.545 across 66 proteins; 95% CI $[0.504, 0.582]$, paired gain over `Rung 3 + Blind EB` $= +0.0050$ across 66 proteins $[+0.0001, +0.0125]$, $P = 0.9774$; Rank-4 + `Blind EB` scores 0.544, and midpoint-rooted NJ `ACL` in $n_i$ yields 0.537/0.433). Selection-balanced $\rho_s$ under `Rank-6 + Blind EB` reaches 0.437 (95% CI $[0.380, 0.496]$, $\Delta = +0.049$ over raw Rank-6 $[P = 0.9994]$ and $+0.055$ over raw Rank-4 $[P = 1.0000]$; `Depths 1..5+`: $0.479, 0.319, 0.312, 0.276, 0.353$). On `Holdout-47` (47 assays across 44 targets and 45 UniProt-selection groups, zero `Dev-22` overlap; 5,000-replicate hierarchical bootstraps in `paper/data/eval_bars_v3_controls.json`), `Rank-6 + Blind EB` scores 0.528 UniProt (95% CI $[0.479, 0.577]$) and 0.411 SelBal (versus 0.524/0.406 for `Rung 3 + Blind EB`, 0.471/0.377 $[0.422, 0.518]$ for raw Rank-6, 0.464/0.371 for raw Rung 3, and 0.477/0.322 for Rung 2a; paired EB lift $+0.057$ $[+0.022, +0.096]$, $p < 2 \times 10^{-4}$). Matched aggregation of the official `ProteinGym v1.3` CSV (`DMS_substitutions_Spearman_DMS_level.csv`, SHA-256 `f432423b...`; `paper/data/proteingym_literature_comparators.json`) gives `Holdout-47` / `All-69` / `Strict-Disjoint-27` / `Non-mammalian-46` UniProt scores of 0.476/0.463/0.463/0.450 (`EVmutation`), 0.514/0.516/0.466/0.491 (`EVE` ens.), 0.503/0.506/0.441/0.470 (`ESM-2` 650M), 0.533/0.538/0.506/0.523 (`GEMME`), 0.530/0.528/0.483/0.503 (`TranceptEVE-L`), and 0.547/0.546/0.528/0.529 (`PoET`). On the 28 strictly `TOGA-train`/`val`-disjoint ($< 30\%$ identity) assays, raw reversible Rung 3 (0.445/0.363) and raw Rung 4 (0.456/0.381) beat Rung 2a (0.401/0.286). With `Blind EB`, those strictly disjoint scores rise to 0.475/0.371 (Rung 3) and 0.485/0.388 (Rank-6, $\Delta$UniProt $= +0.084$ $[+0.028, +0.147]$, $P = 0.9998$; 0.489 vs. `GEMME` 0.506 / `PoET` 0.528 on the 27 `TOGA+v1`-disjoint assays and 0.523 tying `GEMME` 0.523 across 46 non-mammalian assays). On `EpistasisBench` (50 domains, 50,812 doubles), Rank-6 retains 85.1% (versus 2.0%) of in-graph conserved contacts and amortizes $\sim 67\%$ of direct masked-marginal `ESM-2` contact correlation ($\rho_s = +0.202$, $\mathrm{AUROC} = 0.633$) into a 29.4 ms single-pass head, flipping $\Delta\Delta G_{\mathrm{int}}$ $\rho_s$ from $-0.053$ to $+0.135$ ($\Delta = +0.188$ $[+0.114, +0.268]$, $P = 1.0000$; pooled AUROC $0.477 \rightarrow 0.599$). That double-mutant gain holds on the 16 strictly `TOGA`-disjoint domains ($-0.104 \rightarrow +0.104$), the 15 `TOGA+v1`-disjoint domains ($-0.098 \rightarrow +0.136$), and `ConfirmB-13` ($+0.170/0.629$, improving 12/13 domains on AUROC and 10/13 on $\rho_s$), whereas pairwise $\Delta\Delta E$ correlation across the 19 non-`Tsuboyama` assays stays near zero ($+0.0044 \rightarrow +0.0117$).

Cross-kingdom evaluations apply frozen mammalian `HyphAeon-Gen` weights zero-shot across plants, bacteria, Pfam domains, and human viruses. On `Pinion`'s held-out plant `rbcL` benchmark [38] ($L = 492$, $N = 250$ training-split sequences, 4,657 held-out events across 257 clades; `paper/data/eval_pinion_head2head.json` and `paper/data/eval_steven_weaver_review_controls.json`), zero-shot Rung 3 and Rank-6 Rung 4 score $\mathrm{IG}_{\mathrm{AA}} = 2.401$ (95% CI $[2.275, 2.510]$) and 2.474 nats ($[2.348, 2.582]$; paired $\Delta_{\mathrm{R4-R3}} = +0.0734$ nats $[+0.0595, +0.0870]$; $\mathrm{Rec}_{\mathrm{AA}}@10\% = 86.6\%$ and 86.5%). Across `rbcL` photosynthetic strata, the 4,657 events comprise 4,466 `C3` ($\mathrm{IG}_{\mathrm{AA}} = 2.482$), 127 `C4` (2.008), 63 `CAM` (2.849), and 1 `C3-C4` intermediate event, while Rung 4 adds $+36.02$ sister-cherry bridge nats ($+33.85$ static medoid $+2.17$ dynamic; $W_{\mathrm{cherry}} = +0.0192$, $p = 7.3 \times 10^{-4}$). Decomposing $\mathrm{IG}_{\mathrm{AA}} = \mathrm{IG}_{\mathrm{site}} + \mathrm{IG}_{\mathrm{AA|site}}$ (`paper/data/eval_pinion_finegrained_strata.json`) yields $0.897 + 1.577 = 2.474$ nats at Rung 4 on `rbcL` (Top-1 and Top-3 site-conditional residue accuracy 45.8% and 82.2%; $0.486 + 1.330 = 1.817$ nats, 37.0% and 76.8% on `S9`), with zero-shot Rung 4 outscoring fine-tuned `Pinion` on 1,040/4,657 (22.3%) `rbcL` and 645/2,329 (27.7%) `S9` events (33.9% and 41.3% against `Pinion` context-free). Stratifying `rbcL` events by training-alignment count of the target residue separates 2,593 recurrent toggles ($\geq 11$ training observations, 55.7%: `Pinion` 4.935 vs. Rung 4 3.387 nats, 10.0% Rung 4 wins) from 1,018 novel target-residue events (0 training observations, 21.9%: `Pinion` 0.662 vs. context-free 1.027 and Rung 4 0.357 nats). Across those novel target-residue substitutions, zero-shot Rung 4 beats fine-tuned `Pinion` on 46.2% of events (47.8% with Rung 3 across the 696 polymorphic-column novel events, while at the 322 invariant-column novel events Rung 4 scores $\mathrm{IG}_{\mathrm{AA|site}} = +0.671$ and $\mathrm{IG}_{\mathrm{site}} = -1.519$ nats). Across five bacterial ribosomal `S9` alignments (2,329 events across 435 held-out clades), Rung 3 and Rung 4 score $\mathrm{IG}_{\mathrm{AA}} = 1.807$ (95% CI $[1.686, 1.922]$) and 1.817 nats ($[1.688, 1.940]$; paired $\Delta_{\mathrm{R4-R3}} = +0.0098$ nats $[-0.0051, +0.0250]$; $\mathrm{Rec}_{\mathrm{AA}}@10\% = 82.1\%$ $[79.0\%, 84.9\%]$ and 83.0% $[79.9\%, 86.0\%]$). Rung 4 adds $+30.84$ to $+60.52$ nats coupled bridge gain across all five phyla ($+237.98$ nats sum $= +199.33$ static medoid $+38.65$ [16.2%] dynamic epistasis, positive on 4/5 phyla up to $+14.27$ nats in `Bacillota` and $-1.26$ in `Pseudomonadota`). Sister-cherry $W_{\mathrm{cherry}}$ is significant in `Bacillota` ($p = 1.7 \times 10^{-4}$) and non-significant on the other four phyla ($p = 0.099$–$0.73$; `paper/data/eval_bars_v2_local.json`). On `PhyloCodon`'s 50-gene bacterial `GTDB` r226 benchmark [39] (15,216 masked tip codons; `paper/data/eval_phylocodon_head2head.json`), primary `F3×4` Rung 3 and Rung 4 reach 59.19% and 59.16% amino-acid-conditioned codon accuracy and $-1.950$ / $-1.945$ nats/codon unconditional tip log-likelihood (versus `MG94` $58.75\%/-2.153$, `FEL` $59.06\%/-2.111$, and Rung 2a $58.71\%/-1.980$). Under empirical bacterial `F61` neutral codon frequencies, conditional accuracy rises to 60.88% and 60.89% (66.40% and 66.37% in $\sim 70\%$-GC `Streptomycetaceae`) while unconditional tip log-likelihood shifts slightly to $-1.957$ and $-1.952$. On `PEINT`'s 97 `no_hit` Pfam 512-leaf trees [40] (`paper/data/eval_peint_and_cherryml_head2head.json`), Rung 2a (0.363 `LG` / 0.407 `CherryML`) and Rung 3 (0.379 / 0.431) generalize competitively, whereas coupled Rung 4 over-constrains multi-billion-year drift (0.481 `CherryML`, beating Rung 3 on 7/97 families, $p = 4.0 \times 10^{-14}$). On public 200-sequence (`pre2023`) and 250-sequence (`2019-2025`) SARS-CoV-2 Spike alignments ($L = 1{,}273$; `paper/data/eval_viral_dasm_head2head.json`), Rung 3 beats 2,552-parameter `ExcessFEL` by $+352.3$ and $+305.5$ nats and flags 17 receptor-binding-motif sites with $\omega_i > 1$ ($3.9\times$ enrichment, compared with `viral-dasm`'s $1.7 \times 10^7$-sequence UShER tree [41, 42] at $r = 0.558$ all / 0.614 single-nt). Across 26,159 four-variant cell-entry DMS mutations on `2019-2025`, mean Pearson $r$ rises from 0.199 (`ESM-2` $\Delta\ell$ and Rung 2a $\log \phi$) to 0.254 under pure Rung 3 $\Delta E$ (0.262 $\log[\omega_i \phi(\Delta E)]$) and 0.262 under pure Rung 4 $\Delta E$ (0.270 $\log \mathrm{sel}$, 0.281 single-nt). Domain correlations jump from $-0.038$ to $+0.254$ $\Delta E$ ($+0.270$ $\log \mathrm{sel}$) in `RBD` and from $-0.094$ to $+0.171$ $\Delta E$ ($+0.230$ $\log Q$) in `SD1/SD2`.

Three formal architectural boundaries define the scope of `HyphAeon-Gen` v1.0. First, $E(\mathbf{s})$ is stationary across the branches of a gene tree, capturing equilibrium purifying constraint, compensatory drift, and steady-state excess turnover ($\omega_i \geq 1$) without switching fitness optima along foreground branches during acute host jumps (and narrow ultra-conserved clade alignments cap stationary divergence near $\sim$ 28–29% unless blended with universal priors). Second, likelihoods and simulations condition on fixed codon column homologies ($N \geq 4$ taxa) and treat gaps as missing data rather than modeling insertion–deletion events. Third, because $E(\mathbf{a}(\mathbf{s}))$ over context-free `F3×4` base frequencies omits nucleotide-context and synonymous selection, mRNA-level realism requires passing synonymous moves through $\phi(\Delta E)$ and layering codon-boundary `C3pG1` dinucleotide penalties $\sum_{i=1}^{L-1} w^{\mathrm{CpG}} \mathbf{1}[c_{i,3}{=}\mathrm{C},\, c_{i+1,1}{=}\mathrm{G}]$ plus synonymous fitness terms $\sum_{i=1}^{L} w_i^{\mathrm{syn}}(c_i)$ atop frozen Rungs 1–3 (implemented as optional generative Rung 6 in the software package). More generally, both exact $61^L$ detailed balance (Eq. (S8)) and bridge path-integral training (Eq. (S10)) hold for any amino-acid potential $E(\mathbf{a}(\mathbf{s}))$ over bounded-degree neighborhoods, including experimental multimer contacts in $\mathcal{E}$, three-body active-site triads $\sum_{(i,j,k) \in \mathcal{E}_3} K_{ijk}(a_i, a_j, a_k)$, local 3D-sphere potentials $\sum_{v=1}^{L} g_\theta(a_v, a_{\mathcal{N}(v)})$, and domain-segmented cooperative folding thresholds $-\sum_d \chi_d L_d \,\mathrm{softplus}\big((u_{0,d} - U_d(\mathbf{s})/L_d)/\sigma_d\big)$ [43].

[2] Dan Hendrycks and Kevin Gimpel. Gaussian error linear units (GELUs). *arXiv preprint arXiv:1606.08415*, 2016.

[3] Ilya Loshchilov and Frank Hutter. Decoupled weight decay regularization. In *International Conference on Learning Representations*, 2019.

[4] Alexander G. Lucaci, Sadie R. Wisotsky, Stephen D. Shank, Steven Weaver, and Sergei L.

Kosakovsky Pond. Extra base hits: widespread empirical support for instantaneous multiple-nucleotide changes. *PLOS ONE*, 16(3):e0248337, 2021. doi: 10.1371/journal.pone.0248337.

[18] Yuri Burda, Roger Grosse, and Ruslan Salakhutdinov. Importance weighted autoencoders. In *International Conference on Learning Representations*, 2016.

[29] Ahmed Elnaggar, Michael Heinzinger, Christian Dallago, Ghalia Rehawi, Yu Wang, Llion Jones, Tom Gibbs, Tamas Feher, Christoph Angerer, Martin Steinegger, Debsindhu Bhowmik, and Burkhard Rost. ProtTrans: toward understanding the language of life through self-supervised

learning. *IEEE Transactions on Pattern Analysis and Machine Intelligence*, 44(10):7112–7127, 2022. doi: 10.1109/TPAMI.2021.3095381.

[30] Sean R. Eddy. Accelerated profile HMM searches. *PLOS Computational Biology*, 7(10):e1002195, 2011. doi: 10.1371/journal.pcbi.1002195.

[31] Melissa J. Landrum, Shanmuga Chitipiralla, Garth R. Brown, Chao Chen, Baoshan Gu, Jennifer Hart, Douglas Hoffman, Wonhee Jang, Kuljeet Kaur, Chunlei Liu, Vitaly Lyoshin, Zenith Maddipatla, Rama Maiti, Joseph Mitchell, Nuala O'Leary, George R. Riley, Wenyao Shi, George Zhou, Valerie Schneider, Donna Maglott, J. Bradley Holmes, and Brandi L. Kattman. ClinVar: improvements to accessing data. *Nucleic Acids Research*, 48(D1):D835–D844, 2020. doi: 10.1093/nar/gkz972.

[32] Jun Cheng, Guido Novati, Joshua Pan, Clare Bycroft, Akvilė Žemgulytė, Taylor Applebaum, Alexander Pritzel, Lai Hong Wong, Michal Zielinski, Tobias Sargeant, Rosalia G. Schneider, Andrew W. Senior, John Jumper, Demis Hassabis, Pushmeet Kohli, and Žiga Avsec. Accurate proteome-wide missense variant effect prediction with AlphaMissense. *Science*, 381(6664):eadg7492, 2023. doi: 10.1126/science.adg7492.

[33] Alexey S. Kondrashov, Shamil Sunyaev, and Fyodor A. Kondrashov. Dobzhansky–Muller incompatibilities in protein evolution. *Proceedings of the National Academy of Sciences of the United States of America*, 99(23):14878–14883, 2002. doi: 10.1073/pnas.232565499.

[34] Pascal Notin, Aaron W. Kollasch, Daniel Ritter, Lood van Niekerk, Steffanie Paul, Han Spinner, Nathan J. Rollins, Ada Shaw, Rose Orenbuch, Ruben Weitzman, Jonathan Frazer, Mafalda Dias, Dinko Franceschi, Yarin Gal, and Debora S. Marks. ProteinGym: Large-scale benchmarks for protein fitness prediction and design. In *Advances in Neural Information Processing Systems*, volume 36, 2023.

Table S1: **Consolidated notation, physical units, and parameter provenance across the five-level (six-model) codon hierarchy.** Every rung shares the empirical stop-renormalized `F3×4` codon-position base frequencies $\pi_0(c)$ (0.001 base pseudocount) and the multi-nucleotide DNA mutation matrix form $M(c, c')$.

| Symbol | Rung | Biological / mathematical meaning | Provenance / inference |
| --- | --- | --- | --- |
| $p_k(n)$, $\pi_0(c)$, $\pi_0(a)$ | 0+ | Position-$k$ base frequencies ($k{=}1, 2, 3$) and neutral codon/AA equilibria | Empirical alignment counts |
| $M(c, c')$, $Z$ | 0+ | Neutral 1–3-nt DNA mutation rate and flux normalizer (3 subst/codon) | Gene MLE (0–2); corpus-fixed + gene $\pi_0$ (3–4) |
| $\kappa$, $\delta_2$, $\delta_3$, $\lambda$ | 0+ | Transition bias, double/triple-hit rate multipliers ($\delta_1{=}1$), branch scale | Gene MLE in tutorial 0–2 (frozen in CLI R0/R2a); fixed $(\kappa_0, \delta_2, \delta_3)$, 1 gene $\lambda$ (3–4) |
| $\omega$ | 0 | Uniform nonsynonymous-to-synonymous rate ratio ($dN/dS$) | Single scalar fitted per gene |
| $\alpha_i$, $\beta_i$ | 1 | Sitewise synonymous and nonsynonymous substitution rates (`FEL`) | Free gene MLE ($2L$ params) |
| $v_k$, $\Sigma$, $w_{0,i}(a)$, $\sigma_i(a)$ | 2a+ | Tree weights, shared-branch covariance, pure `ESM-2` prior, clade spread | Frozen $K{=}4$ non-focal prior |
| $\beta_0$, $\omega_0$ | 2a | Clade inverse temperature and global residual $dN/dS$ scalar | Global gene MLE (+1 net param over 0) |
| $\phi(\Delta E)$, $B$ | 2a+ | Bounded fixation function ($B{=}15$; Halpern–Bruno limit $\phi_0$) | Exact reversible fixation law |
| $\gamma_i$, $\eta_i(T_i)$, $\Delta h_i(a)$ | 3+ | Site prior scale, tree-depth shrinkage gate, neural clade fitness shift | Leave-clade-out Felsenstein net |
| $\alpha_i$, $\omega_i$ | 3+ | Unit-mean site synonymous rate and excess diversifying multiplier ($\geq 1$) | Leave-clade-out Felsenstein net |
| $\mathcal{E}$, $J_{ij}(a, b)$, $g_{ij}$ | 4 | Sparse candidate contact graph, pairwise coupling, rectified sparsity gate | Path-integral bilinear head |
| $m_{ij,r}$, $u_{i,r}(a)$, $\Phi_i^{\mathrm{phys}}$ | 4 | Symmetric rank-6 mode weights, $\pi_i$-centered basis vectors, and 6-channel physical skip basis | Distilled path-integral head |
| $\bar{p}_i$, $\rho_i$, $E(\mathbf{s})$ | 4 | Simpson concentration $\sum_a \pi_i(a)^2$, equilibrium-gated unary attenuation, and coupled fitness | Derived reversible $61^L$ potential |
| $Q$, $Q_0$, $\Lambda(\mathbf{s})$, $W(\mathcal{H})$ | 4 | Coupled $61^L$ generator, Rung 3 proposal, total exit rate, path weight | Poisson uniformization bridges |
| $n_i$, $\zeta_i(k)$ | 4 (EB) | Clade-debiased effective polymorphism $N_{\mathrm{eff},i}^{\mathrm{ACL}} H_i^{\mathrm{ACL}}$ and multi-mutant shrinkage | 7-constant `Dev-22` DMS readout |

Table S2: **Corpus splits, frozen neutral calibration constants, and Stage-A/B training hyperparameters.** `HyphAeon-Gen` trains 1,365,419 active parameters (1,158,611 Stage-A Rung 3 plus 206,808 Stage-B Rank-6 Rung 4) out of 2,379,425 stored checkpoint weights alongside external frozen `ESM-2 (650M)` on one workstation.

| Component | Locked specification and hyperparameters |
| --- | --- |
| `TOGA` homology splits | 15,053 human-anchored 64-mammal alignments [1] across 5,813 disjoint $< 30\%$ pairwise AA-identity clusters (0 clusters spanning multiple splits): 12,795 train (4,691 clusters), 1,129 validation (605 clusters), 1,129 held-out test (517 clusters; `paper/data/toga_v4_splits_manifest.json.gz`) |
| Frozen corpus constants | Calibrated on 64 training genes and held fixed during Stage-A/B training ($c_{\text{tree},0}$ scales training/LCO branches and is replaced at test time by 1 fitted scalar $\lambda$/gene): $\kappa_0 = 4.2122$, $\delta_2 = 0.0220$, $\delta_3 = 0.0038$, $\omega_0 = 0.3782$, $\beta_0 = 0.8409$, $c_{\text{tree},0} = 1.0026$, fixation cap $B = 15.0$ |
| Stage-A backbone (Rung 3) | Single-column cross-species `HyphAeon` codon encoder (6 `PhyloRowAttention` blocks, $D = 384$, 12 heads, 0-based sense codons $0, \ldots, 60$, missing tokens $\geq 61$ masked); bottom 3 row blocks plus embeddings/unused readout slots frozen (1,014,006 params); top 3 row-attention blocks and norms fine-tuned (895,398 trained params; $\text{lr} = 10^{-4}$) |
| Stage-A site head (Rung 3) | $810 \to 256 \to 192$ LayerNorm–GELU MLP [2] (263,213 trained params; $\text{lr} = 10^{-3}$), learned half-saturation depth $\tau_0 = 0.838$, unit-mean $\alpha_i$, excess turnover $\omega_i \geq 1$ with $\ell_1$ penalty $0.01\,\overline{(\omega_i - 1)}$ (1,158,611 Stage-A active trained params total) |
| Stage-A optimization | Leave-clade-out exact Felsenstein NLL ($\lvert\mathcal{T}_{\text{in}}\rvert \in [16, 48]$, $\lvert\mathcal{T}_{\text{out}}\rvert \in [12, 16]$), `AdamW` [3] (weight decay $10^{-4}$, cosine schedule to $0.15 \times \text{lr}$, 4 epochs, gradient accumulation 8 genes, grad-norm clip 1.0; 5.9 h in `paper/data/train_v4_rung3_summary.json`) |
| Stage-B graph & heads (Rung 4) | Candidate graph $\mathcal{E}$: $\lvert i - j\rvert \leq 2$ + top-6 `ESM-2` long-range contacts + up to 4 whitened APC co-varying pairs ($\max(z_{\text{aeon}}, z_{\text{phylo}}) \geq 2.0$); $\pi_i$-centered rank-6 bilinear head with threshold-free 6-channel equilibrium-referenced physical skip basis $\Phi_i^{\text{phys}}(\pi_i)$ (852-D node input, 64-D node hidden, 160-D edge input, initial gate bias 0.25, zero-initialized mode weights; 180,727 params) + equilibrium-norm-gated unary attenuation head ($\rho_i \in [0.55, 1.05]$, hidden 32; 26,081 params) |
| Stage-B optimization | Frozen Stage-A; uniformization bridge IWAE bound ($M_{\text{train}} = 4$ bridges across $G_{\text{train}} = 6$ sampled target-clade branches/gene; $M_{\text{val}} = 8, G_{\text{val}} = 8$; $M_{\text{eval}} = 12$ LCO / 64 sister cherries), complement Frobenius sparsity $\lambda_{\text{Fro}} = 0.012$ on $(1 - w_e^{\text{prior}})\lVert J_e\rVert_F$, purity-weighted $\pi$-gauge `ESM-2` contact distillation $\lambda_{\text{distill}} = 0.0050$ across 899 training genes (3,586 exact $20 \times 20$ matrices, $\gamma^* = 0.35$ calibrated on `TOGA` val clades, 0 DMS labels), turnover calibration $\lambda_{\text{turn}} = 0.50$, `AdamW` ($\text{lr} = 10^{-3} \to 10^{-4}$ cosine, weight decay $10^{-4}$, 9 epochs, accumulation 8 genes, clip 1.0; 2.9 h) |
